# A multiscale state space for regional BOLD activity on the structural connectome: application to concurrent TMS–fMRI

**DOI:** 10.64898/2026.11.27.768421

**Authors:** Dilanjan Diyabalanage, Steven Li, Giovanni Pellegrino, Andrea Soddu

**Affiliations:** Department of Physics and Astronomy, Western University, London, Ontario, Canada; Schulich School of Medicine & Dentistry, Western University, London, Ontario, Canada

**Keywords:** multiscale organization, connectome harmonics, graph signal processing, functional MRI, concurrent TMS–fMRI, brain states, individual differences

## Abstract

Regional BOLD activity reflects spatial patterns supported by the structural connectome, but regional measures rarely describe how these structural scales combine within a region. We introduce an interpretable framework for regional multiscale BOLD organization. Graph filters decompose each parcel’s signal into broad, middle and fine structural scales, and at every eligible frame three coordinates describe how the scales combine: how closely their phases are aligned, how unevenly their amplitude is distributed and whether it leans toward fine or broad scales. Each parcel’s trajectory is summarized by its centroid, distribution, spread and movement. We applied it to 145 participants scanned at rest and during concurrent single-pulse TMS–fMRI. Correlation-based fingerprinting of state maps identified 79% of participants across acquisitions. At matched sampling, with adjustment for framewise displacement and DVARS, state centroids differed between acquisitions in 181 of 200 parcels: phase alignment was lower and tilt toward fine scales higher (adjusted standardized effects −0.47 and +0.61), reflecting a shift in relative amplitude toward fine scales and reduced broad–fine phase agreement. Phase-alignment and joint-state distributions remained different after removal of run-wise location, whereas tilt differences were predominantly associated with location; the tilt contrast exceeded those on 200 null graphs. Within stimulation runs, tilt exhibited a significant pulse-locked response 4.8–12 s after the pulses (*q* = 0.012), which individual scale-amplitude tests did not detect; target specificity was not established. Acquisition differences and tissue-signal dependence limit physiological interpretation of the acquisition contrast. Relationships between structural-scale components reveal regional information not fully described by their individual amplitudes or average configurations.

## 1. Introduction

Brain activity is organized across spatial scales, from patterns that extend over large parts of the cortex to fluctuations confined to small groups of connected regions (Betzel and Bassett, 2017). The structural connectome provides a natural reference for these scales. Its eigenmodes, often called connectome harmonics, order spatial patterns from those that vary smoothly over the anatomical network to those that change sign between connected regions, and cortical activity at any moment can be written as a weighted sum of these patterns (Atasoy et al., 2016; Robinson et al., 2016; Pang et al., 2023). Graph signal processing extends this idea to filtering signals into bands of the connectome spectrum (Shuman et al., 2013; Huang et al., 2018; Medaglia et al., 2018), so that the activity of every region can be divided into components at different structural scales.

The activity of a single region, however, is usually described without reference to these scales. The amplitude of its slow BOLD fluctuations (Zou et al., 2008) and its correlations with other regions (Fox et al., 2005; Yeo et al., 2011) describe what a region does, not how its activity is distributed across the scales of the connectome. Harmonic spectra resolve the scales and can be computed frame by frame, in which form they represent fast brain activity sparsely (Rué-Queralt et al., 2021), but the weight of a harmonic belongs to the whole cortex rather than to any one region. Regional measures referenced to structure are also well established. The structural decoupling index describes how much of a region’s activity is carried by patterns that are coupled to or decoupled from structure (Preti and Van De Ville, 2019), and related measures of regional structure–function coupling vary systematically across the cortex and between individuals, carry task and individual information (Vázquez-Rodríguez et al., 2019; Gu et al., 2021; Griffa et al., 2022; Facca et al., 2024), and fluctuate over time (Liu et al., 2022). These measures summarize a region’s relation to structure in a single quantity, which is usually compared between conditions through its mean.

A region’s multiscale organization has two aspects that such summaries do not separate. The first is how its components at different scales are coordinated in time: whether its broad, smoothly varying components and its fine, rapidly alternating components rise and fall in step. By conceptual analogy with the cross-frequency coupling that links neural rhythms of different frequencies (Canolty and Knight, 2010), this can be called cross-scale coordination, with the difference that the components here share one temporal frequency band and differ in spatial scale. The second is how the region’s amplitude is shared among the scales: whether it is balanced across them or concentrated, and whether it is weighted toward the fine or the broad end of the spectrum. These aspects can vary independently. Components can share the same amplitude balance but differ in phase alignment, and a given amplitude imbalance can lean toward fine scales, toward broad scales or toward neither (Figure 1E); a single coupling quantity cannot show which of them differs between conditions, or whether both do. Comparison raises a further point. Two conditions can share a mean configuration while differing in the range of configurations a region visits, or differ in their mean while visiting states of similar variety. Distinguishing these cases requires describing how a region’s multiscale state is distributed over time, not only where it lies on average.

**Figure 1:**
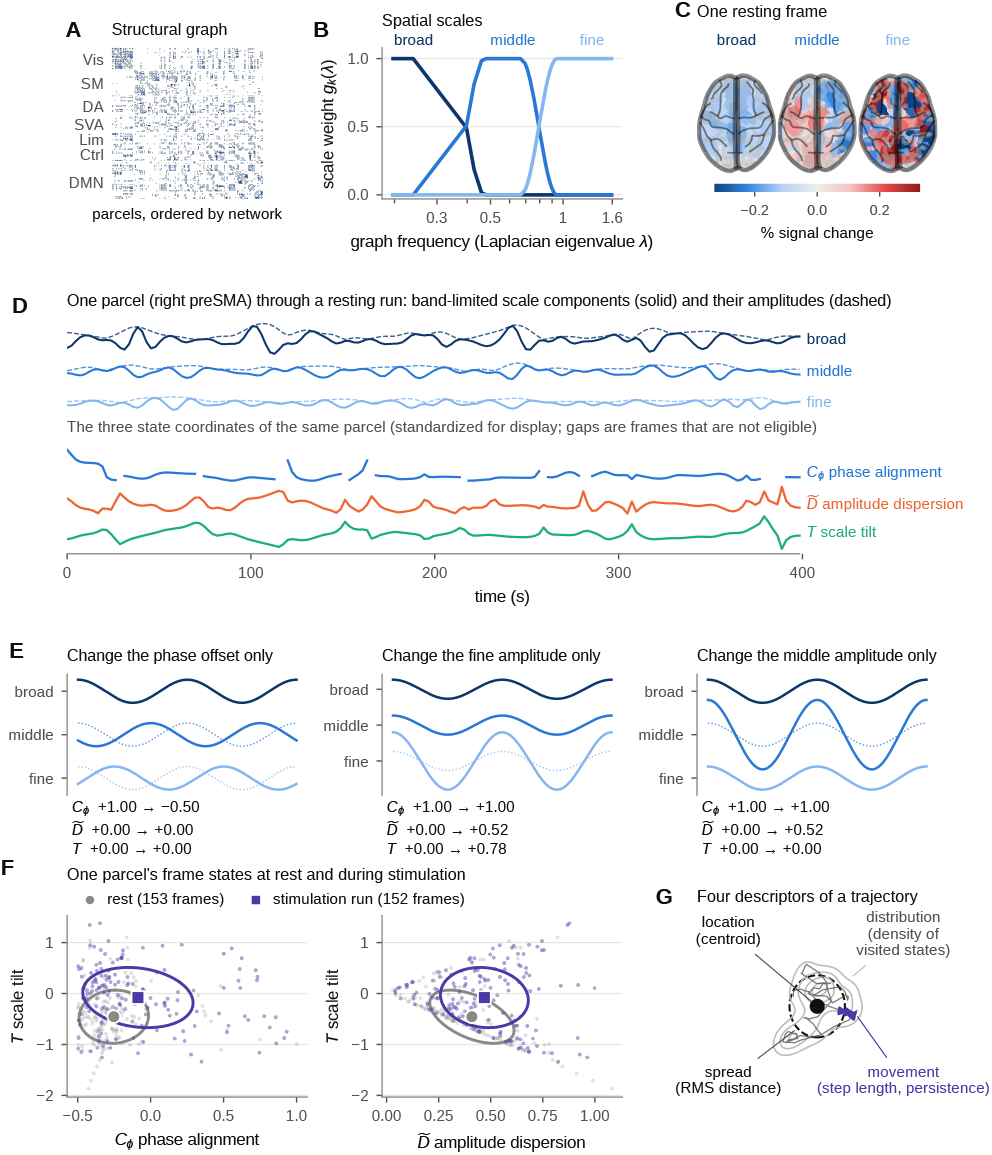
A regional state defined by the spatial scales of the structural connectome. (A) Structural graph: HCP1065 tract endpoints with a small surface term, parcels ordered by network (log edge weights). (B) Graph-spectral weights of the broad, middle and fine scales, which sum to one at every eigenvalue. (C) One resting frame of one participant reconstructed at each scale (axial glass-brain projections; percent signal change). (D) One parcel (right pre-supplementary motor area) through a resting run: band-limited scale components with their amplitudes, and the three coordinates computed from them (standardized for display; gaps, frames that are not eligible). (E) Controlled examples that change one property at a time (dotted, before; solid, after) and the resulting coordinates: a phase offset lowers *C_ϕ_* only; a larger fine component raises both *D̃* and *T* ; a larger middle component raises *D̃* but not *T* . (F) The same parcel’s eligible frames in two projections of the constrained state space, for the resting run and one stimulation run of the same participant, with centroids and one-SD ellipses. Frames of the two runs are not synchronized; the panel illustrates location and spread, not a response to pulses. (G) The four properties of a trajectory compared between conditions: location, distribution, size (spread) and movement (step length and persistence).

Here we introduce a regional multiscale state space that addresses these points. At every parcel and eligible frame, the BOLD signal is divided into broad, middle and fine components by smooth filters on the spectrum of the structural connectome, chosen so that the components add back to the original signal. Three coordinates then describe how the components combine, each answering one question (Table 3). Cross-scale phase alignment, *C_ϕ_*, asks how closely the phases of the components are aligned. The relative amplitudes of the components, expressed as log-ratios so that the overall level of the signal drops out (Aitchison, 1982; Pawlowsky-Glahn et al., 2015), give the other two: amplitude dispersion, *D̃*, asks how unevenly amplitude is distributed across the scales, and scale tilt, *T* , whether it is weighted toward fine or broad scales. Over a run, each region traces a trajectory through the resulting three-dimensional state space. We describe each trajectory by its location (centroid), its occupancy of the space (distribution), its spread and its movement from frame to frame (step length and persistence), so that a difference between conditions can be attributed to a change in typical configuration, in the set of states visited or in how the state moves. Because the scale components remain explicit, a difference in the coordinates can also be traced back to the amplitudes and phase relationships of individual scales.

A representation built from amplitude ratios and phases is also sensitive to how the signal was acquired. Repetition time, run length, receive coil, head motion and the physiological signals carried by white matter and cerebrospinal fluid can each alter the variance, frequency content or spatial gain of the BOLD signal, and with it the apparent balance of scales, in ways that resemble a change of state (Power et al., 2012; Ciric et al., 2017; Parkes et al., 2018; Murphy and Fox, 2017). We therefore treat measurement as part of the method and report how each conclusion depends on it.

We apply the representation to a public concurrent TMS–fMRI dataset in which the same participants were scanned at rest and while single TMS pulses were delivered to one of eleven cortical targets between echo-planar volumes (Glick et al., 2025). Concurrent TMS–fMRI is a principal tool for probing causal interactions in the human brain (Bohning et al., 1999; Bestmann et al., 2008; Bergmann et al., 2021; Siddiqi et al., 2022). Outside the primary motor cortex, responses to TMS can be characterized using concurrent neuroimaging methods such as EEG or fMRI (Schuler et al., 2025). TMS evokes BOLD responses well beyond the stimulated site, through cortico-cortical and cortico-subcortical connections and through the auditory and somatosensory events that accompany each pulse (Bestmann et al., 2004; Ruff et al., 2006; Siebner et al., 2009; Bestmann and Feredoes, 2013); in TMS–EEG, such sensory contributions can be difficult to separate from responses to direct cortical stimulation (Conde et al., 2019). How such responses are organized across the spatial scales of the connectome is not known. The design of the dataset suits these aims: repeated acquisitions of the same participants on different days, with different receive coils and repetition times, allow individual information to be tested across acquisitions and expose the representation to realistic measurement differences, and a pulse schedule shared by all runs and eleven targets allows pulse-locked changes and their target specificity to be examined. The two kinds of run support analyses at different levels. Resting and stimulation runs differ in receive coil, repetition time and session as well as in stimulation, so their comparison characterizes acquisition-related differences in regional multiscale configuration and tests the representation under demanding measurement conditions, but cannot by itself isolate an effect of TMS. Within stimulation runs, coil, session and acquisition settings remain fixed, allowing the multiscale state to be examined relative to the scheduled pulse times.

We asked four questions. Do regional state maps carry individual information across acquisitions? Do resting and stimulation acquisitions differ in where regional states lie and in how they are distributed, and which scales and relationships between scales carry these differences? Which differences depend on the anatomical organization of the connectome, and which on measurement choices such as signal scaling, temporal sampling and tissue-signal regression? And within stimulation runs, does the balance or coordination of the scales show a response aligned to the pulses, and can that response be assigned to the stimulated target?

## 2. Materials and methods

We constructed a regional multiscale state space from spatially filtered BOLD signals and summarized each regional trajectory using measures of location, distribution, spread and temporal movement. We evaluated individual information, dependence on the anatomical graph and sensitivity to acquisition and preprocessing choices. Resting and stimulation acquisitions were compared to characterize differences in regional multiscale organization, while analyses within stimulation runs examined responses aligned to the pulse schedule.

The coordinates have exact mathematical definitions, but their empirical estimates depend on preprocessing, temporal sampling and signal quality. Comparisons between resting and stimulation acquisitions and analyses within stimulation runs address different questions and have different interpretive limits. Resting and stimulation acquisitions differ in receive coil, repetition time, session and the sensory events of stimulation as well as in the delivery of TMS pulses; differences in sampling, head motion, signal quality, coil gain and tissue signals were controlled analytically, but without a sham or coil-in-place baseline these comparisons identify acquisition-related differences in regional configuration rather than effects of TMS. Within stimulation runs, coil, session and acquisition are constant and the timing of the pulses is experimentally controlled, so a response locked to the schedule is a pulse-locked response; because no sham condition was acquired, it may include contributions from the auditory and somatosensory events that accompany each pulse.

### 2.1. Construction of the regional multiscale state space

#### 2.1.1. Participants and acquisition

We analysed OpenNeuro ds005498, version 2.0.0 (Glick et al., 2025), which contains de-identified data from 152 adults recruited at Stanford University, organized in the Brain Imaging Data Structure (Gorgolewski et al., 2016). The source study was approved by the Stanford University Institutional Review Board (protocol 31244), and participants consented to the sharing of anonymized data. Participants belonged to four groups defined by the source study: healthy controls without trauma exposure (NTHC), trauma-exposed healthy controls (TEHC), symptomatic participants without trauma exposure (NTS) and participants with trauma-induced symptoms (TIS). Each participant had a resting run and, in later sessions, stimulation runs in which single biphasic pulses were delivered to one of eleven cortical targets (Supplementary Figure S1). Pulses were given at 120% of the resting motor threshold, 68 per run, at intervals of 2.4–14.4 s that followed the same schedule in every run, and each fell in a 0.3-s gap left between volumes (Table 1).

**Table 1:** Acquisition of resting and concurrent stimulation runs (Glick et al., 2025), and the sampling at which they were compared.

|  | Resting | Concurrent stimulation |
|---|---|---|
| Repetition time | 2.0 s | 2.4 s (including a 0.3-s gap for the pulse) |
| Volumes per run | 240 | 167 |
| Duration | 480 s | 400.8 s |
| Receive coil | Eight-channel head coil | TMS-compatible single-channel coil |
| Flip angle | 80° | 85° |
| Stimulation | None | 68 single pulses per run at one target |
| Sampling compared | Resampled to 2.4 s; central 400.8 s (167 frames) | Native (167 frames) |

Five participants without a T1-weighted image could not enter anatomically guided preprocessing. Twenty stimulation runs were excluded for excessive head motion (mean framewise displacement above 0.5 mm, or more than 20% of frames above 0.5 mm), and one had too few valid frames for nuisance regression. The public release also contains 21 runs that duplicate earlier runs of the same participant (parcel-map correlations above 0.99, three of them byte-identical), and the later copies were excluded. The rest–stimulation analyses used the 145 participants with both conditions (45 NTHC, 28 TEHC, 42 NTS, 30 TIS; 146 resting and 1,319 stimulation runs). One further participant contributed stimulation runs only and entered the analyses within stimulation runs (146 participants, 1,329 runs). Participants were stimulated at a median of 10 targets (range 1–11).

#### 2.1.2. Preprocessing, tissue signals and scaling

Images were preprocessed with DeepPrep 25.1.1 (Ren et al., 2025) without susceptibility distortion correction (no field maps were available), normalized to MNI152NLin6Asym space at 2-mm resolution and averaged within each of the 200 parcels of the Schaefer-200/7-network atlas (Schaefer et al., 2018). The Schaefer-100, Schaefer-1000/17-network and Destrieux-148 (Destrieux et al., 2010) atlases were used for replication.

The mean white-matter and cerebrospinal-fluid signals were taken from masks built for this study from each participant’s FastSurfer segmentation (Henschel et al., 2020): cerebral white matter eroded by two voxels and the lateral ventricles eroded by one voxel in native 1-mm space, transferred to the BOLD grid by nearest-label lookup through DeepPrep’s spatial transform and restricted to a tissue probability of at least 0.9 (Supplementary Section S1.2). Anatomical CompCor components (Behzadi et al., 2007) were computed within the same masks.

Parcel signals were regressed on an intercept, a linear trend, 24 motion parameters, the mean white-matter and cerebrospinal-fluid signals and one regressor for each outlier volume (framewise displacement above 0.5 mm or standardized DVARS above 1.5) (Power et al., 2012; Satterthwaite et al., 2013; Afyouni and Nichols, 2018; Ciric et al., 2017; Parkes et al., 2018); global signal regression was not part of the primary model. Non-steady-state volumes and frames with non-finite confounds were excluded, and every temporal operation was confined to continuous segments (in practice, one per run). Each parcel residual was then divided by the temporal mean of the preprocessed parcel signal, computed before nuisance regression, and multiplied by 100.

The processing order was therefore: nuisance regression; parcel-wise percent-signal-change scaling; resampling of resting runs to the stimulation sampling (below); spatial decomposition; band-pass filtering and analytic-signal estimation within continuous segments; and eligibility rules and coordinates. Scaling precedes the spatial decomposition because the graph filters mix signals across parcels: a gain that differs between parcels, such as the sensitivity profile of a receive coil, would otherwise alter the balance of spatial scales, whereas dividing each parcel by its own mean before filtering can reduce the influence of multiplicative spatial gain differences. This property is distinct from the invariance of the coordinate formulas to a gain shared by all scales of one parcel (Section 2.1.5). Outlier volumes, modelled by their own regressors, remain within the segment; excluding them from the state summaries changed the whole-cortex coordinate effects by at most 0.04. In one stimulation run, one parcel lay almost entirely outside the acquired field of view, and excluding that run changed the whole-cortex coordinate effects by at most 0.02 (Supplementary Section S1.3).

##### Matched sampling

Resting and stimulation runs differ in repetition time and duration (Table 1). The variance, spectral content and frame-to-frame behaviour of time-resolved measures depend on both, so the primary rest–stimulation comparisons used resting runs brought to the stimulation sampling. After nuisance regression, each continuous segment of a resting residual was resampled from 2.0 to 2.4 s by polyphase filtering (factor 5/6), and the central 167 frames (400.8 s) were kept. Stimulation runs were analysed at their native sampling throughout, including in all within-run analyses. Matching equalizes the nominal sampling of the two acquisitions; it does not recreate the stimulation acquisition, and it leaves differences in receive-coil sensitivity, physiological aliasing, session and signal quality in place. Native resting sampling and partial matching were analysed as sensitivity analyses (Section 2.3.3).

#### 2.1.3. Spatial scales of the structural connectome

Streamlines from 87 atlas-labelled tract subdivisions in the HCP1065 population-average tractography atlas were assigned to the cortical atlas parcels according to their endpoints, yielding a symmetric interparcel streamline-count matrix **C**. The atlas was derived from diffusion MRI data acquired in 1,065 Human Connectome Project participants (Yeh, 2022; Van Essen et al., 2013). Streamlines with an unlabelled endpoint or with both endpoints assigned to the same parcel were excluded.

For every atlas, the tract-derived matrix was combined with a cortical-surface adjacency term **S**, defined as the number of fsaverage mesh edges crossing each pair of parcel boundaries (Fischl, 2012). The same mixture of 90% tract and 10% surface terms was used in all primary analyses and atlases; mixtures of 80% and 95% were examined as sensitivity analyses (Section 2.3.3). The surface contribution provides local cortical support for parcels with few or no tractographic endpoints (two Schaefer-200 parcels receive none) while retaining tractography as the dominant component of the structural reference:

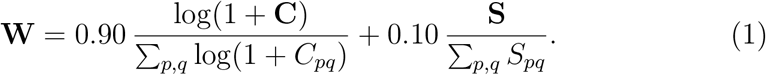

The normalized Laplacian **L** = **I** − **D**^−1^*^/^*^2^**WD**^−1^*^/^*^2^ = **UΛU**^T^, with **D** the diagonal degree matrix, has eigenvectors ordered by eigenvalue from patterns that vary smoothly over the graph to patterns that alternate in sign between strongly connected parcels (Shuman et al., 2013; Atasoy et al., 2016). This ordering is spatial and unrelated to temporal frequency. The graph was connected in every atlas, so **L** has a single zero eigenvalue, whose eigenvector is proportional to **D**^1^*^/^*^2^**1** and is therefore not spatially constant unless all degrees are equal.

##### Octave-spaced scales

The spectrum was divided into scales of equal width on a logarithmic eigenvalue axis. An octave is a factor of two in graph frequency, and the transitions between scales were centred at successive halvings of the largest eigenvalue, *λ*_max_*/*2*, λ*_max_*/*4*, . . . , λ*_max_*/*2*^K^*^−1^, so that every scale except the broadest spans one octave, and the broadest contains all lower eigenvalues, including zero. This is the construction of spectral graph wavelets (Hammond et al., 2011) and, more generally, of filter banks with constant relative bandwidth. It suits structural graphs for two reasons. Their positive eigenvalues span only a few octaves (2.5–4.7 here; Table 2) but are distributed unevenly, with most eigenvalues in the highest octave; and the slowly varying patterns that carry most BOLD variance lie in the lowest octaves (Atasoy et al., 2016; Pang et al., 2023). Bins of equal width on a linear axis would merge these low-eigenvalue patterns into a single scale, whereas octave bins resolve them while keeping the number of scales small. The octave extent of the spectrum, log_2_(*λ*_max_*/λ*_min +_), also limits the number of scales that can be defined before the broadest ones become nearly empty, which is why *K* differs between atlases. Each transition is a raised cosine in log_2_ *λ* that extends 0.25 octave on either side of its centre, so that adjacent scales overlap smoothly. The resulting weights *g_k_*(*λ*) sum to one at every eigenvalue, and the scale operators

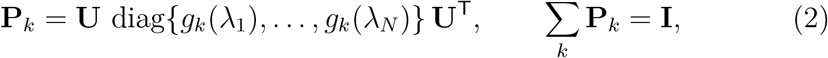

**Table 2:**
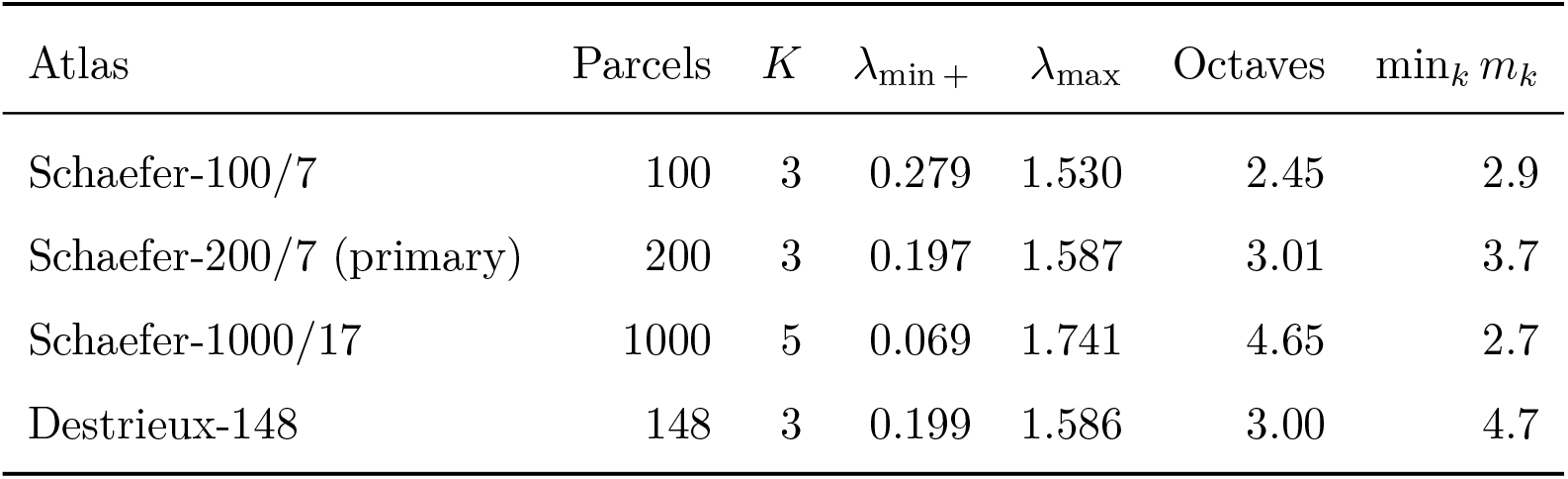
Structural graph spectra and number of spatial scales. *λ*_min +_, smallest positive eigenvalue of the normalized Laplacian; octaves, log_2_(*λ*_max_*/λ*_min +_); min*_k_ m_k_*, smallest number of effective eigenmodes of any scale.

give parcel-scale signals **y***_k_*(*t*) = **P***_k_****ρ***(*t*) that add exactly to the residual ***ρ***(*t*) (Figure 1B; Supplementary Figure S2). The operators overlap in their transition bands and are not orthogonal projectors. Because each **P***_k_* = *g_k_*(**L**) is a function of the Laplacian, it does not depend on the choice of eigenvectors within a repeated eigenvalue. The number of effective eigenmodes of scale *k* is 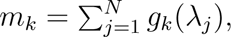 the sum of its weights over all eigenvalues including the zero-eigenvalue mode. In each atlas, *K* is the largest number of scales for which min*_k_ m_k_* ≥ 2, so that no scale is nearly empty: *K* = 3 scales, called broad, middle and fine, for Schaefer-100, Schaefer-200 and Destrieux-148, and *K* = 5 for Schaefer-1000 (Table 2). This matters because the centred log-ratios used below weight every scale equally. In Schaefer-200, the broad scale carries about 4 effective eigenmodes, the middle scale 26 and the fine scale 170: broad components vary smoothly over large parts of the cortex, and fine components differ between neighbouring, strongly connected parcels (Figure 1C).

#### 2.1.4. Phases and amplitudes of the scale components

Each continuous parcel-scale signal was extended at both ends by mirror reflection, band-pass filtered at 0.02–0.08 Hz and converted to its analytic signal, *z_k_*(*t*) = *A_k_*(*t*) *e*^i^*^ϕk^* ^(^*^t^*^)^, which gives an instantaneous amplitude *A_k_* and phase *ϕ_k_* for every scale, parcel and frame (Boashash, 1992; Virtanen et al., 2020). The fourth-order Butterworth filter was applied forward and backward, which gives zero phase (implementation in Supplementary Section S1.5). Edge effects were controlled empirically: estimates were obtained with 120-s and 180-s reflections, and a frame was eligible only where the two agreed (95th percentiles across parcels and scales of the relative amplitude discrepancy at most 0.05 and of the circular phase discrepancy at most 0.10 rad). The 180-s estimate was used.

#### 2.1.5. Regional state-space coordinates

For one parcel at one frame, the analytic signals of the *K* scale components carry two kinds of information: how their phases relate, and how the signal’s amplitude is shared among them. The state condenses each into interpretable coordinates (Figure 1D–E).

##### Cross-scale phase alignment

The mean cosine of the pairwise phase differences,

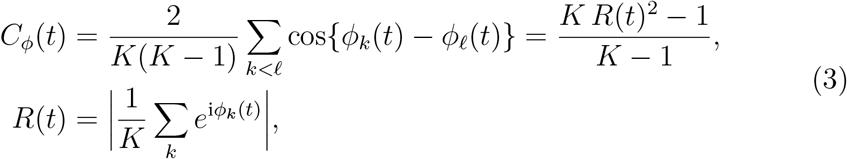

equals one when all scale components are in phase, has expectation zero when the phases are independent and uniformly distributed, and reaches its minimum, −1*/*(*K* − 1), when the phases are evenly spread around the circle. It describes the alignment of the scale components within one parcel, not synchrony between parcels (Lachaux et al., 1999; Glerean et al., 2012). Because the filters overlap, spatially unstructured signals have a small positive baseline, which we quantified with surrogates. *C_ϕ_* was evaluated only at frames where every scale amplitude was at or above its within-run 2.5th percentile, so that the phases are well defined.

##### Relative amplitudes

The amplitudes (*A*_1_*, . . . , A_K_*) carry their overall size, which depends on signal level and gain, and their proportions. Only the proportions were kept, as centred log-ratio coordinates (Aitchison, 1982; Pawlowsky-Glahn et al., 2015),

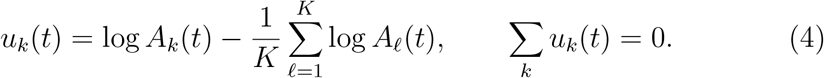

The logarithms require amplitudes that are positive and finite, and frames at which any scale amplitude is zero or not finite are not eligible. Multiplying all amplitudes of a parcel by a common positive factor, whether constant or varying in time, leaves **u** unchanged; this invariance concerns the coordinate formula, not the effect of acquisition differences on the scale components themselves. **Amplitude dispersion** is the root-mean-square log-ratio,

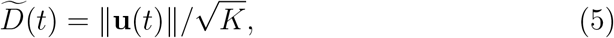

which is zero when amplitude is shared equally and grows as one or two scales dominate; amplitudes in the ratio 1:1:3 give *D̃* = 0.52, close to the cortical average at rest. **Scale tilt** is the component of **u** along the unit contrast between fine and broad scales (Egozcue et al., 2003),

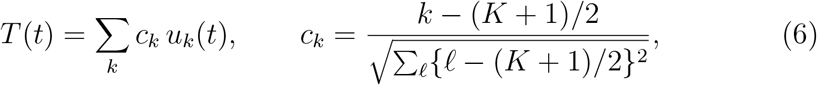

which for *K* = 3 equals 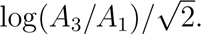 Positive tilt means relatively more amplitude at fine than at broad scales. Since 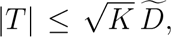 dispersion is the scaled length of the relative-amplitude vector and tilt is its fine–broad component. Two parcels with the same dispersion can differ in which scale dominates, and tilt tells broad from fine dominance (Figure 1E). For *K* = 3, the two coordinates fix the amplitude configuration up to the sign of the middle-versus-outer contrast, so the state is a compact summary of the relative amplitudes rather than a complete one.

The **state** of parcel *p* at frame *t* is **q***_p_*(*t*) = [*C_ϕ_*(*t*)*, D̃*(*t*)*, T* (*t*)]^T^, defined at frames that are eligible for all three coordinates (eligible frames): frames that pass the reflection-agreement rule, at which every scale amplitude is positive and finite and, for *C_ϕ_*, at or above its 2.5th percentile. The coordinates occupy a constrained region of R^3^: *C_ϕ_* ∈ [−1*/*(*K* − 1), 1], *D̃* ≥ 0 and 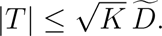

##### Scale-resolved quantities

To see which scales carry a difference in the state, both parts of the state were also examined scale by scale: the log amplitude of each scale component, log *A_k_*, and the phase agreement of each pair of scales, cos(*ϕ_k_* − *ϕ_ℓ_*), averaged over the same eligible frames. The coordinates are summaries of these quantities: *C_ϕ_* is the mean phase agreement over all pairs of scales (Equation 3), and for 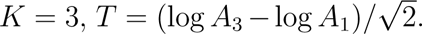 Because *T* is a log-ratio, an amplitude change shared by all scales of a parcel cancels in it, whereas it adds to each log *A_k_*.

The coordinates describe relations among reconstructed spatial-scale components within a parcel. Lower *C_ϕ_* means less phase alignment among these components, and higher *T* a larger amplitude of the fine relative to the broad component. Neither coordinate is by itself a measure of neural synchrony, excitability, complexity or integration, and tilt, as a ratio of amplitudes, does not determine the overall spatial smoothness of the reconstructed signal.

### 2.2. State-space summaries and between-acquisition comparisons

#### 2.2.1. Trajectory summaries

Over a run, the states of one parcel form a trajectory {**q***_p_*(*t*)} in this space (Figure 1F). Averaging the coordinates over time keeps only one property of the trajectory. We described each trajectory by four, each answering a different question about how a region behaves (Figure 1G).

**Location** is the centroid, ***µ****_p_* = ⟨**q***_p_*(*t*)⟩*_t_*, where the region typically resides. Its three components are the time-averaged coordinates over eligible frames, so the coordinate means and the centroid are the same estimand.

**Distribution** is the full set of visited states. Two conditions can share a centroid yet visit different parts of the space, so distributions were compared directly (Section 2.2). A distribution describes occupancy and discards temporal order; temporal behaviour is described by movement.

**Size** is the spread, the root-mean-square distance of the frames from the centroid,

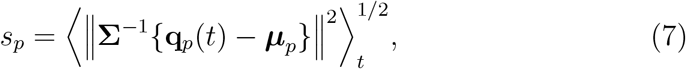

how widely the configuration ranges within a run. Because a Euclidean distance depends on the units of the coordinates, each coordinate was divided by its pooled within-run standard deviation (**Σ** diagonal). The scaling follows one rule for all runs of both conditions and does not use the condition labels; it is nonetheless estimated from the observed data. Spread was computed for each run and analysed on a logarithmic scale.

**Movement** was described by step length and persistence, computed from pairs of consecutive eligible frames within continuous segments, in the same standardized units. The mean step length is the average Euclidean distance between consecutive states, *v_p_* = ⟨∥**Σ**^−1^{**q***_p_*(*t* + 1) − **q***_p_*(*t*)}∥⟩*_t_*, expressed per 2.4-s frame. Persistence is the lag-1 autocorrelation of each coordinate about its run mean, averaged over the three coordinates; values near one indicate a state that changes slowly relative to the sampling interval. Both depend on the sampling interval and are comparable only between runs with the same sampling.

#### 2.2.2. Contrasts between acquisitions

##### Participant-level differences

Repeated resting runs were averaged within participant. Stimulation runs were averaged within participant and target, and then across targets with equal weights. Each outcome thus gave one stimulation-minus-rest difference per participant.

##### FD/DVARS-adjusted contrasts

Stimulation runs had slightly higher framewise displacement (FD) than resting runs (*d_z_* = 0.25) and lower DVARS (*d_z_* = −0.67). Because both measures relate to the BOLD signal in ways that differ between participants, the primary contrast adjusted each participant’s difference Δ*y_s_* for the changes in the two measures,

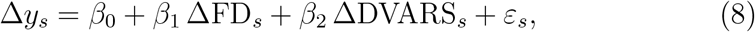

where ΔFD*_s_* and ΔDVARS*_s_* are the stimulation-minus-rest changes in mean FD and mean standardized DVARS, scaled to unit standard deviation but not centred. The intercept *β*_0_ is then the difference expected at zero change in both measures; it was tested with heteroscedasticity-consistent (HC3) standard errors (MacKinnon and White, 1985). We refer to this as the FD/DVARS-adjusted contrast. It does not equalize head motion experimentally, and DVARS reflects signal change from any source, not motion alone. Because few participants lie near zero change in both measures, three further estimates are reported: the unadjusted paired difference, the unadjusted difference in the third of participants closest to zero change (49 participants), for whom no extrapolation is needed, and the difference adjusted additionally for the change in log temporal signal-to-noise ratio (tSNR). Two standardized effects are reported. For unadjusted paired differences, *d_z_* is the mean difference divided by the standard deviation of the differences. For adjusted contrasts, *d*_adj_ is *β*_0_ divided by the residual standard deviation; it is not a conventional paired effect size and depends on the covariates.

##### Location

Whole-cortex coordinate means were tested as above, with Benjamini–Hochberg (BH) correction across the four primary whole-cortex tests (three coordinate means and log spread) (Benjamini and Hochberg, 1995). Per parcel, the joint displacement of the centroid was tested with a multivariate intercept test, which reduces to a paired Hotelling *T* ^2^ without covariates (Hotelling, 1931), with BH correction across parcels; its *F* reference distribution assumes multivariate normal residuals, and a sign-flip calibration (4,999 flips) (Winkler et al., 2014), which assumes residuals symmetric about zero, relaxed this assumption. Each coordinate mean was also tested per parcel.

##### Distribution

State distributions were compared across participants, using each participant’s parcel summaries, and within participants, using the frames themselves, each frame distribution represented by its mean embedding in random Fourier features (Rahimi and Recht, 2007) of a multiscale Gaussian kernel. Two quantities were computed. Distributional separation was summarized descriptively, without covariates, by the relative excess of between-condition over within-condition dissimilarity among distinct participants, measured as a maximum mean discrepancy (Gretton et al., 2012), with 95% participant-bootstrap intervals. Separately, the difference between the conditions’ kernel mean embeddings was tested with FD/DVARS adjustment by a restricted wild bootstrap (99,999 replicates) (MacKinnon and White, 1985; Davidson and Flachaire, 2008), with BH correction across parcels. Because both quantities respond to differences in location, the frame-level analysis was repeated after centring each run’s frames on that run’s own centroid, and again after also dividing each coordinate by the run’s own standard deviation, which leaves differences in the form of the marginal distributions, in the dependence between coordinates, or both (Supplementary Section S1.6); the whole-cortex tests of the location-controlled forms formed one family.

##### Size and movement

Log spread, step length and persistence were analysed per parcel and as whole-cortex means with the same models. Whole-cortex log spread belonged to the primary family; the whole-cortex step-length and persistence tests (including the persistence of each coordinate) formed a separate family.

##### Networks

For each participant and each of the seven networks of the Schaefer atlases (Yeo et al., 2011), the displacement vector was the stimulation-minus-rest change of the network-mean centroid, standardized per coordinate. Whether networks differed was tested with a multivariate intercept test of the six between-network differences, with sign-flip *p* values (9,999 flips) (Winkler et al., 2014), repeated under the controls listed in Supplementary Section S2.4, and whether the network partition explained the parcel displacement map beyond its spatial smoothness was tested against 1,000 rotations of the cortical sphere (Alexander-Bloch et al., 2018; Markello and Misic, 2021). To see which scales carried the differences, the scale-resolved quantities were compared between rest and stimulation in the whole cortex and in each network, with FD/DVARS adjustment and, for the whole-cortex log amplitudes, with additional tSNR adjustment.

### 2.3. Individual information, control analyses and pulse-locked responses

#### 2.3.1. Individual information and benchmarks

##### Fingerprinting

Each participant’s spatially centred parcel map from the stimulation day (mean over targets) was correlated with every resting-day map, acquired on a different day with a different receive coil and repetition time, and vice versa (Finn et al., 2015). Accuracy is the fraction of participants whose best match was themselves, averaged over the two matching directions (chance 1/145; 1,000 label permutations). Within the stimulation day, maps from random halves of each participant’s targets were matched in the same way. The joint state used the three coordinate maps together. tSNR maps, image-intensity maps and decompositions on node-permuted graphs were analysed identically.

##### Change maps from separately processed halves

To ask whether stimulation-minus-rest differences are themselves individual, each run was divided at its midpoint and each half processed separately from nuisance regression onward. One change map paired the first resting half with a random half of the participant’s targets, and a second paired the second resting half with the remaining targets; change maps were then matched across participants as above (100 random target partitions; 125 participants), with and without regressing out each participant’s tSNR- and intensity-change maps. The halves share the anatomical reference and upstream preprocessing, so separate processing removes shared estimation effects only. The same split gave the reliability of target-specific responses.

##### Conventional measures

To see what the state adds, four parcel measures were computed from the same scaled residuals and evaluated identically: band amplitude (log standard deviation of the 0.02–0.08-Hz signal); the fractional amplitude of low-frequency fluctuations (fALFF; the summed amplitude spectrum at 0.01–0.08 Hz over the sum at all frequencies) (Zou et al., 2008); connectivity strength (mean Fisher-*z* correlation of the band-limited signal with every other parcel); and the structural decoupling index (SDI) (Preti and Van De Ville, 2019), with the graph spectrum split at the eigenvalue index at which the group-mean graph power reaches half its total. Each measure, and each coordinate and pair of coordinates of the state, entered cross-day fingerprinting and the rest–stimulation contrast at matched and at native sampling.

#### 2.3.2. Dependence on the anatomical connectome

To ask whether a result depends on the anatomical arrangement of the graph rather than on spatial filtering as such, the decomposition was recomputed on alternative graphs with the identical filter rule (*K* = 3). Two were plausible anatomical alternatives: a tract-dominant graph and a geometric graph that links each parcel to its eight nearest centroids. Two families of null graphs removed the anatomy while keeping chosen properties. In 100 node-permuted graphs, the parcels of the primary graph were permuted, which preserves the spectrum and the filters exactly but breaks the correspondence between graph nodes and cortical locations. In 100 rewired graphs, tract edges were rewired to preserve each parcel’s degree (Maslov and Sneppen, 2002) and the histogram of edge lengths (Roberts et al., 2016; Betzel and Bassett, 2018). For each coordinate, the whole-cortex rest–stimulation effect (*d*_adj_) and the resting level were computed identically on the anatomical graph and on every null graph, with the same participants and data. The anatomical point estimate was then compared with the distribution of the 100 null-graph point estimates of each family by a two-sided rank test, *p* = (1 + #{|*x*_null_ − *x̄*_null_| ≥ |*x*_anat_ − *x̄*_null_|})*/*101. This test asks whether the anatomical graph is unusual among graphs with the preserved properties; it does not propagate the sampling uncertainty of the anatomical estimate. For a participant-level comparison, the anatomical-minus-permuted difference in effect was also estimated with a 95% CI using five node-permuted graphs.

#### 2.3.3. Measurement sensitivity

##### Temporal sampling and observation duration

Every rest–stimulation outcome was recomputed with the resting runs under six samplings, with the same participants, nuisance model, graph, eligibility rule and models (Supplementary Section S1.4 and Table S3): native sampling (2.0 s, 480 s); repetition time matched only (2.4 s, 480 s); duration matched only (2.0 s, central 400 s); and matched sampling with the central (primary), first or last 400.8 s. The three matched windows overlap by about 360 s and are not independent samples. Spread was computed with the coordinate scaling of the primary analysis held fixed and with the scaling re-estimated for each sampling.

##### Analysis settings and atlases

The rest–stimulation analyses were repeated under nine alternative settings: four scales; transition half-widths of 0.15 and 0.40 octave; temporal bands of 0.01–0.10 and 0.03–0.07 Hz; amplitude floors at the 0th and 5th percentiles; and tract fractions of 0.80 and 0.95 in Equation 1 (Steegen et al., 2016; Botvinik-Nezer et al., 2020). They were also repeated in the three replication atlases.

##### Nuisance models and tissue signals

The primary model was compared with global signal regression and with anatomical CompCor (Behzadi et al., 2007; Murphy and Fox, 2017). The dependence on tissue signals was examined directly: the primary analysis was repeated with the white-matter and cerebrospinal-fluid signals supplied by DeepPrep and with no tissue regressors. To see what the tissue regressors remove, we computed for each scale the fraction of its variance that the regressors removed, var{**P***_k_*(***ρ***_none_ − ***ρ***)}*/*var{**P***_k_****ρ***_none_}, where ***ρ***_none_ is the residual without tissue regressors, and compared it between conditions.

##### Signal scaling and surrogates

The analyses were repeated with residuals in scanner units and with each parcel scaled to unit variance. Surrogates generated by Fourier phase randomization within continuous segments (Theiler et al., 1992; Prichard and Theiler, 1994) either randomized each parcel independently, which keeps each parcel’s spectrum and variance but removes spatial structure, or applied one phase sequence to all parcels, which keeps the linear spatiotemporal covariance.

#### 2.3.4. Pulse-locked responses

##### Model

Within stimulation runs, the whole-cortex series of each coordinate was modelled with a finite impulse response (FIR) basis of eleven lags from 0 to 24 s after each scheduled pulse, with nuisance terms for segment means, within-segment trends and the framewise displacement and DVARS series. Lag 0 is the first volume acquired after the pulse. The primary outcome was the mean response at 4.8–12 s, averaged over runs within participant and target, then over targets and participants. The same model was applied to parcels more than 50 mm from the target, to the target neighbourhood (the parcel containing the target coordinate and those within 10 mm) minus that far mean, to each network and to each atlas. The three coordinates in the whole cortex, in far parcels and near minus far formed the family of nine primary tests; per-target, network and local tests formed separate families.

##### Null distribution

Because the FIR regressors nearly span the intercept, a schedule-locked response cannot be judged against zero. It was compared instead with the same schedule shifted circularly by a common amount in every run, which preserves the pulse intervals and any structure shared across runs (Winkler et al., 2014). Only shifts of at least eleven frames (26.4 s) were used (146 of 166), so that no pulse recaptures its own response, although shifted pulses can fall within the responses to other pulses. The two-sided *p* compares the deviation of the observed response from the mean over shifts with that of each shift, *p* = (1 +#{|*x_s_* − *x̄*| ≥ |*x*_obs_ − *x̄*|})*/*147, so the smallest attainable value is 0.0068 (details in Supplementary Section S1.7).

##### Validation

The test was validated on 500 null datasets built from the matched resting runs by phase randomization with one phase sequence shared by all parcels, preserving structure shared across runs. The tolerance set before the analysis required a 95% binomial interval for the false-positive rate that includes 5% with an upper bound not above 7%. A run-wise rotation, in which every run receives its own shift, was analysed for comparison, and the detection rate for a response of the observed size was estimated by adding it at the schedule.

##### Timing and motion

Three estimators of the coordinate series were compared: the primary zero-phase analytic signal; a history-only analytic signal, computed at each frame from that and the preceding frames (applied to residuals from the whole-run regression, so that it removes future information from the temporal estimation step only); and the primary estimator with the first post-pulse volume interpolated and excluded. A canonical haemodynamic response that begins after each pulse (Friston et al., 1998) was added to the matched resting runs to learn how each estimator places such a response. The FIR model was also applied to the framewise displacement and DVARS series, and the coordinate responses were re-estimated without motion covariates.

##### Local, scale-resolved and exploratory analyses

Local responses were expressed as their excess over the run’s mean response across the shifts and tested across participants (BH across parcels and, separately, target neighbourhoods); a target-swap test compared each participant’s own-target and other-target near-minus-far responses. The same FIR model and test were applied to the log amplitude of each scale and the phase agreement of each pair of scales (one correction family of six tests). In an exploratory lag-weighted FIR magnitude comparison, the excess FIR coefficients of the tilt response were weighted by the fraction of frames that carry each lag, summed and compared with the unadjusted rest–stimulation tilt difference; this is a descriptive scaling of the FIR response, not an estimate of the contribution of the pulses to the mean of a run (Supplementary Section S2.6.4).

#### 2.3.5. Target specificity and clinical groups

Whether the stimulated target could be identified from seven-network state profiles was tested by participant-held-out classification (regularized multinomial logistic regression; 107 training and 27 test participants; chance 1/11; details in Supplementary Section S1.8), compared with image intensity, tSNR, residual standard deviation and the conventional measures. All targets were also analysed jointly in repeated-measures models with participant fixed effects, FD and DVARS as run-level covariates and cluster-robust (participant) inference, both for the whole-run state of the stimulation runs and for the pulse-locked response; for the latter, an own-target contrast compared each target neighbourhood’s response when its own target was stimulated with the same participant’s response in that neighbourhood when other targets were stimulated, with the three estimators of the timing analysis (Supplementary Section S1.8). The whole-run target tests, the pulse-locked target tests and the own-target timing tests formed separate families. Target locality was quantified by a distance coefficient: for each participant, the rank of each parcel’s target-specific change magnitude (centred across that participant’s targets) was associated with the rank of its distance from the target, and the participant coefficients were averaged with HC3 inference under increasing adjustment for image properties. Negative coefficients indicate larger target-specific change near the target; image intensity, tSNR and band amplitude were analysed with the same procedure. Association between target-specific change in remote parcels (more than 50 mm away) and their tract connectivity to the target was compared with rewired and node-permuted connectivity. Group effects (symptoms, trauma exposure and their interaction) were tested for every outcome with HC3 linear models and by cross-validated classification.

#### 2.3.6. Multiple-comparison correction and software

Benjamini–Hochberg correction was applied within families of related tests, each defined with its analysis above, so that every *q* value refers to the question its analysis addresses. Supplementary Table S4 lists all families with the number of tests and the numbers below *p* = 0.05 and *q* = 0.05. Analyses used Python 3.12.8 with NumPy 2.3.5 (Harris et al., 2020), SciPy 1.16.0 (Virtanen et al., 2020), pandas 3.0.3 (McKinney, 2010), statsmodels 0.14.6 (Seabold and Perktold, 2010), scikit-learn 1.9.0 (Pedregosa et al., 2011), nibabel 5.4.2 (Markiewicz et al., 2026), nilearn 0.13.1 (Abraham et al., 2014) and Matplotlib 3.10.8 (Hunter, 2007). The complete pipeline was verified on synthetic signals with known trajectories (Supplementary Figure S3).

## 3. Results

Supplementary Sections S2.1–S2.7 follow the order of the sections below and give the complete statistics, tables and figures for each.

### 3.1. Properties of the regional multiscale coordinates

Controlled examples demonstrated that the coordinates capture distinct properties of the reconstructed scale components (Figure 1). In the controlled examples, shifting the phase of the middle and fine components lowers *C_ϕ_* from 1 to −0.5 and leaves both amplitude coordinates unchanged; enlarging the fine component raises both dispersion and tilt; and enlarging the middle component raises dispersion by the same amount while leaving tilt at zero, because tilt contrasts only the fine and broad ends of the spectrum (Figure 1E). In one resting parcel, the band-limited components drift in and out of phase while their amplitudes change in relative size (Figure 1D).

At rest, the cortical averages were *C_ϕ_* = 0.025, *D̃* = 0.49 and *T* = 0.18: mean cross-scale phase alignment was close to zero, amplitude was moderately unequal across scales and leaned slightly toward fine scales. Resolved by scale, whole-cortex log amplitude at rest was highest at the fine scale (−2.01) and lowest at the middle scale (−2.43, broad −2.27), and phase agreement was highest between the middle and fine scales (0.043), lower between the broad and fine scales (0.022) and lowest between the broad and middle scales (0.011); the mean of the three pairs equals the cortical phase alignment. Within parcels, phase alignment was almost uncorrelated with either amplitude coordinate across eligible frames (*r* = 0.01 and 0.02 at rest), whereas dispersion and tilt correlated moderately (*r* = 0.26 at rest and 0.34 during stimulation; Supplementary Figure S4). Rest–stimulation parcel maps were reproducible between random halves of participants (median *r* = 0.70, 0.79 and 0.83 for *C_ϕ_*, *D̃* and *T*). Applied to synthetic signals with known trajectories, the complete pipeline recovered phase alignment and tilt with *r >* 0.97 at every sampling interval and noise level; recovery of dispersion declined under heavy noise (Supplementary Figure S3). After exclusion of ineligible frames, a median of 152.7 of 167 frames (366 s) per resting run and 152.6 per stimulation run entered the state analyses (Supplementary Table S3).

### 3.2. Individual information in regional state maps

A representation intended for comparisons within participants should carry information about the individual. State maps identified individuals across days, receive coils and repetition times (Figure 2A). With all three coordinates, 79.3% of the 145 participants were matched to themselves between the resting day and the stimulation day (chance 0.7%; permutation *p* = 0.001), and 99.2% between halves of their targets within the stimulation day. Phase alignment alone identified 77.9% and tilt 67.9%; dispersion identified 40.0%, similar to tSNR maps (39.3%) and well above image-intensity maps (10.3%). Identification remained above chance on the tested node-permuted graphs: decompositions on five such graphs identified 68–74% of participants from phase alignment and 74–79% from tilt.

**Figure 2:**
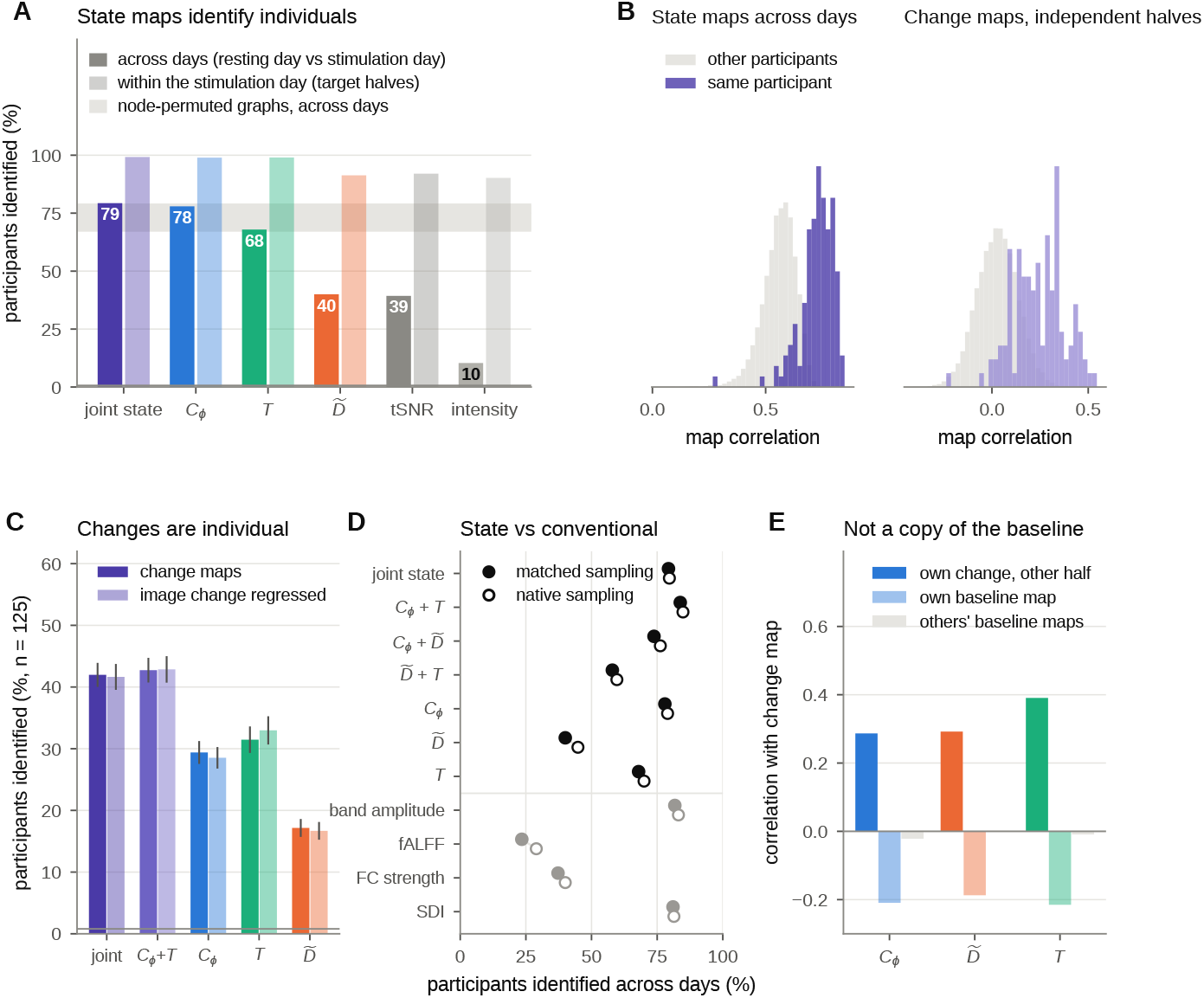
Individual information in state maps and in their differences. (A) Participants identified across days (resting day against stimulation day; different session, receive coil and repetition time) and within the stimulation day (halves of the participant’s targets), for the joint state, each coordinate, tSNR and image intensity. Grey band: phase alignment and tilt computed on five node-permuted graphs, across days. Horizontal line: chance (0.7%). (B) Correlations of each participant’s map with their own (coloured) and other participants’ maps (grey), for state maps across days and for change maps from separately processed halves. (C) Identification from change maps (125 participants; mean and SD over 100 partitions), without and with each participant’s tSNR- and intensity-change maps regressed out; chance 0.8%. (D) Cross-day identification of the state, its coordinate subsets and conventional measures computed from the same residuals, with resting runs at matched (filled) and native (open) sampling. (E) Correlation of change maps with the participant’s change map from the other half, with the participant’s own resting map and with other participants’ resting maps.

Rest–stimulation differences were also individual. Change maps computed from separately processed halves of the data identified 42.0% of 125 participants (chance 0.8%), and 41.6% after each participant’s tSNR- and intensity-change maps had been regressed out (Figure 2B–C; Table 4); own-target-minus-other-target maps were also reproducible between halves of the stimulation runs (*r* = 0.20 for tilt; permutation *p* = 0.001).

**Table 3:** The three coordinates of the regional state and the question each answers about how the spatial scales of the structural connectome combine within a region.

| Coordinate | Question it answers | Definition |
|---|---|---|
| Cross-scale phase alignment, *C*<sub>*ϕ*</sub> | How closely aligned are the phases of the regional scale components? | Mean cosine of the pairwise phase differences (Equation 3) |
| Amplitude dispersion, $\widetilde{D}$ | How unevenly is amplitude distributed across scales? | Root-mean-square centred log-ratio of the amplitudes (Equation 5) |
| Scale tilt, *T* | Is relative amplitude weighted toward fine or broad structural scales? | Fine-versus-broad log-ratio contrast (Equation 6) |

**Table 4:** The multiscale state, its individual coordinates and conventional parcel-level measures, computed from the same residuals and evaluated identically. Cross-day: participants identified between the resting and the stimulation day (145 participants, both matching directions averaged; chance 0.7%), with resting runs at matched or native sampling. Change maps: identification from separately processed halves (125 participants, mean of 100 target partitions; chance 0.8%); in parentheses, after regressing out each participant’s tSNR- and intensity-change maps. *d*_adj_: whole-cortex rest–stimulation effect with FD/DVARS adjustment. Parcels: parcels that differ (BH across 200; multivariate test for sets of coordinates), with FD/DVARS adjustment and with additional tSNR adjustment.

|  | Cross-day (%) |  | Change maps | *d*<sub>adj</sub> |  | Parcels |  |
| Measure | matched | native | (%) | matched | native | FD/DVARS adjustment | + tSNR |
|---|---|---|---|---|---|---|---|
| Joint state (*C*<sub>*ϕ*</sub>, *D̃*, *T*) | 79.3 | 79.7 | 42.0 (41.6) | – | – | 181 | 175 |
| *C*<sub>*ϕ*</sub> and *T* | 83.8 | 84.8 | 42.7 (42.9) | – | – | 181 | 156 |
| *C*<sub>*ϕ*</sub> and *D̃* | 73.8 | 76.2 | 33.6 (32.4) | – | – | 112 | 45 |
| *D̃* and *T* | 57.9 | 59.7 | 32.2 (32.0) | – | – | 176 | 167 |
| *C*<sub>*ϕ*</sub> | 77.9 | 79.0 | 29.4 (28.5) | −0.47 | −0.47 | 43 | 10 |
| *T* | 67.9 | 70.0 | 31.5 (33.0) | +0.61 | +0.66 | 168 | 107 |
| *D̃* | 40.0 | 44.8 | 17.2 (16.7) | +0.42 | +0.28 | 83 | 11 |
| BOLD band amplitude (log) | 81.7 | 83.1 | – | +0.04 | +0.07 | 43 | 37 |
| fALFF | 23.4 | 29.0 | – | −0.70 | +1.44 | 165 | 80 |
| Connectivity strength | 37.2 | 40.0 | – | −0.46 | −0.50 | 187 | 155 |
| Structural decoupling index | 81.0 | 81.4 | – | +1.01 | +0.80 | 162 | 87 |
| tSNR | 39.3 | – | – | – | – | – | – |
| Image intensity | 10.3 | – | – | – | – | – | – |

The state was not more identifiable than every conventional measure (Figure 2D; Table 4): band amplitude (81.7%) and the structural decoupling index (81.0%) identified participants as well as the joint state, and several conventional measures also differed between rest and stimulation.

### 3.3. Differences in state location and distribution between acquisitions

Resting and stimulation acquisitions differed in the location and distribution of regional multiscale states. Stimulation runs had slightly higher framewise displacement than resting runs (*d_z_* = 0.25), lower DVARS (*d_z_* = −0.67) and 16% lower tSNR (*d_z_* = −1.22), as expected from the single-channel receive coil. The comparisons below use matched sampling and FD/DVARS adjustment unless stated otherwise (Table 5).

**Table 5:**
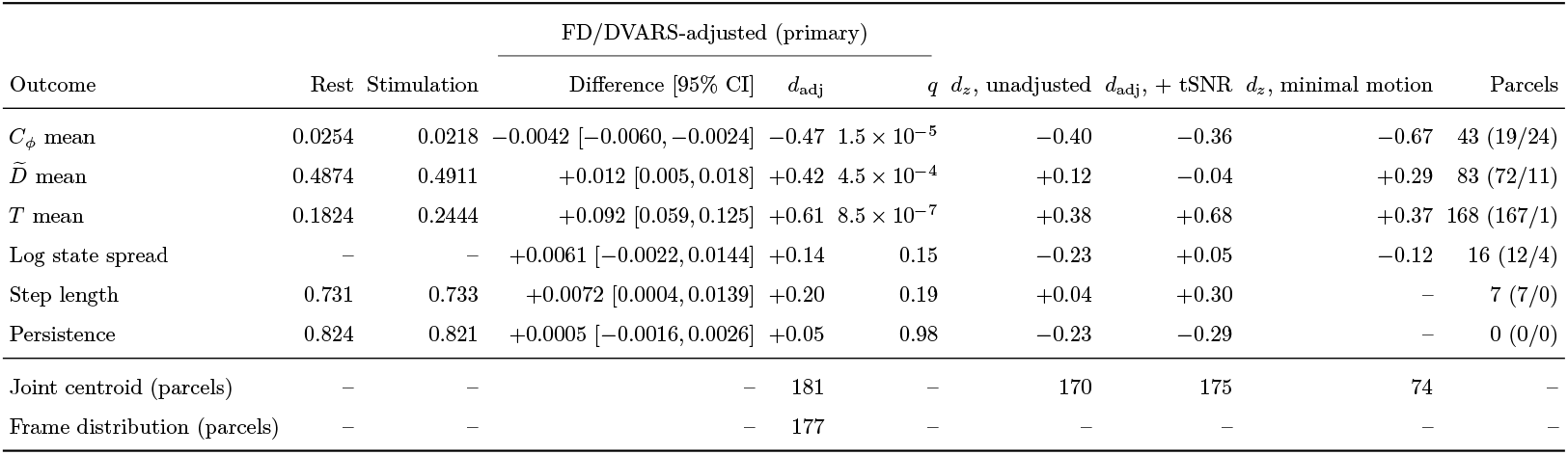
Whole-cortex rest–stimulation contrasts (145 participants; resting runs at matched sampling). Rest and stimulation: group means of the coordinates and of step length and persistence (standardized units). Difference: stimulation minus rest with FD/DVARS adjustment (FD and DVARS changes as covariates; HC3 95% CI); log spread in log units, step length per 2.4-s frame. *d*_adj_: adjusted standardized effect (intercept divided by residual SD) with FD/DVARS adjustment and with additional tSNR adjustment; *d_z_*: unadjusted paired standardized difference in all participants and in the 49 participants with the smallest change in motion. *q*: BH within the four primary whole-cortex tests (coordinate means and spread) or within the movement family. Parcels: parcels that differ with FD/DVARS adjustment (BH across 200; increases/decreases); for the centroid and the frame distribution, the number of parcels that differ under each estimate.

#### Location

The centroid of the state differed between rest and stimulation in 181 of 200 parcels (multivariate intercept test, BH across parcels; 179 with sign-flip calibration; Figure 3C). Two coordinates carried most of the difference (Figure 3A,E). Phase alignment was lower during stimulation runs by −0.0042 (95% CI [−0.0060, −0.0024]; 17% of its resting level; *d*_adj_ = −0.47, *q* = 1.5 × 10^−5^), with 43 parcels differing in either direction (24 lower, 19 higher). Tilt was higher by +0.092 ([0.059, 0.125]; *d*_adj_ = 0.61, *q* = 8.5 × 10^−7^); in 167 of the 168 parcels that differed, amplitude leaned further toward fine scales. Dispersion was also higher (+0.012, [0.005, 0.018]; *d*_adj_ = 0.42; 83 parcels). The full-run correlations between scale components were slightly lower during stimulation (mean over scale pairs Δ*z* = −0.007, [−0.011, −0.003], *q <* 0.001; Supplementary Figure S5), consistent with the lower phase alignment.

**Figure 3:**
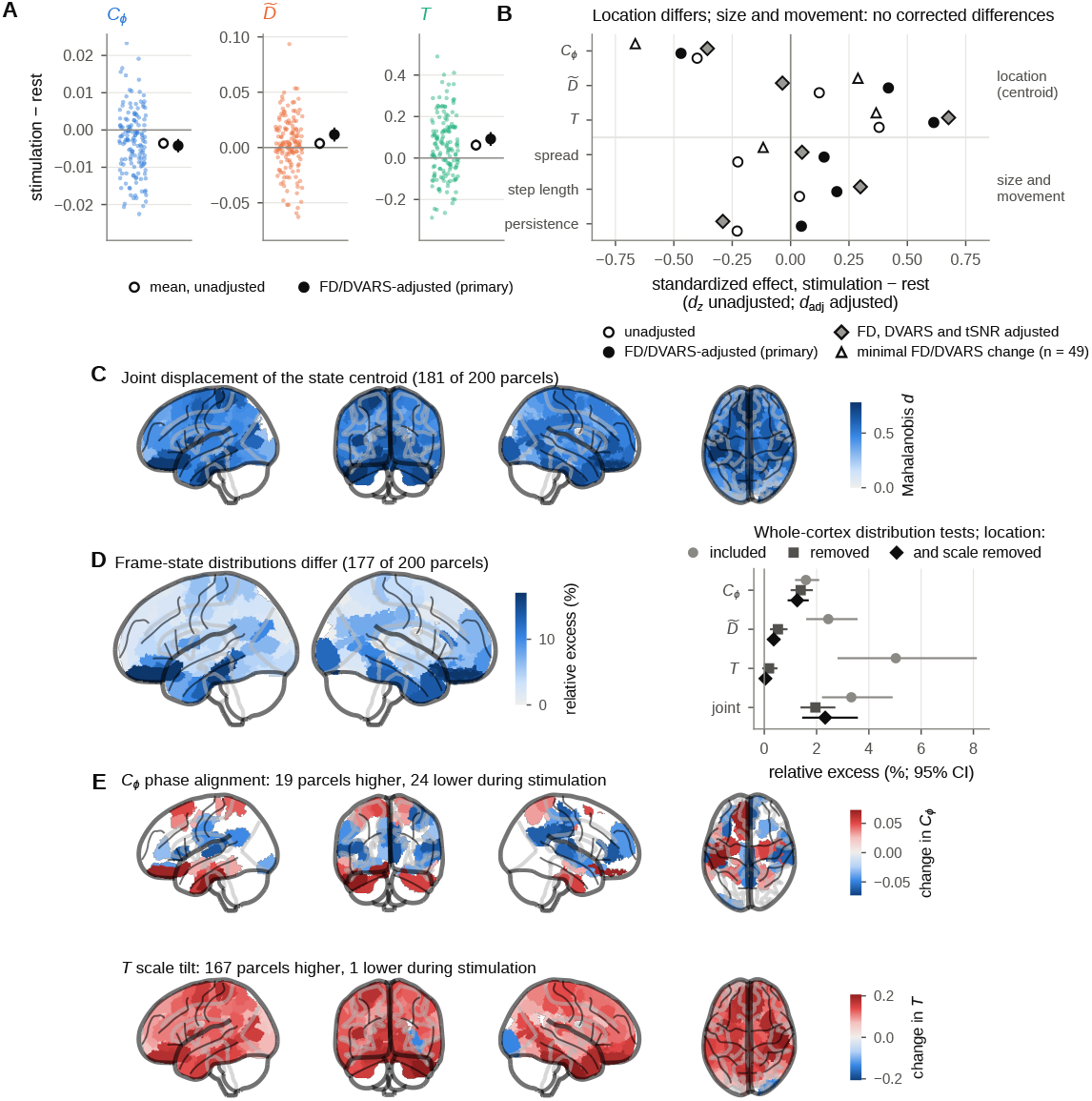
Regional state locations and distributions differ between rest and stimulation. (A) Difference in each participant’s whole-cortex coordinate means (points), with the unadjusted mean and the FD/DVARS-adjusted estimate (95% CIs). (B) Standardized effects for location (coordinate means) and for size and movement (log spread, mean step length, persistence) under four estimates: unadjusted (*d_z_*), FD/DVARS-adjusted (*d*_adj_, primary), additionally tSNR-adjusted, and unadjusted in the 49 participants with the smallest change in FD and DVARS (movement: first three only). (C) Joint displacement of the state centroid 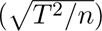 in the 181 parcels where it survives BH correction. (D) Left: relative excess of between-condition over within-condition dissimilarity of frame-state distributions in the 177 parcels that differ in the adjusted test; the measure includes differences in location. Right: unadjusted whole-cortex relative excess (95% participant-bootstrap intervals) with location included, with each run’s location removed and with location and scale removed; tilt differences are predominantly associated with location (parcel maps in Supplementary Figure S8). (E) Signed parcel differences of phase alignment and tilt with FD/DVARS adjustment where they survive BH correction across 200 parcels. Maps are glass-brain projections (left sagittal, coronal, right sagittal, axial; D, sagittal views only).

#### Distribution

In the FD/DVARS-adjusted tests, state distributions differed between rest and stimulation in all 200 parcels for participant summaries and in 177 parcels for frames within participants (both whole-cortex *q <* 10^−4^; Figure 3D); descriptively, the between-condition dissimilarity of frame distributions exceeded the within-condition dissimilarity by 3.3% (unadjusted; Supplementary Figure S7). Because these quantities also respond to differences in location, the frame-level analysis was repeated with every run centred on its own centroid (Supplementary Table S6). Adjusted tests still detected differences in the joint state (142 parcels; whole-cortex *q <* 10^−4^) and in phase alignment (45 parcels), with unadjusted relative excesses of 2.0% and 1.4%. For tilt, the relative excess fell from 5.0% to 0.2% and 11 parcels differed, although the whole-cortex adjusted test remained significant (*q* = 0.003). With each run’s spread also removed, the joint state differed in 155 parcels, whereas no single coordinate differed in more than 39 parcels. These remaining differences may arise from the shape of the individual coordinate distributions, from the dependence between coordinates, or from both, and the tests do not separate the two. The pattern held with a single stimulation run per participant and in every tertile of resting tSNR (Supplementary Section S2.3 and Table S7). Tilt differences were therefore predominantly associated with location, with smaller residual distribution differences, whereas phase alignment and the joint state also differed in distribution shape: typical relative amplitude shifted toward fine scales, whereas the phase relationships among the scales also differed in the states visited.

#### Size and movement

No significant corrected whole-cortex differences in trajectory size or movement were detected in the primary analysis: log spread differed by +0.006 (*d*_adj_ = +0.14, *q* = 0.15), mean step length by +0.007 standardized units per frame (*d*_adj_ = +0.20, *q* = 0.19) and persistence by +0.0005 (*d*_adj_ = +0.05, *q* = 0.98). Smaller spread and lower persistence without adjustment (*d_z_* = −0.23 each) were not present with FD/DVARS adjustment, and size and movement were sensitive to the resting-run sampling (Section 3.5; Supplementary Section S2.3).

#### Dependence on the adjustment model

Only 30 of 145 participants had a non-negative change in DVARS, so the FD/DVARS-adjusted model extrapolates to zero change. Lower phase alignment and higher tilt were nevertheless present without adjustment (*d_z_* = −0.40 and +0.38), with additional tSNR adjustment (*d*_adj_ = −0.36 and +0.68) and in the 49 participants whose FD and DVARS changed least (*d_z_* = −0.67 and +0.37; Table 5). The dispersion difference was absent with additional tSNR adjustment (*d*_adj_ = −0.04) and is not interpreted further.

### 3.4. Scale-resolved and network-level differences

The coordinate differences can be traced to relationships among specific scales (Figure 4A–B). Broad-scale log amplitude was lower during stimulation (−0.063, *q* = 0.037), middle-scale amplitude did not differ detectably (+0.009, *q* = 0.62) and fine-scale amplitude was higher (+0.067, *q <* 10^−4^), so relative amplitude shifted toward fine scales through both a broad-scale decrease and a fine-scale increase. With additional adjustment for tSNR, the fine-scale increase was no longer detected (+0.011, *p* = 0.56), whereas the broad-scale decrease remained (−0.133, *p* = 0.012). For spatially white noise, the fine scale carries most of the variance (root-mean-square 0.91, against 0.32 and 0.13 for the middle and broad scales), so the fine-scale part of the difference is sensitive to signal quality, whereas the broad-scale part is not. The lower phase alignment was carried mainly by the two ends of the spectrum: phase agreement between the broad and fine scales decreased by −0.0069 (*q <* 10^−4^), whereas that between the broad and middle (−0.0037, *q* = 0.068) and between the middle and fine scales (−0.0020, *q* = 0.29) changed less.

**Figure 4:**
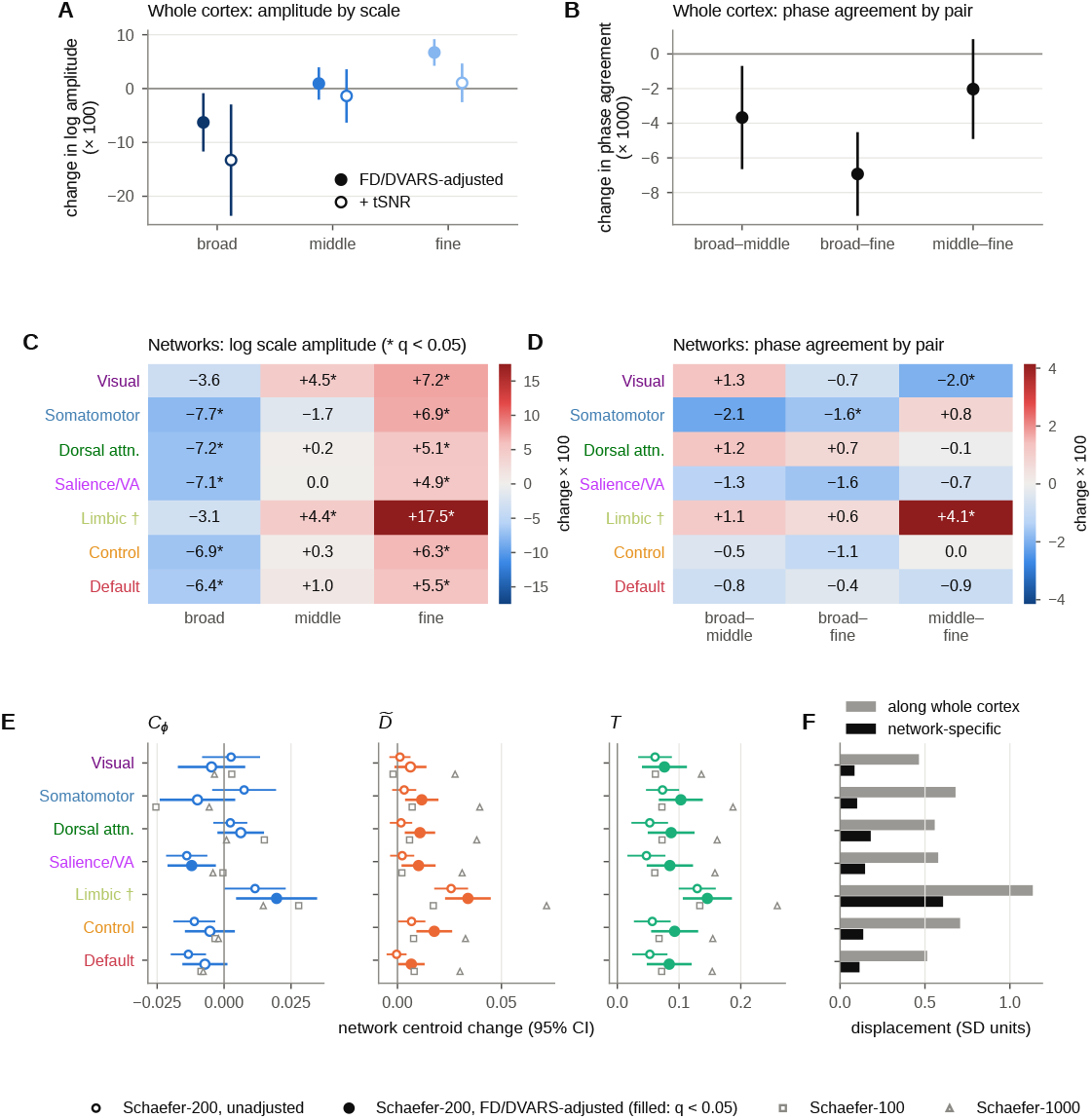
Scale-resolved and network results. (A) Rest–stimulation change of the whole-cortex log amplitude of each scale, FD/DVARS-adjusted (filled; 95% CI) and with additional tSNR adjustment (open; interval derived from the test *p* value). (B) Change of the phase agreement of each pair of scales (FD/DVARS-adjusted; 95% CI); their mean is the change in *C_ϕ_*. (C, D) The same quantities in each network of Schaefer-200 (FD/DVARS-adjusted, ×100; ^∗^*q <* 0.05). (E) Change of the network centroid for each coordinate (95% CIs), unadjusted (open) and FD/DVARS-adjusted (filled where *q <* 0.05), with adjusted estimates in Schaefer-100 (squares) and Schaefer-1000 (triangles). (F) Magnitude of each network’s displacement (FD/DVARS-adjusted; SD units), divided into the part along the displacement of the whole cortex and the part orthogonal to it. ^†^The limbic network has the lowest resting tSNR.

#### Networks

The rest–stimulation difference varied across the seven networks (Figure 4C–F). The between-network differences of the displacement vectors were non-zero (*F*_18,125_ = 7.9 with FD/DVARS adjustment; sign-flip *p* = 0.0001) and were retained across the tested controls and in Schaefer-100 and Schaefer-1000 (Supplementary Table S10), although their alignment with the network partition beyond spatial smoothness depended on atlas and model. The shared part of the displacement was the tilt difference, present in every network (+0.08 to +0.15), with less broad-scale amplitude in five networks and more fine-scale amplitude in all seven; the network-specific part was mainly phase alignment, lower in the salience/ventral attention network (*q* = 0.034) and higher in the limbic network, which differed most but also had the lowest resting tSNR (Supplementary Section S2.4).

The acquisition differences thus lay mainly at the two ends of the connectome spectrum. Relative amplitude shifted toward fine scales, through a broad-scale decrease that remained with tSNR adjustment and a fine-scale increase that did not, and the broad and fine components were less aligned in phase, while the middle scale changed little; the shift in relative amplitude was shared by all networks, whereas the phase difference varied between them.

### 3.5. Anatomical and measurement sensitivity analyses

How these differences can be interpreted depends on whether they reflect the anatomy of the connectome rather than spatial filtering as such, and on how far they depend on measurement choices that differ between the acquisitions. We therefore recomputed them on null graphs and under alternative signal scalings, analysis settings, atlases, resting samplings and tissue-signal models.

#### The anatomical connectome

Of the three coordinates, only tilt depended clearly on the anatomical arrangement of the graph (Figure 5; Table 6). At rest, BOLD amplitude was concentrated in the smooth components of the anatomical graph: resting tilt was 0.18, against means of 0.33 on rewired and 0.41 on node-permuted graphs, and lower than on every one of the 200 null graphs (*p* = 0.010 for each family, the smallest attainable; *q* = 0.017). The rest–stimulation tilt difference was larger on the anatomical graph (*d*_adj_ = 0.61) than on every rewired and node-permuted graph (central 95% ranges 0.47–0.50 and 0.43–0.48; both *p* = 0.010, *q* = 0.017); at the participant level, the anatomical-minus-permuted difference was +0.16 ([0.12, 0.21]). The tilt difference was also present on the tract-dominant and geometric references (*d*_adj_ = 0.60 and 0.69). The phase-alignment difference was as large on null graphs as on the anatomical graph (rewired *p* = 0.68; node-permuted *p* = 0.24) and was small on the geometric graph (−0.12). Dispersion exceeded node-permuted graphs (*p* = 0.010) but not rewired graphs (*p* = 0.20), indicating dependence on degree and wiring-length structure rather than on the specific anatomy.

**Figure 5:**
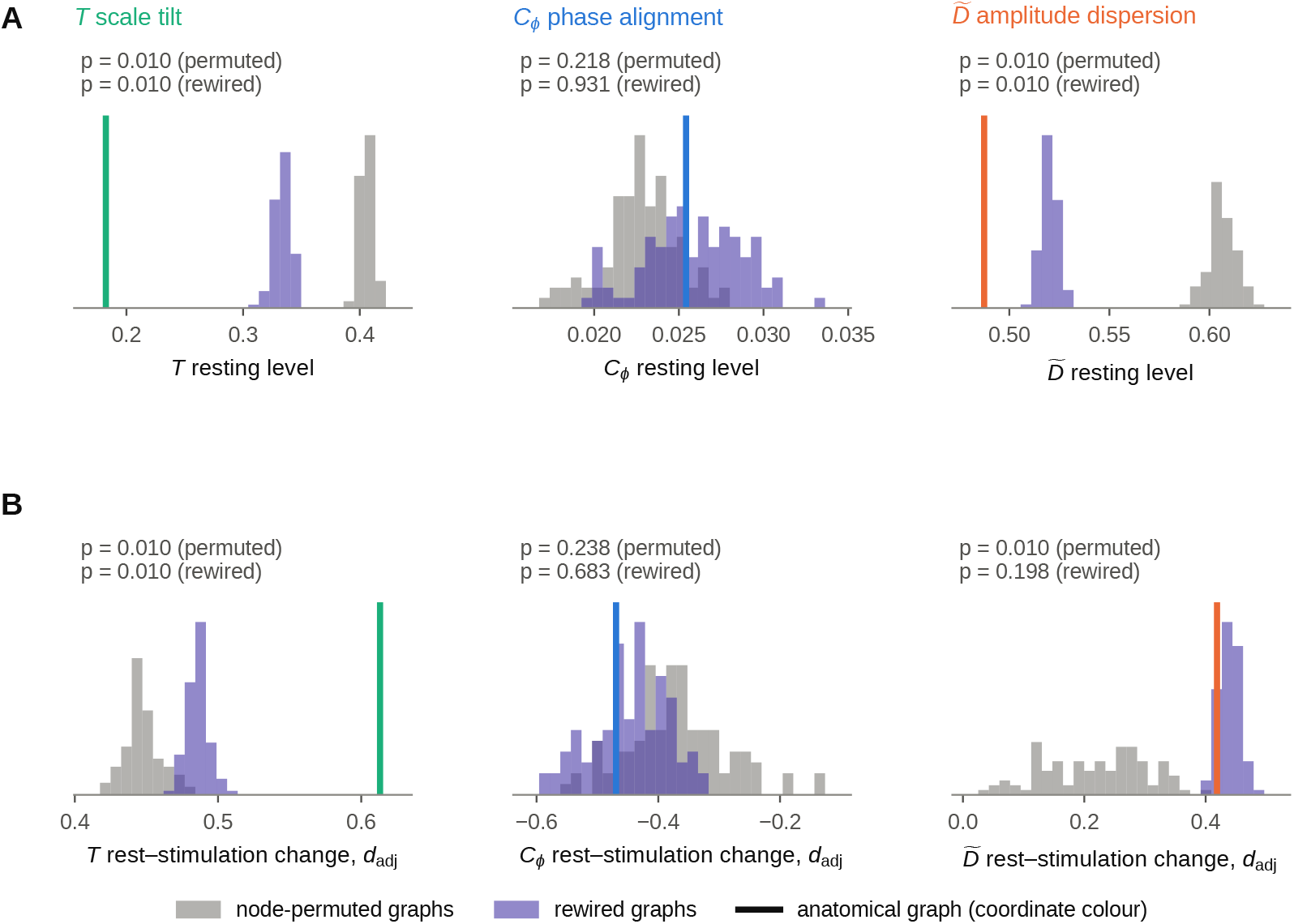
Dependence on the anatomical arrangement of the connectome. (A) Resting level of each coordinate on the anatomical graph (vertical line) and on 100 node-permuted (grey) and 100 rewired graphs (violet). (B) Rest–stimulation effects (*d*_adj_, FD/DVARS-adjusted) on the same graphs. *p*, two-sided rank tests of the anatomical point estimate against each ensemble (smallest attainable 0.010).

**Table 6:** Resting coordinate levels and rest–stimulation effects (*d*_adj_, FD/DVARS-adjusted) on the anatomical graph, two alternative anatomical references and two ensembles of 100 null graphs. Ensembles: mean and central 95% range of the null-graph point estimates; *p*, two-sided rank test of the anatomical point estimate against the ensemble (smallest attainable 0.010); *q*, BH within the 12 ensemble tests. The rank test does not propagate the sampling uncertainty of the anatomical estimate.

|  | Resting level |  |  | Rest–stimulation *d*<sub>adj</sub> |  |  |
| Reference | *C*<sub>*ϕ*</sub> | *D̃* | *T* | *C*<sub>*ϕ*</sub> | *D̃* | *T* |
|---|---|---|---|---|---|---|
| HCP1065 hybrid (primary) | 0.0254 | 0.487 | 0.182 | −0.47 | +0.42 | +0.61 |
| Tract-dominant | 0.0441 | 0.489 | 0.199 | −0.43 | +0.39 | +0.60 |
| Geometric 8-nearest-neighbour | 0.0085 | 0.501 | −0.119 | −0.12 | −0.12 | +0.69 |
| Rewired (100 graphs), mean | 0.0258 | 0.520 | 0.334 | −0.45 | +0.44 | +0.49 |
| 2.5–97.5% | [0.0203, 0.0307] | [0.511, 0.529] | [0.320, 0.346] | [−0.57, −0.34] | [0.41, 0.47] | [0.47, 0.50] |
| anatomical vs ensemble, *p* (*q*) | 0.931 (0.931) | 0.010 (0.017) | 0.010 (0.017) | 0.683 (0.745) | 0.198 (0.285) | 0.010 (0.017) |
| Node-permuted (100 graphs), mean | 0.0228 | 0.606 | 0.405 | −0.37 | +0.22 | +0.45 |
| 2.5–97.5% | [0.0180, 0.0270] | [0.593, 0.621] | [0.396, 0.415] | [−0.52, −0.18] | [0.06, 0.35] | [0.43, 0.48] |
| anatomical vs ensemble, *p* (*q*) | 0.218 (0.285) | 0.010 (0.017) | 0.010 (0.017) | 0.238 (0.285) | 0.010 (0.017) | 0.010 (0.017) |

#### Signal scaling

Percent-signal-change scaling before the decomposition determined the sign of the phase-alignment difference (Figure 6A; Supplementary Figure S9). Relative image intensity differed between rest and stimulation in 187 of 200 parcels, as expected from a change of receive coil. In scanner units, this spatial gain reversed the phase-alignment difference (*d*_adj_ = +0.45), and surrogates that kept each parcel’s spectrum and variance reproduced the reversal. With each parcel scaled to unit variance, the difference was negative again (−0.51). Tilt was similar under all three scalings (+0.66, +0.61 and +0.64). In percent signal change, the phase-alignment difference exceeded that of spatially independent surrogates (difference −0.0021, *p* = 0.006) and was reproduced by covariance-preserving surrogates with one phase sequence shared by all parcels (difference −0.0001, *p* = 0.87).

**Figure 6:**
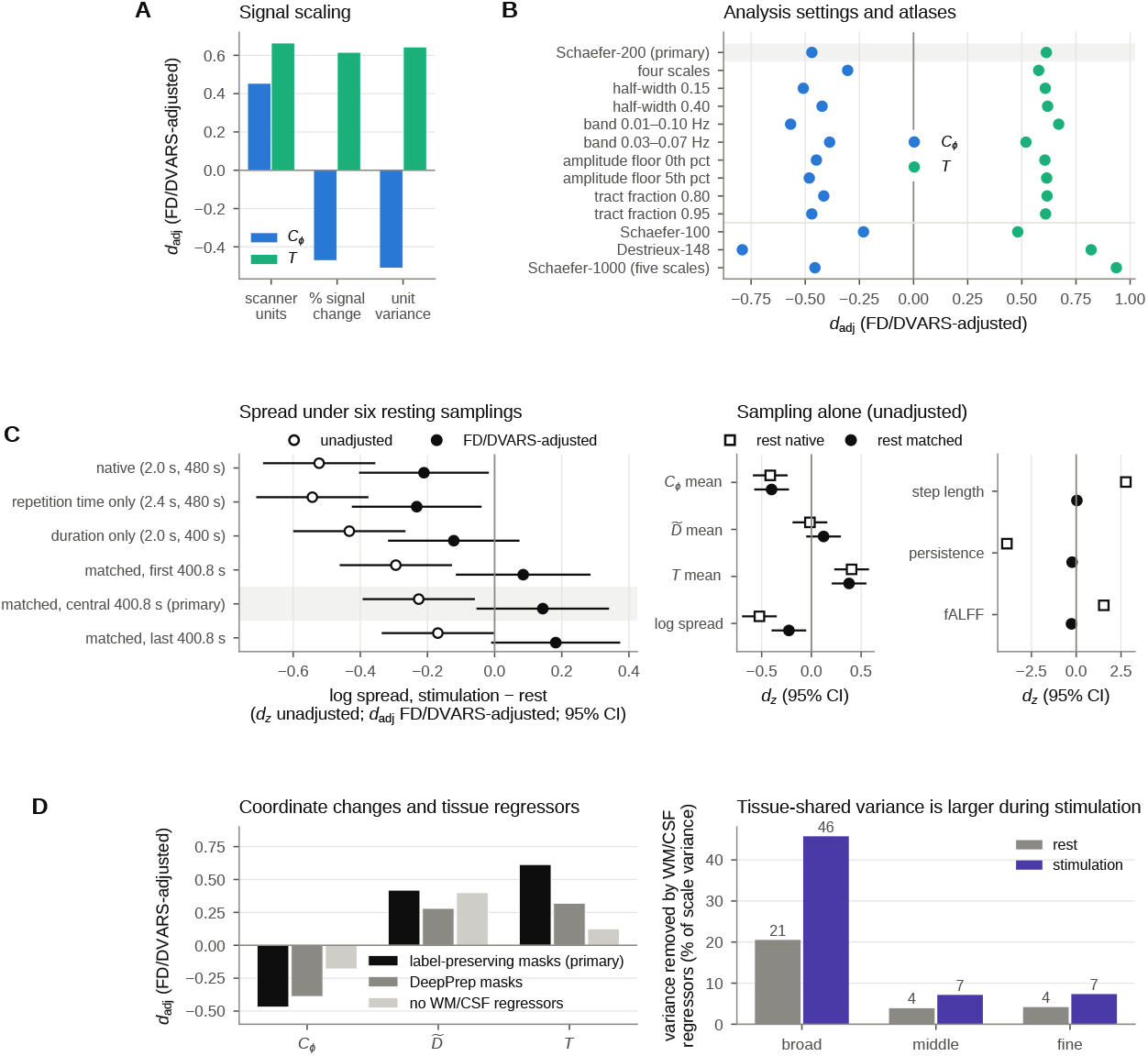
Measurement sensitivity. (A) Coordinate effects with residuals in scanner units, in percent signal change (primary) and scaled to unit variance. (B) Whole-cortex phase-alignment and tilt effects (*d*_adj_) under the primary and nine alternative analysis settings and in the three replication atlases. (C) Left: rest–stimulation difference in log spread under six resting samplings, unadjusted (*d_z_*, open) and FD/DVARS-adjusted (*d*_adj_, filled), with 95% CIs; shaded, primary sampling. Right: the effect of sampling alone, without adjustment: resting runs at native (squares) and matched sampling (circles), for the coordinate means and spread and for step length, persistence and fALFF (note the different scale). The complete comparison is in Supplementary Section S2.5.3 and Figure S11. (D) Left: whole-cortex coordinate effects with tissue signals from label-preserving masks (primary), from DeepPrep’s masks and without tissue regressors. Right: percentage of each scale’s variance removed by the tissue regressors at rest and during stimulation.

#### Settings and atlases

Across the primary and nine alternative settings, 168–187 of 200 parcels differed in location, phase alignment was lower (*d*_adj_ = −0.30 to −0.57) and tilt higher (+0.52 to +0.67) (Figure 6B; Supplementary Table S11). The same pattern held in every atlas (−0.23 to −0.79 and +0.48 to +0.94; Supplementary Figure S10). The result does not depend on dividing the spectrum into three scales: with four scales in Schaefer-200, phase alignment was lower (*d*_adj_ = −0.30) and tilt higher (+0.58) in 179 parcels, and with five scales in Schaefer-1000 the corresponding effects were −0.46 and +0.94 (995 of 1,000 parcels; Supplementary Section S2.5.2).

#### Temporal sampling and observation duration

The coordinate means were nearly insensitive to the sampling of the resting runs: across six samplings, phase alignment differed by *d*_adj_ = −0.44 to −0.47 and tilt by +0.61 to +0.66 (Figure 6C; Supplementary Section S2.5.3). Spread, movement and fALFF were strongly affected. With resting runs at native sampling, spread was smaller during stimulation without adjustment (*d_z_* = −0.52), and matching both repetition time and duration reduced this difference (−0.23 unadjusted; +0.14 with FD/DVARS adjustment). Step length and persistence, which are defined per frame, differed greatly at native sampling, and fALFF reversed in sign, for which the frequency range of its denominator is a plausible contributor. Matched sampling is therefore the primary comparison for these measures; it does not remove all differences between rest and stimulation.

#### Tissue signals

The phase-alignment and tilt differences depended on removing signals shared with white matter and cerebrospinal fluid (Figure 6D; Supplementary Table S17): without tissue regressors they were weak (*d*_adj_ = −0.18 and +0.12). The tissue regressors removed more than twice as much broad-scale variance from stimulation runs as from resting runs (45.8% against 20.5%), and somewhat more at the middle and fine scales (7.1% against 3.9%, and 7.3% against 4.2%), so stimulation runs carry a larger, broad, tissue-shared component, and the coordinates describe the signal that remains after its removal. Global signal regression and anatomical CompCor retained both differences.

### 3.6. Pulse-locked changes in scale tilt

Within stimulation runs, coil, session and acquisition are constant, and the timing of the pulses is the manipulated variable. We therefore asked whether the multiscale state, and in particular the balance and coordination of the scales, changed in a manner aligned to the pulse schedule. Tilt was higher 4.8–12 s after the pulses than expected from shifted placements of the same schedule (Figure 7B). In the whole cortex, the mean response in this window was 0.0122, against a mean of 0.0027 over the 146 shifted schedules (*z* = 3.9); it was larger than for every shifted schedule (*p* = 0.0068, the smallest attainable; *q* = 0.012 in the family of nine primary tests). The response was similar in all four atlases (each *p* = 0.0068; Figure 7C), was present in parcels more than 50 mm from the target (0.0121; *q* = 0.012) and was larger near the target than far from it (near minus far 0.0061, against −0.0018 for the shifted schedules; *q* = 0.012). It was present in six of the seven networks in Schaefer-200 (all but the limbic network; each *q* = 0.018; Figure 7D) and in five and seven networks in Schaefer-100 and Schaefer-1000. No association with dispersion was detected (*p* = 0.71).

**Figure 7:**
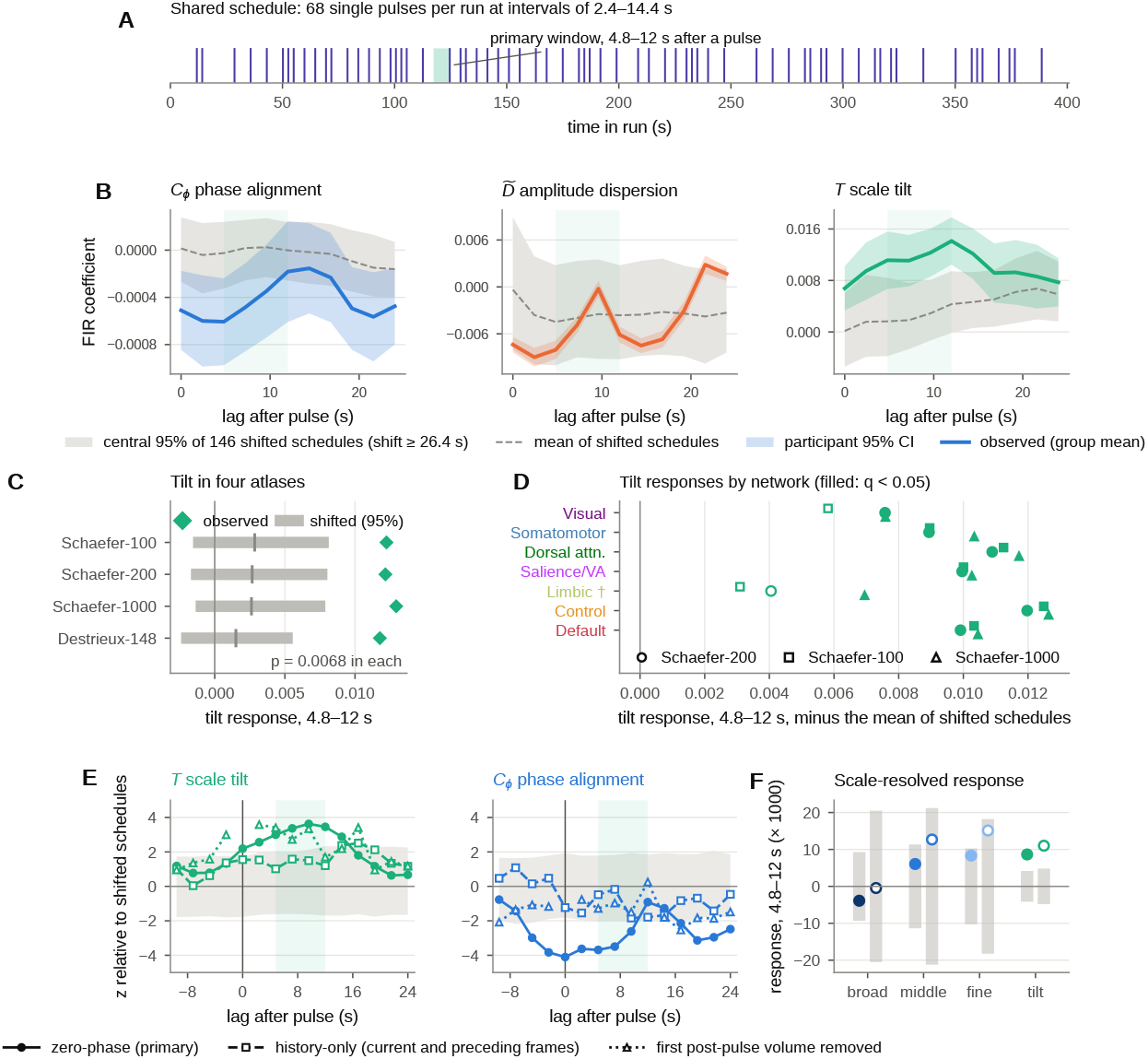
Tilt exhibits a pulse-locked response. (A) The pulse schedule shared by all stimulation runs, with the primary response window after one pulse. (B) Whole-cortex FIR responses of each coordinate (group mean and participant 95% CI) against the 146 common shifts of the schedule by at least 26.4 s (grey band, central 95%; dashed, mean). Shaded: primary window, 4.8–12 s. (C) Tilt response in the primary window in four atlases, against the central 95% of the shifted schedules (bars; tick, mean). (D) Tilt response minus the mean of the shifted schedules for each network in three atlases (filled, *q <* 0.05). (E) Response at each lag in an extended FIR model with four pre-pulse lags, as *z* relative to the shifted schedules, for the zero-phase estimator (primary), a history-only estimator using the current and preceding frames, and the zero-phase estimator with the first post-pulse volume removed; grey band, central 95% of the same standardized response over the shifted schedules (zero-phase). (F) Scale-resolved response: whole-cortex log amplitude of each scale and tilt in the primary window, relative to the mean of the shifted schedules, with the zero-phase estimator (filled) and without the first post-pulse volume (open); grey bars, ±1.96 standard deviations of the shifted schedules. The validation of the test on null data is shown in Supplementary Figure S12.

#### Properties and calibration of the test

Because the pulses are dense, shifted placements overlap with the responses to other pulses, but their primary-window regressors correlated only weakly with the original one (median *r* = 0.07), and the observed response exceeded every shifted response for each tested minimum shift (5–30 frames) (Supplementary Section S2.6.1). On 500 null datasets built from the resting runs, which contain no pulses, the test rejected the null hypothesis at *p <* 0.05 in 5.2% of datasets for tilt (95% CI 3.4–7.5%), with an upper bound narrowly above the tolerance of 7% set before the analysis, whereas a run-wise rotation was poorly calibrated (Supplementary Figure S12). A response of the observed size was detected in about half of simulated datasets.

#### Timing and motion

In an extended FIR model with four pre-pulse lags, tilt was within the range of the shifted schedules before the pulse and peaked at 9.6 s (Figure 7E). The primary-window response was similar without the first post-pulse volume (*z* = 3.8) and weaker with a history-only estimator (*z* = 1.7), which in simulations had about half the sensitivity of the zero-phase estimator (Supplementary Figure S13). Because the estimator without the first post-pulse volume showed an elevation before the pulse that the tested post-pulse simulations did not reproduce, the onset of the response is not interpreted at the resolution of single volumes. The response persisted with and without motion covariates (*z* = 3.9 and 3.6), and the tested motion summaries showed no significant association with the schedule in the primary window.

A phase-alignment difference in the primary window (*z* = −3.8) was already present before the pulse and was not detected with the history-only estimator or without the first post-pulse volume; this estimator sensitivity makes an artefact contribution from that volume a plausible explanation, and phase-alignment and dispersion responses are not interpreted.

#### Scale-resolved response

The pulse-locked response was also computed for the log amplitude of each scale and the phase agreement of each pair of scales (Figure 7F; Supplementary Table S22); recomputed in this way, tilt reproduced the primary response (*z* = 4.1, and 4.5 without the first post-pulse volume). Individual scale-amplitude tests did not detect a response: fine-scale amplitude rose by 0.0083 (*z* = 1.6, *p* = 0.12), middle-scale amplitude by 0.0061 (*z* = 1.0) and broad-scale amplitude fell by 0.0039 (*z* = −0.8); without the first post-pulse volume, the fine- and middle-scale increases were larger (0.0151 and 0.0127) and the broad-scale change vanished (−0.0004). Because tilt is a log-ratio, amplitude fluctuations shared by all scales of a parcel cancel in it but add variance to each scale’s log amplitude, consistent with tilt detecting a change that the individual scale-amplitude tests did not. The scale profile differed from that of the acquisition contrast: the pulse-locked tilt increase leaned toward higher amplitude at finer scales, without a broad-scale decrease, whereas the part of the rest–stimulation difference that was robust to tSNR adjustment was a broad-scale decrease. A decrease in broad–fine phase agreement (*q* = 0.041) was not detected without the first post-pulse volume and is not interpreted.

#### Lag-weighted FIR magnitude comparison (exploratory)

In the primary window, the pulse-locked tilt response was 16% (95% interval 9–30%) of the unadjusted rest–stimulation tilt difference. Weighting the excess FIR coefficient at each lag by the fraction of frames that carry that lag gave a larger ratio; this is a descriptive scaling of the FIR response, not an estimate of the contribution of the pulses to the mean of a run, and it was not associated with the rest–stimulation difference across participants (Supplementary Section S2.6.4 and Table S23). The estimated magnitude was therefore comparable to part of the acquisition contrast.

### 3.7. Target specificity and clinical-group comparisons

The pulse-locked response was present across the cortex. We examined whether the response or the state of the stimulation runs could be assigned to the stimulated target. Specificity of the tilt response to the stimulated target was not established (Figure 8). Near-minus-far responses for a participant’s own target did not differ detectably from those for their other targets (target swap, *p* = 0.18), and when all targets were modelled jointly the responses did not differ among targets (*p* ≥ 0.13 for every coordinate; Supplementary Table S24). A nominally larger tilt response in a target’s neighbourhood when that target was stimulated (*p* = 0.010) did not survive correction (*q* = 0.12) and was not detected without the first post-pulse volume (*p* = 0.98; Supplementary Figure S14), so a local contribution from that volume is a plausible explanation. No individual parcel showed a significant local excess (per-target responses in Supplementary Table S26).

**Figure 8:**
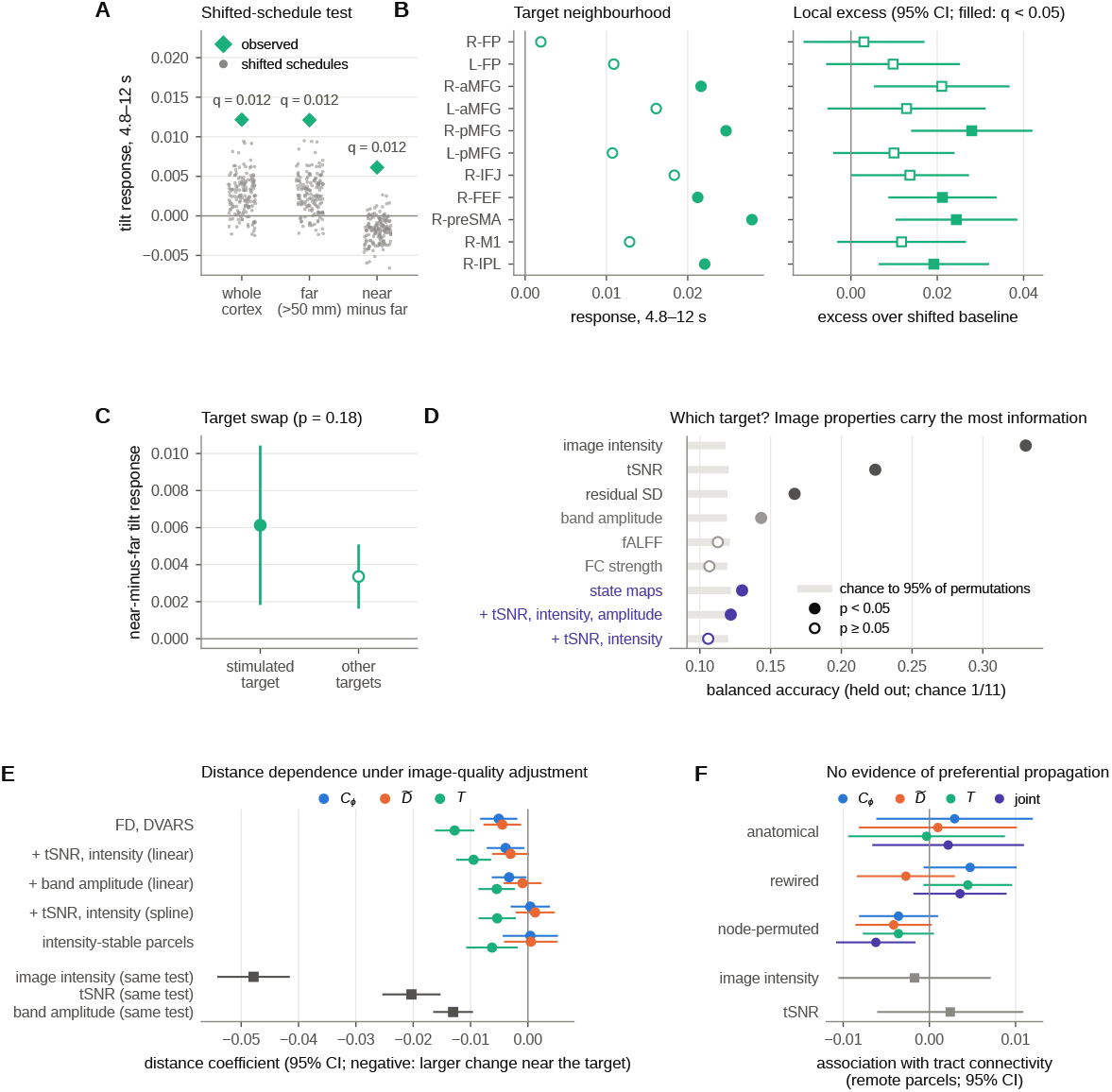
Target specificity of the pulse-locked response and of the state. (A) Tilt response in the primary window in the whole cortex, in parcels more than 50 mm from the target and for the target neighbourhood minus far parcels, against the 146 shifted schedules; *q* within the nine primary tests. (B) For each target: tilt response in the target neighbourhood (filled, *q <* 0.05 against the shifted schedules) and its excess over each run’s shifted baseline (95% CI; filled, *q <* 0.05). (C) Near-minus-far tilt response for each participant’s stimulated target and for their other targets (95% CIs). (D) Held-out identification of the stimulated target from image properties, conventional measures and state profiles (balanced accuracy; bars span chance to the 95th percentile of label permutations; filled, *p <* 0.05). (E) Distance coefficient of the target-specific change (participant-mean rank association between change magnitude and distance; negative, larger change near the target; 95% CIs) under increasing adjustment for image properties, and for image intensity, tSNR and band amplitude analysed identically. (F) Association between target-specific change in remote parcels and their tract connectivity to the target, for anatomical, rewired and node-permuted connectivity, with image controls (95% CIs).

The state of the stimulation runs also differed between targets within participants (whole-cortex *F*_10,144_ = 2.5–5.1, *q* ≤ 0.010; Supplementary Table S27), but these differences carried the imprint of the coil position, for which the covariates adjust only linearly. Across participants, target identity was decoded from state profiles only slightly above chance (13.0%; chance 9.1%) and less well than from image intensity alone (33.0%), and the distance dependence of target-specific tilt changes became smaller with increasing adjustment for image properties (Figure 8D–E; Supplementary Section S2.7.2 and Figures S15 and S17).

No differences between the clinical groups were detected. Across all tests of symptoms, trauma exposure and their interaction, the smallest study-wide *q* was 0.27, and cross-validated classification of the groups from the state did not exceed chance (area under the curve 0.36–0.45; Supplementary Table S28).

## 4. Discussion

Regional multiscale BOLD organization contains complementary phase and amplitude information. The representation introduced here divides each region’s signal into broad, middle and fine components of the structural connectome and separates how closely their phases are aligned, how unevenly their amplitude is distributed and whether it is weighted toward fine or broad scales, and it compares conditions through the location, distribution, spread and movement of each region’s trajectory. Applied to concurrent TMS–fMRI, the coordinates carried individual information; phase alignment and tilt differed between acquisitions in their typical levels, reflecting a shift in relative amplitude toward fine scales and reduced phase agreement between the two ends of the spectrum, and phase-alignment and joint-state distributions differed also after removal of run-wise location. Within stimulation runs, the balance between scales, measured by tilt, showed a significant pulse-locked response that the individual scale-amplitude tests did not detect.

### 4.1. Regional multiscale organization and individual information

Connectome harmonics describe which whole-brain patterns are expressed at a given moment (Atasoy et al., 2016, 2017; Pang et al., 2023; Rué-Queralt et al., 2021), and regional structure–function measures such as the structural decoupling index describe how strongly a region’s signal is tied to structure, a property that varies across the cortex and between individuals, carries task and individual information and fluctuates over time (Preti and Van De Ville, 2019; Vázquez-Rodríguez et al., 2019; Suárez et al., 2020; Gu et al., 2021; Griffa et al., 2022; Liu et al., 2022; Luppi et al., 2023; Facca et al., 2024). The present representation separates, within a regional description, three properties that a single summary combines: the phase relationship among the scale components, the imbalance of their amplitudes and the balance between fine and broad scales. It also treats each region’s trajectory as the object of comparison, so that a change in typical configuration can be distinguished from a change in the states visited. Unlike approaches that assign each frame to one of a few recurring whole-brain patterns (Cabral et al., 2017) or describe whole-brain activity as a low-dimensional dynamical system (Breakspear, 2017), the state is continuous, defined separately for every region and referenced to anatomy.

The coordinates describe relationships among reconstructed spatial-scale components and provide a basis for investigating their physiological significance. Further analyses and independent validation are needed to determine how these measures relate to neural synchrony, excitability, complexity, or integration. Cross-scale phase alignment is conceptually analogous to the cross-frequency coupling that links neural rhythms (Canolty and Knight, 2010), although its components share one temporal frequency band and differ in spatial scale: it asks whether components at different spatial scales of the network rise and fall together. The coordinates differed in their empirical properties: phase alignment was the most individual, tilt carried most of the acquisition difference and its dependence on the anatomy of the connectome, and dispersion was the most sensitive to signal quality. State maps identified individuals across days, receive coils and repetition times, in line with the dominance of stable individual factors in functional organization (Finn et al., 2015; Amico and Goñi, 2018; Gratton et al., 2018), and acquisition differences were themselves individual. These results show that the representation is useful, not that it is superior to simpler measures: band amplitude and the decoupling index were as individual, and several conventional measures also differed between acquisitions. What the representation adds is the decomposition of such differences into interpretable components.

### 4.2. Acquisition-related differences in multiscale state organization

The centroid describes the typical location of a region’s state, whereas the distribution describes the states occupied over the run, regardless of their average. The centroid differed in nearly every parcel, and the coordinates differed in kind. Tilt differences were predominantly associated with location: typical relative amplitude shifted toward fine scales while its fluctuations changed little. Phase-alignment and joint-state distributions retained differences after run-wise centring, and the joint-state difference persisted after each coordinate’s spread had been removed. These tests do not isolate dependence between coordinates from the shape of the individual coordinate distributions, and the larger shape differences in parcels with low tSNR indicate that signal quality may contribute. No corrected whole-cortex differences in spread or movement were detected; because neural response variability, BOLD variance and spread in this nonlinear state space are different quantities, this is not a test of the reduction of variability by evoked activity (Churchland et al., 2010; Ito et al., 2020).

The scale-resolved analyses describe the scale-specific contributions to the coordinate differences: the tilt difference reflected a shift in relative amplitude toward the fine end of the connectome spectrum, consisting of a broad-scale decrease and a fine-scale increase, and the lower phase alignment a loss of phase agreement between these two ends, while the middle scale changed little. The fine-scale increase was not detected with adjustment for tSNR, as expected because spatially unstructured noise projects mostly onto the fine scale, whereas the broad-scale decrease remained, so the broad-scale part is the more robust component. The tilt contrast exceeded those obtained on the tested null graphs, in line with the view that slow BOLD fluctuations follow the smooth eigenmodes of anatomical connectivity (Atasoy et al., 2016; Pang et al., 2023), whereas the phase-alignment difference was as large on null graphs and was reproduced by covariance-preserving surrogates; it is better described as a difference in how the BOLD signal covaries across scales. Because a measure can be individual or differ between conditions simply because the spatial filters are smooth, comparison with null graphs is needed to show whether the anatomical arrangement contributes. All networks shared the tilt difference, whereas phase alignment differed between networks, which establishes regional heterogeneity without assigning a functional role to any network.

### 4.3. Pulse-locked changes in relative amplitude

The pulse-locked analysis provides evidence at a different level. Within stimulation runs, coil, session and acquisition settings remain fixed, allowing the state to be examined relative to the scheduled pulse times. Tilt exhibited a significant pulse-locked response 4.8–12 s after the pulses, present in four atlases, far from the target and in nearly every network, robust to motion covariates and to removal of the first post-pulse volume, and assessed with a test whose false-positive rate in null data was close to nominal. Individual scale-amplitude tests did not detect a response. Because tilt is a log-ratio, amplitude fluctuations shared by all scales of a region cancel in it, and this pattern illustrates the value of examining relationships between components rather than the components alone.

The response is aligned to the pulses, but its source is not identified. Each pulse is accompanied by a click and a scalp sensation, and sensory and arousal responses are locked to the schedule, as are the widespread network effects of stimulation (Bestmann et al., 2008; Siebner et al., 2009). In TMS–EEG, sensory contributions to pulse-evoked potentials are difficult to separate from direct cortical responses (Conde et al., 2019), and widespread responses have been attributed to recurrent large-scale network dynamics (Momi et al., 2023). Large-scale concurrent TMS–fMRI has also linked the discomfort caused by pulses to widespread brain responses (Li et al., 2026). A response across the cortex is compatible with such shared components. Target specificity was not established, and an apparent own-target enhancement depended on the first post-pulse volume, as did the pulse-locked phase-alignment difference, for which an artefact from that volume, spread in time by zero-phase filtering (Weiskopf et al., 2009; Bungert et al., 2012), is a plausible explanation. Own-target contrasts in concurrent TMS–fMRI should therefore be checked against estimators that exclude that volume. The two contrasts also differed in scale profile: the point estimates of the pulse-locked response leaned toward higher amplitude at finer scales without a broad-scale decrease, whereas the robust part of the acquisition contrast was a broad-scale decrease. In an exploratory lag-weighted FIR magnitude comparison, the tilt response was comparable to part of the acquisition contrast, but the comparison is descriptive, the two quantities were not associated across participants and the different scale profiles caution against reading the pulse-locked response as a smaller version of the same change.

### 4.4. Influence of acquisition and preprocessing on state measures

Interpretation depends on the outcome. The phase-alignment and tilt contrasts varied little across resting samplings, analysis settings and atlases, and were present without adjustment and in participants whose motion measures changed least. Spread, step length, persistence and fALFF depended strongly on the sampling of the resting runs, dispersion could not be separated from the lower tSNR of the stimulation coil, and in scanner units the gain profile of the receive coil reversed the phase-alignment difference. The dependence of the phase-alignment and tilt differences on tissue-signal regression is a substantive boundary on physiological interpretation: stimulation acquisitions carried a larger, spatially broad component shared with non-grey-matter tissue, which may reflect the coil, physiological fluctuations or both (Triantafyllou et al., 2005; Weiskopf et al., 2009), and whether such components are nuisance or carry neural information is itself debated (Liu et al., 2017; Murphy and Fox, 2017).

These observations have practical implications for regional measures derived from spatially filtered signals. When the filters mix parcels, scaling each parcel before filtering prevents a spatial gain profile from altering the balance of scales. Measures that depend on the sampling interval or observation duration are best compared at matched sampling, distributions with and without location, and effects on the anatomical graph against null graphs. Event-locked nulls should be validated on data without events, and local effects checked against the volumes affected by the event itself.

### 4.5. Limitations and future directions

Without a sham or coil-in-place baseline, the acquisition contrast cannot separate stimulation from receive coil, session and the sensory events of stimulation, and the pulse-locked response cannot separate direct cortical effects from sensory and arousal contributions. The timing of the response is uncertain at the resolution of single volumes: pulse timing came from the protocol schedule, the primary estimator is zero-phase and the history-only estimator gave weaker evidence. Without distortion correction, the localization of target neighbourhoods and of orbitofrontal and inferior temporal parcels is imprecise. The primary contrasts are adjusted to zero change in FD and DVARS, near which few participants lie, although estimates that need no extrapolation had the same direction. The structural reference is a population-average tractography atlas, the decomposition depends on the parcellation, and the state summarizes the scale amplitudes compactly rather than completely. No differences between clinical groups were detected, and all results come from one dataset.

These questions point to direct tests. A coil-in-place or sham baseline, ideally with a dedicated receive array (Navarro de Lara et al., 2015), would separate stimulation from acquisition; recorded pulse times, distortion-corrected images and individual electric-field models (Thielscher et al., 2015; Opitz et al., 2016) would sharpen the event and target analyses. Because the state is defined at every eligible frame, it could also test whether responses to stimulation depend on the ongoing regional state (Silvanto et al., 2008). Conditions in which the multiscale organization of brain activity is thought to change, such as anaesthesia and altered states of consciousness (Luppi et al., 2023; Milinkovic et al., 2026), are natural further applications (Betzel and Bassett, 2017).

### 4.6. Conclusion

The proposed framework makes regional multiscale BOLD organization measurable in an interpretable way: its coordinates separate the phase alignment of a region’s broad, middle and fine structural-scale components from the imbalance and the fine-to-broad balance of their amplitudes, and its trajectory summaries separate typical configuration from distributional and temporal properties. The application to concurrent TMS–fMRI demonstrates complementary information in phase and relative amplitude: the acquisitions differed mainly at the two ends of the connectome spectrum, and the balance between scales showed a pulse-locked response, whereas individual scale-amplitude tests did not detect a response. The acquisition analysis establishes differences in regional configuration and in state distributions; the event analysis establishes a pulse-locked tilt response; and the controls identify where the anatomical organization of the connectome contributes and where measurement conditions influence interpretation. Relationships between structural-scale components thus reveal regional information that is not fully described by their individual amplitudes or average configurations.

## Data and code availability

The source data are available from OpenNeuro (ds005498, version 2.0.0; Glick et al., 2025). The analysis code,scripts, result tables and a configuration template are available at https://doi.org/10.5281/zenodo.23840803

## CRediT authorship contribution statement

**Dilanjan Diyabalanage:** [Conceptualization, Methodology, Software, Formal analysis, Visualization, Writing – original draft]. **Steven Li:** Conceptualization, Methodology. **Giovanni Pellegrino:** Conceptualization, Methodology, Writing – review & editing. **Andrea Soddu:** [Conceptualization, Supervision, Writing – review & editing, Funding acquisition].

## Declaration of generative AI and AI-assisted technologies in the manuscript preparation process

During the preparation of this work the authors used Claude (Anthropic), through Claude Code, and Codex (OpenAI) to assist with writing and refactoring analysis code, running and monitoring the analysis pipeline, generating figures and tables, checking references, and drafting and editing the text. After using these tools, the authors reviewed and edited the content as needed and take full responsibility for the content of the publication.

## Ethics statement

This study constitutes a secondary analysis of publicly available, fully de-identified neuroimaging data obtained from the OpenNeuro repository under accession number ds005498. Under the Canadian Tri-Council Policy Statement: Ethical Conduct for Research Involving Humans (TCPS 2), research involving the secondary use of anonymous information does not require institutional review board review, provided there is no expectation of privacy and no potential for re-identification. Consequently, this study was exempt from formal review by the Western University Research Ethics Board (REB). In the original data collection, ethical approval was obtained by the primary investigators from their respective institutional ethics committees, and all participants provided written informed consent. All structural neuroimaging data were defaced prior to public release to maintain participant anonymity.

## Acknowledgements

We thank the authors of the ds005498 dataset for making their data openly available. We acknowledge Compute Canada and the Digital Research Alliance of Canada for providing computing resources.

