## Supplementary for "A multiscale state space for regional BOLD activity on the structural connectome: application to concurrent TMS–fMRI"


#### Contents



- **S1 Supplementary methods** — **2**
  - S1.1 Participants and targets — 2
  - S1.2 Tissue masks and signals — 3
  - S1.3 Percent-signal-change denominators and outlier volumes — 3
  - S1.4 Temporal sampling and observation duration — 4
  - S1.5 Spatial scales, temporal filtering and synthetic validation — 4
  - S1.6 Distribution tests — 5
  - S1.7 Pulse-locked responses: null distribution, validation and timing — 6
  - S1.8 Target classification and repeated-measures target models — 7
  - S1.9 Correction families — 8
- **S2 Supplementary results** — **10**
  - S2.1 Properties of the coordinates — 10
  - S2.2 Individual information — 11
  - S2.3 State location and distribution — 11
  - S2.4 Scale-resolved and network differences — 16
  - S2.5 Anatomical controls and measurement sensitivity analyses — 18
    - S2.5.1 Signal scaling — 18
    - S2.5.2 Analysis settings and atlases — 18
    - S2.5.3 Temporal sampling and observation duration — 21
    - S2.5.4 Tissue signals — 26
  - S2.6 Pulse-locked responses — 26
    - S2.6.1 Properties, verification and calibration of the shift test — 26
    - S2.6.2 Timing and motion — 29
    - S2.6.3 Scale-resolved pulse-locked responses — 30
    - S2.6.4 Lag-weighted FIR magnitude comparison — 31
  - S2.7 Target specificity and clinical groups — 32
    - S2.7.1 Pulse-locked responses by target — 32
    - S2.7.2 Whole-run state by target — 35
    - S2.7.3 Clinical groups — 49



Section S1 supplements the Methods in the order of the main text. Section S2 follows the main Results: Sections S2.1–S2.7 correspond to main Sections 3.1–3.7 and give, for each, the complete statistics, tables and figures.

### S1 Supplementary methods

#### S1.1 Participants and targets

The rest–stimulation analyses used 145 participants (45 NTHC, 28 TEHC, 42 NTS, 30 TIS) with 146 resting and 1,319 stimulation runs. Twenty-one runs of the public release duplicate earlier runs of the same participant (a complete stimulation session of two participants and one resting run each of two participants; parcel-map correlations above 0.99, three of them byte-identical image files); the earlier copy was kept. The analyses within stimulation runs used all 146 participants with stimulation runs (1,329 runs). Targets, their coordinates and the numbers of runs and participants are listed in Table S1 and shown in Figure S1.

**Table S1:** Stimulation targets, MNI coordinates (mm), stimulation runs and participants per target in the rest–stimulation sample. Repeated runs were averaged within participant and target.

| Target | $x$ | $y$ | $z$ | Runs | Participants |
| --- | ---: | ---: | ---: | ---: | ---: |
| R-FP | 24 | 60 | −2 | 112 | 112 |
| L-FP | −24 | 60 | −2 | 105 | 105 |
| R-aMFG | 30 | 50 | 26 | 127 | 127 |
| L-aMFG | −32 | 42 | 34 | 126 | 125 |
| R-pMFG | 46 | 26 | 38 | 128 | 126 |
| L-pMFG | −38 | 22 | 48 | 128 | 127 |
| R-IFJ | 50 | 10 | 28 | 125 | 125 |
| R-FEF | 34 | 6 | 62 | 130 | 129 |
| R-preSMA | 6 | 2 | 70 | 111 | 111 |
| R-M1 | 40 | −18 | 64 | 128 | 128 |
| R-IPL | 48 | −54 | 46 | 99 | 99 |

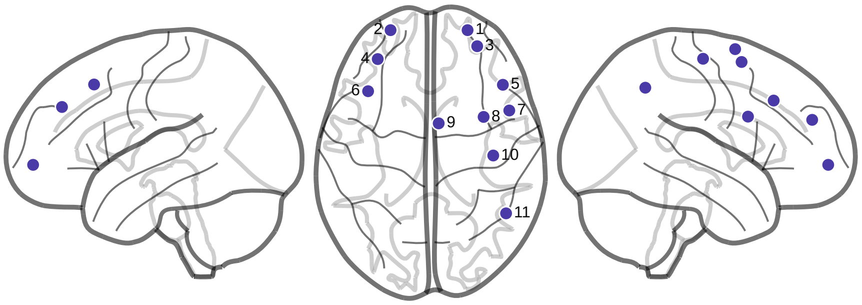


| # | target | x | y | z (mm) |
| ---: | --- | ---: | ---: | ---: |
| 1 | R-FP | 24 | 60 | −2 |
| 2 | L-FP | −24 | 60 | −2 |
| 3 | R-aMFG | 30 | 50 | 26 |
| 4 | L-aMFG | −32 | 42 | 34 |
| 5 | R-pMFG | 46 | 26 | 38 |
| 6 | L-pMFG | −38 | 22 | 48 |
| 7 | R-IFJ | 50 | 10 | 28 |
| 8 | R-FEF | 34 | 6 | 62 |
| 9 | R-preSMA | 6 | 2 | 70 |
| 10 | R-M1 | 40 | −18 | 64 |
| 11 | R-IPL | 48 | −54 | 46 |

**Figure S1:** Stimulation target coordinates on glass-brain projections (left sagittal, axial, right sagittal), numbered in the axial view as in the table at right. Coordinates are anatomical references for coil placement, not estimates of the induced electric field. R/L, right/left; FP, frontal pole; aMFG and pMFG, anterior and posterior middle frontal gyrus; IFJ, inferior frontal junction; FEF, frontal eye field; preSMA, pre-supplementary motor area; M1, primary motor cortex; IPL, inferior parietal lobule.

#### S1.2 Tissue masks and signals

FastSurfer (Henschel et al., 2020) was run on each participant's preprocessed T1-weighted image with the segmentation model distributed in the DeepPrep 25.1.1 container (Ren et al., 2025) (three view-specific networks, then reduction to the anatomical segmentation with white-matter correction), in the same way for all 147 participants with a T1-weighted image. DeepPrep's composite transform from T1-weighted to MNI152NLin6Asym space was read as a displacement field on the 2-mm MNI grid; for each MNI voxel, the native position was obtained from the field and the native label was taken by nearest-neighbour lookup. The transform reproduced DeepPrep's own MNI-space T1-weighted image with $r = 1.000$ in every participant. White matter comprised cerebral white-matter labels eroded by two voxels (six-connectivity) in native space, restricted to voxels with DeepPrep's white-matter probability at least 0.9 and to valid BOLD voxels. Cerebrospinal fluid comprised the lateral ventricles eroded by one voxel, restricted in the same way with the cerebrospinal-fluid probability; the third and fourth ventricles and extra-ventricular cerebrospinal fluid were not used because they are small and exposed to partial-volume effects. Predefined checks required at least 5,000 white-matter and 50 cerebrospinal-fluid voxels, mean T1 intensity in white matter above 1.2 times and in cerebrospinal fluid below 0.6 times the brain mean, and a visual check of every participant's masks; a sequence of fallback rules (less erosion, then a lower probability threshold, then a group ventricle mask) was defined for failures but never needed. Across participants, the masks contained a median of 29,270 white-matter voxels (range 22,321–37,081) and 830 cerebrospinal-fluid voxels (331–1,986), with mean tissue probabilities of 0.998 and 0.990. The mean signal in each mask was the unweighted mean BOLD time series. Anatomical CompCor used the first five principal components within each mask after a discrete-cosine high-pass filter (128 s) built with the repetition time of each run (Behzadi et al., 2007; Muschelli et al., 2014).

#### S1.3 Percent-signal-change denominators and outlier volumes

Each parcel residual was divided by the temporal mean of the preprocessed parcel signal over the frames entering the nuisance regression. The denominators were positive in every run. Across 1,465 runs and 293,000 parcel-runs (Schaefer-200), 14 parcel-runs in 10 runs had a mean below 10% of the median parcel mean of their run, a pattern consistent with incomplete coverage at the edge of the acquired field of view; 8 of these runs targeted the right inferior parietal lobule. In one stimulation run, one parcel lay almost entirely outside the field of view (mean below 0.001% of the run median), which strongly inflated its scaled residual. Outlier volumes were modelled by their own regressors and therefore have zero residual; they remained within the continuous segments and could be eligible after filtering. Table S2 gives the whole-cortex effects with that run excluded and with outlier volumes, alone or with their neighbours, excluded from the state summaries.

**Table S2:** Whole-cortex rest–stimulation effects of the three coordinates (FD/DVARS-adjusted $d_{\text{adj}}$) with outlier volumes excluded from the state summaries, and without the stimulation run in which one parcel had a near-zero mean signal.

| Analysis | $C_\phi$ | $\widetilde{D}$ | $T$ |
| --- | ---: | ---: | ---: |
| All runs and frames (primary) | −0.47 | +0.42 | +0.61 |
| Outlier volumes excluded from the state summaries | −0.48 | +0.42 | +0.63 |
| Outlier volumes and their neighbours excluded | −0.48 | +0.43 | +0.64 |
| Run with a near-zero parcel mean excluded | −0.45 | +0.42 | +0.61 |

#### S1.4 Temporal sampling and observation duration

Resting runs were acquired at a repetition time of 2.0 s for 480 s, and stimulation runs at 2.4 s for 400.8 s. Any measure that depends on the variance of a signal, its spectral content or the interval between frames can differ between the acquisitions for these reasons alone. The primary analysis resampled each resting residual to 2.4 s and kept its central 400.8 s, so that both acquisitions entered the comparison with the same nominal sampling. To make the consequences of this choice transparent, every rest–stimulation outcome was recomputed with the resting runs under six samplings, keeping the participants (145), the nuisance model, the tissue signals, the graph, the eligibility rule and the statistical models unchanged: native sampling (2.0 s, 480 s); repetition time matched only (2.4 s, full run); duration matched only (2.0 s, central 400 s); and matched sampling with the central (primary), first or last 400.8 s of the resampled run. The three matched windows overlap by about 360 s and are not independent samples; they show whether the conclusions depend on the choice of segment. Stimulation runs were analysed at their native sampling throughout, including in all analyses within stimulation runs. Spread was computed with the coordinate scaling of the primary analysis held fixed and, separately, with the pooled within-run standard deviations re-estimated for each sampling; because stimulation runs make up 90% of the pool, the re-estimated factors differed from the primary ones by less than 0.3%, and the two versions gave identical spread contrasts to three decimals. Correction families within each sampling and model mirrored the primary analysis: the three coordinate means and log spread; step length and persistence; and the four conventional measures. Step length and persistence are defined per frame, so values computed from 2.0-s and 2.4-s frames are not comparable; they are shown for completeness. Table S3 lists the eligible frames that entered each analysis.

**Table S3:** Eligible frames per run after exclusions (parcel mean of frames eligible for all three coordinates): median [interquartile range], minimum, median eligible duration and median fraction of the frames of the analysed segment.

| Resting sampling | Runs | TR (s) | Frames | Eligible frames | Minimum | Duration (s) | Fraction (%) |
| --- | ---: | ---: | ---: | ---: | ---: | ---: | ---: |
| native (2.0 s, 480 s) | 146 | 2.0 | 240 | 222.6 [221.8, 222.8] | 201.5 | 445 | 92.8 |
| TR only (2.4 s, 480 s) | 146 | 2.4 | 200 | 185.6 [185.4, 185.7] | 168.5 | 445 | 92.8 |
| duration only (2.0 s, 400 s) | 146 | 2.0 | 200 | 185.5 [185.3, 185.7] | 155.9 | 371 | 92.8 |
| matched, first 400.8 s | 146 | 2.4 | 167 | 152.6 [152.5, 152.8] | 131.9 | 366 | 91.4 |
| matched, central (primary) | 146 | 2.4 | 167 | 152.7 [152.5, 152.8] | 127.5 | 366 | 91.4 |
| matched, last 400.8 s | 146 | 2.4 | 167 | 152.6 [152.5, 152.7] | 125.1 | 366 | 91.4 |
| stimulation (native, all variants) | 1319 | 2.4 | 167 | 152.6 [152.5, 152.7] | 123.5 | 366 | 91.4 |

#### S1.5 Spatial scales, temporal filtering and synthetic validation

Each streamline endpoint was assigned the label of the nearest voxel of the parcellation in the 1-mm template space of the tractography atlas; streamlines with an endpoint outside the parcellation or with both endpoints in the same parcel were rejected. Figure S2 shows the graph spectra and scale weights in the four atlases. The temporal band-pass filter was designed with SciPy's `butter` ($N = 2$, band-pass, second-order sections; a fourth-order band-pass filter) and applied forward and backward with `sosfiltfilt` without additional padding, which gives zero phase; the analytic signal was computed with the FFT-based Hilbert transform (`scipy.signal.hilbert`), and the extensions were then removed. The decomposition was verified numerically: the graphs are symmetric, the weights sum to one at every eigenvalue, the scale components reconstruct the residual to within $10^{-8}$, the centred log-ratios are invariant to a common gain, and $|T| \leq \sqrt{K}\,\widetilde{D}$ holds at every eligible frame. The complete pipeline was applied to synthetic signals with three components whose relative amplitudes followed known trajectories (eight scenarios, including near-zero amplitudes and abrupt transitions) and whose phase offsets were fixed or drifting, sampled at 0.5–3.0 s with three noise levels (Figure S3).

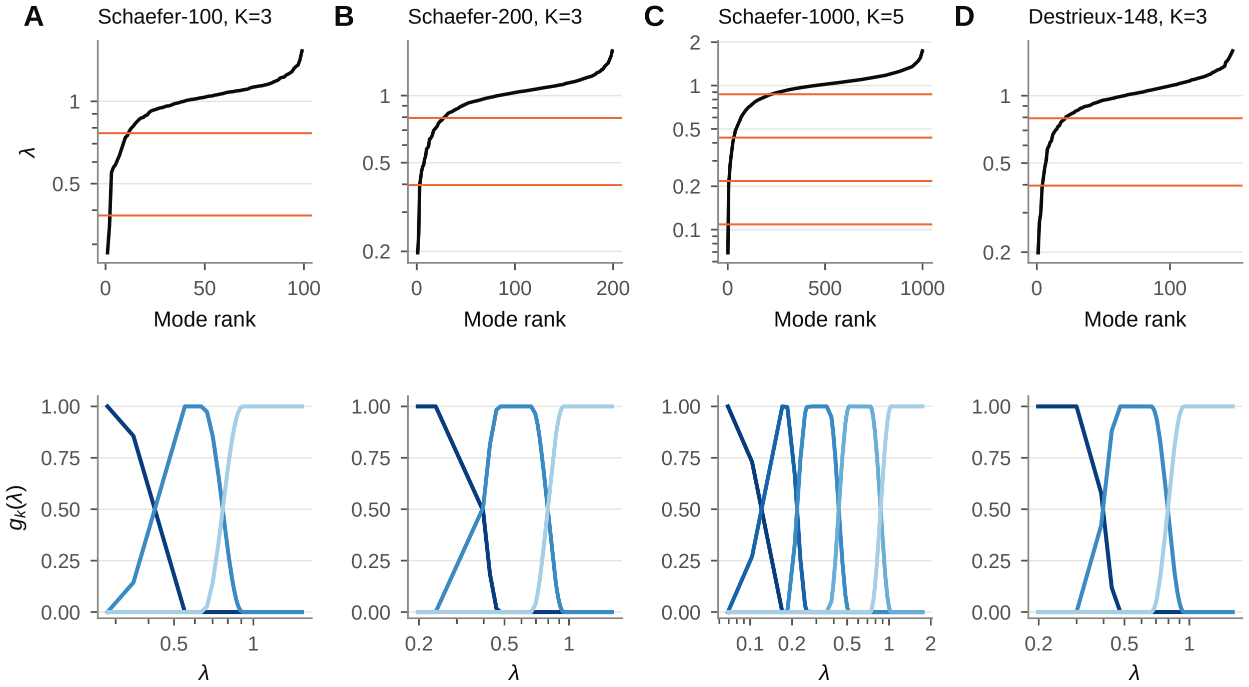



**Figure S2:** Structural spectra and spatial-scale weights in each atlas. Top: positive eigenvalues of the normalized Laplacian of the structural graph (log scale) with the transition centres (orange). Bottom: raised-cosine weights from broad (dark) to fine (light), which sum to one at every eigenvalue. Schaefer-1000 uses five scales and the other atlases three.

#### S1.6 Distribution tests

For each parcel and coordinate (and for the joint state), the distribution of states in the two conditions was compared with a kernel two-sample statistic. The kernel was the average of three Gaussian kernels with bandwidths of 0.5, 1 and 2 times a reference bandwidth, and dissimilarities were computed only between distinct participants, so that a participant's own pair did not contribute. The statistic is the excess of the mean between-condition dissimilarity over the mean within-condition dissimilarity (Gretton et al., 2012), and the relative excess divides it by the within-condition dissimilarity. At the participant level, each participant contributed one summary per condition; at the frame level, each participant's frame distribution was represented by its mean embedding in random Fourier features of the kernel (1,024 features per bandwidth) (Rahimi and Recht, 2007) before the same comparison. Changes in framewise displacement and DVARS entered as covariates, and $p$ values came from a restricted wild bootstrap with 99,999 replicates (MacKinnon and White, 1985; Davidson and Flachaire, 2008), so that the smallest attainable $p$ is $10^{-5}$. Confidence intervals of the relative excess came from a participant bootstrap.

**Distribution tests with location removed.** The frame-level test was repeated in three forms, all with 512 random features per bandwidth: frames standardized by the common reference scale as in the primary analysis (a check that reproduces the primary result with fewer features); each

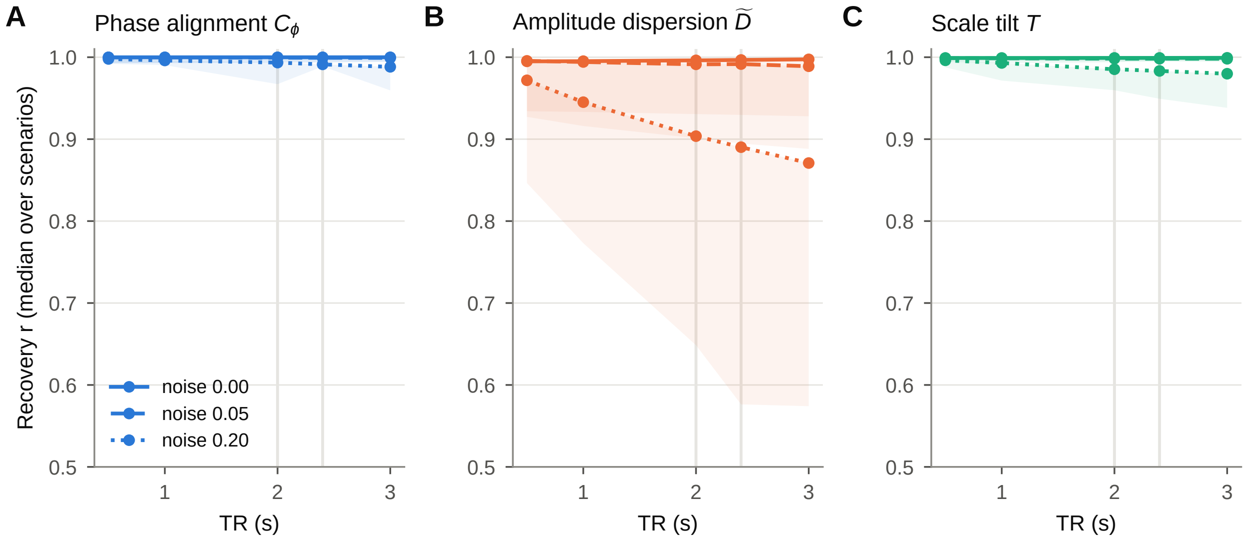


**Figure S3:** Recovery of the three coordinates through the complete pipeline (reflection, 0.02–0.08-Hz zero-phase filtering, analytic signal and eligibility rule) for synthetic signals with known trajectories. Lines: median correlation between estimate and truth over eight scenarios at three noise levels; shading extends to the worst scenario. Vertical lines mark the acquisition repetition times (2.0 and 2.4 s). Phase alignment and tilt are recovered with $r > 0.97$ throughout; dispersion degrades under heavy noise.

run's frames centred on that run's own mean (for the joint state, the centroid of the joint eligible frames), with the common scale; and centred and divided by the run's own standard deviation of each coordinate. The last form removes the location and the spread of every coordinate, leaving differences in the form of the marginal distributions and in the dependence between coordinates. A participant's stimulation embedding averages runs at several targets with equal weight per target, whereas the resting embedding comes from one run; after centring, a mixture of runs with different spreads has heavier tails than any single run. Each form was therefore also computed with one stimulation run per participant, drawn at random with a fixed seed (two draws for the centred form and one for the centred and scaled form). Parcel tests were BH-corrected across the 800 parcel and outcome tests of each form, and the eight global tests of the two location-controlled forms (all runs) formed one family (F18).

##### S1.7 Pulse-locked responses: null distribution, validation and timing

All stimulation runs share one schedule of 68 pulses. The first post-pulse volume of each pulse was the first volume whose acquisition began after the scheduled onset; onsets fall 0.2 s before the start of a volume, within the 0.3-s acquisition gap. The common-shift null shifted the schedule circularly by the same number of frames in every run. Shifts of fewer than eleven frames (26.4 s, one FIR span) in circular distance were excluded, leaving 146 shifts; shifted pulses can still fall within the response windows of other original pulses (Section S2.6.1); for the timing model, which extends to four lags before the pulse, the minimum shift was fifteen frames. The same shifts served as the baseline of the local-excess tests, the network responses, the cross-atlas responses and the motion responses.

The validation data were the 146 resting runs at matched sampling (167 frames at 2.4 s, the same length as stimulation runs). For each run, the component shared by all runs at each frame (the across-run mean residual of each parcel, aligned to scan start) was removed, the remainder was phase-randomized within each continuous segment with one random phase vector shared by all parcels, which preserves each parcel's spectrum and the covariance between parcels (Prichard and Theiler, 1994), and the shared component was added back. The coordinates were then computed with the primary graph, and the FIR model of the main analysis, with each run's framewise displacement and DVARS carried to the matched frames, was fitted for the true schedule and all shifts. A dataset was a false positive when the group-level test at the true placement gave $p < 0.05$. The tolerance set before the analysis required, for each coordinate, a 95% binomial interval that includes 5% with an upper bound not above 7%. Phase alignment met this tolerance (3.6%, 2.1–5.6%). For tilt, the rate was 5.2% (3.4–7.5%): the interval included 5%, but its upper bound narrowly exceeded 7%. Dispersion was conservative (no false positives; 0–0.7%) (Table S20). The detection rate for an added response of the observed size and time course applies to that response and to this null model only.

For the timing analysis, the coordinate series were recomputed with three estimators: the primary zero-phase analytic signal; a history-only analytic signal, in which the value at each frame was the last sample of the analytic signal computed, with the primary reflection, filter and Hilbert transform, from the frames up to and including that frame (the first frame of each segment has no estimate); this estimator was applied to residuals from the whole-run nuisance regression and used the whole-run eligibility rule; and the zero-phase estimator after the first post-pulse volume had been replaced by linear interpolation in every scale component and excluded from the fit. The simulation added to every matched resting run the sum over pulses of a canonical double-gamma haemodynamic response (Friston et al., 1998) (peak 6 s, undershoot 16 s, ratio 1/6, zero before onset, evaluated at frame start times, peak normalized), multiplied by a spatial pattern and by a quarter of each parcel's residual standard deviation. The patterns were uniform (loading on the broad scale), a fixed random map (all scales) and that map's fine-scale component (raising tilt). For each run and estimator, the FIR coefficients with and without the injection were subtracted, and the differences were averaged within and then across participants.

#### S1.8 Target classification and repeated-measures target models

**Target classification.** Whether the stimulated target could be identified from seven-network state profiles was tested by participant-held-out classification with L2-regularized multinomial logistic regression (class-balanced weights). Participants were split once, stratified by group, into 107 training and 27 test participants (chance 1/11). Within the training set, the regularization strength was chosen from four values by five-fold cross-validation over participants, and the regression on image-quality covariates and the standardization were estimated on training data only and then applied to the test data. Significance came from 199 permutations of target labels within participant and session.

All models had participant fixed effects, the run's mean framewise displacement and DVARS (standardized across runs) as covariates, and cluster-robust standard errors with participants as clusters. Target differences were tested by a Wald $F$ test of the ten target coefficients (the first target as reference).

**Whole-run state.** For each stimulation run (1,319 runs of 145 participants), the outcome was the state centroid of each parcel and coordinate, or its whole-cortex or network mean. A second model added the parcel's (or the mean) log tSNR and relative image intensity of the run. Parcel tests were BH-corrected across the 600 parcel and coordinate tests of each model; the 48 whole-cortex and network tests formed family F19.

**Pulse-locked responses.** The outcome was the run's response in the primary window minus the mean of its responses over the 146 shifted schedules (1,329 runs of 146 participants), averaged over the target neighbourhood, over all parcels or as the neighbourhood minus parcels more than 50 mm from the target. For the own-target contrast, every run contributed one row for each of the eleven target neighbourhoods (the parcel containing the target coordinate and the parcels within 10 mm); the model had fixed effects for each combination of participant and neighbourhood, and its coefficient of interest indicated whether the run's own target was the neighbourhood's target. The nine target-difference tests and the three own-target contrasts formed family F20. For the timing analysis, the own-target contrast was recomputed from the extended FIR model (four lags before and ten after the pulse; shifts of at least fifteen frames) for the three estimators of the coordinate series, per lag and in three windows (before the pulse, $-4.8$ to $-2.4$ s; 0–2.4 s; and the primary window), with 1,319 runs of 145 participants (family F21).

#### S1.9 Correction families

Table S4 lists the families within which BH correction was applied, the number of tests in each and the numbers below $p = 0.05$ and $q = 0.05$.

**Table S4:** Correction families. $q$ values were computed within each family (BH).

| Family | Content | Tests | $p < 0.05$ | $q < 0.05$ |
| --- | --- | ---: | ---: | ---: |
| F1 | primary rest-stimulation | 4 | 3 | 3 |
| F2 | rest-stimulation robustness | 123 | 92 | 90 |
| F3 | acquisition differences | 4 | 4 | 4 |
| F4 | structural references | 6 | 3 | 3 |
| F4b | rest-stimulation effects on alternative references | 36 | 33 | 33 |
| F4c | null-graph ensemble | 12 | 7 | 7 |
| F5 | fingerprinting | 16 | 16 | 16 |
| F6 | target identification | 18 | 9 | 7 |
| F7 | target locality | 60 | 41 | 40 |
| F8 | surrogate baselines | 84 | 67 | 65 |
| F9a | primary event tests | 9 | 6 | 6 |
| F9b | per-target event tests | 36 | 5 | 5 |
| F9c | local pulse excess | 55 | 14 | 5 |
| F9d | event timing and motion | 51 | 24 | 19 |
| F10 | remote structural propagation | 34 | 1 | 0 |
| F11 | individual reorganization | 18 | 14 | 14 |
| F12 | split-half target responses | 32 | 32 | 32 |
| F13 | cross-atlas replication | 60 | 53 | 53 |
| F14 | network omnibus | 12 | 9 | 8 |
| F15 | network event contrasts schaefer1000x17 | 3 | 3 | 3 |
| F15 | network event contrasts schaefer100x7 | 3 | 3 | 3 |
| F15 | network event contrasts schaefer200x7 | 3 | 3 | 3 |
| F16 | conventional measures | 4 | 3 | 3 |
| F17 | state-space dynamics | 5 | 1 | 0 |
| F18 | distribution beyond location | 8 | 8 | 8 |
| F19 | target differences in the stimulation-run state | 48 | 48 | 48 |
| F20 | repeated-measures target tests of the pulse response | 12 | 1 | 0 |
| F21 | own-target timing sensitivity | 27 | 1 | 0 |
| F22 | scale-resolved pulse-locked responses | 6 | 1 | 1 |

### S2 Supplementary results

#### S2.1 Properties of the coordinates

Figure S4 gives the reliability of the coordinate maps and the correlations between coordinates within parcels, and Figure S5 the full-run correlations between band-limited scale components, a signal-level counterpart of phase alignment. Figure S6 shows the retention of eligible frames and the framewise displacement, DVARS and tSNR of the two acquisitions; Table S3 lists the eligible frames that entered each analysis.

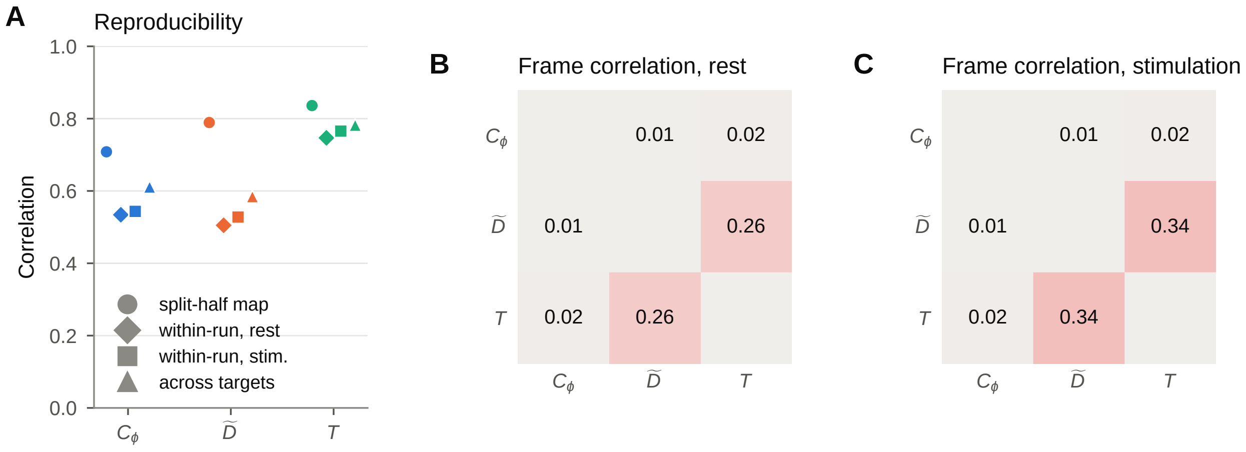


**Figure S4:** Reliability and complementarity of the coordinates. (A) Median split-half correlation of rest–stimulation parcel maps (500 splits of participants), within-run stability (correlation of parcel profiles between thirds of a run, median across runs) at rest and during stimulation, and consistency across targets within a session. (B–C) Within-parcel correlations between coordinates over eligible frames, averaged in Fisher-$z$ space over parcels and runs, at rest and during stimulation.

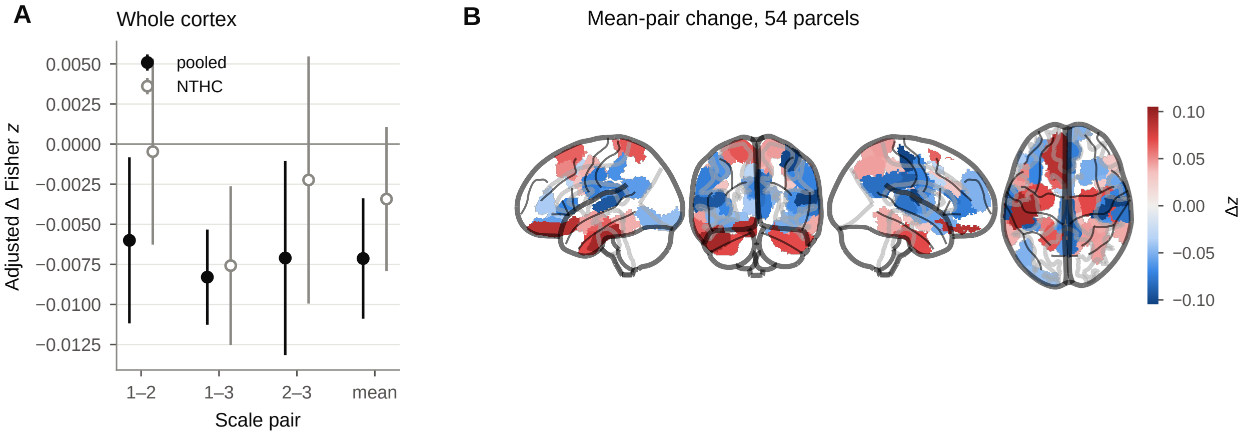


**Figure S5:** Full-run correlations between band-limited scale components, a signal-level counterpart of phase alignment. (A) Change, stimulation minus rest, in the Fisher-$z$ correlation of each pair of scales and of their mean, adjusted for FD and DVARS changes (95% CI; restricted wild bootstrap), for all participants and for healthy controls without trauma exposure. (B) Parcels whose mean-pair correlation changed (BH).

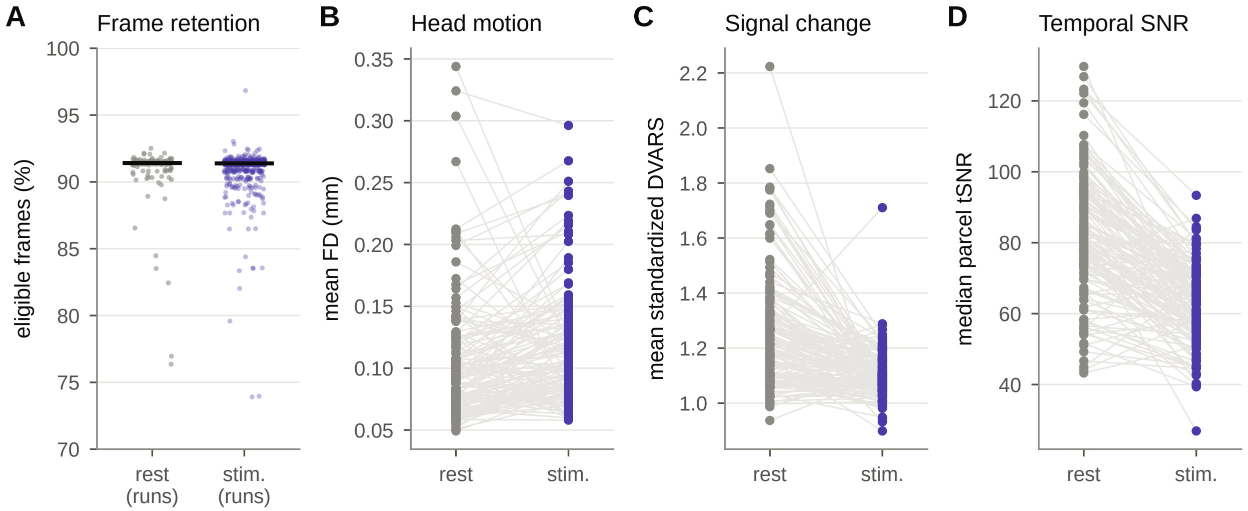


**Figure S6:** Frame retention and acquisition quality. (A) Percentage of eligible frames per run (resting runs at matched sampling); lines, medians. (B–D) Participant mean framewise displacement, mean standardized DVARS and median parcel tSNR at rest and during stimulation (lines join participants).

#### S2.2 Individual information

Rest–stimulation differences were also individual. Change maps computed from separately processed halves of the data identified 42.0% of 125 participants (chance 0.8%), and 41.6% after each participant's tSNR- and intensity-change maps had been regressed out (main Figure 2B–C; main Table 4). A participant's change map correlated with their own change map from the other half ($r = 0.29$, 0.29 and 0.39 for the three coordinates) but not with other participants' resting maps, and it was weakly anticorrelated with the participant's own resting map ($r$ from $-0.19$ to $-0.22$), as expected in part from regression toward the mean (main Figure 2E). Target-specific responses were reproducible in the same way: own-target-minus-other-target maps correlated between independent halves of the stimulation runs ($r = 0.17$ for the joint state and 0.20 for tilt; permutation $p = 0.001$).

The state was not more identifiable than every conventional measure (main Figure 2D; main Table 4). Band amplitude (81.7%) and the structural decoupling index (81.0%) identified participants as well as the joint state, and phase alignment combined with tilt identified slightly more (83.8%). Connectivity strength (37.2%) and fALFF (23.4%) were less individual. Several conventional measures also differed between rest and stimulation at matched sampling with FD/DVARS adjustment: fALFF was lower ($d_{\mathrm{adj}} = -0.70$), connectivity strength was lower ($-0.46$) and the structural decoupling index was higher ($+1.01$), whereas no difference was detected in band amplitude ($+0.04$).

#### S2.3 State location and distribution

**Distribution.** Table S5 gives the distribution differences of participant summaries and frames for all participants and for healthy controls without trauma exposure. In the FD/DVARS-adjusted tests, state distributions differed between rest and stimulation in all 200 parcels for participant summaries and in 177 parcels for frames within participants, and both whole-cortex tests gave $q < 10^{-4}$ (main Figure 3D). Descriptively, the between-condition dissimilarity exceeded the within-condition dissimilarity by 5.0% for participant summaries and 3.3% for frames (unadjusted; Figure S7). Tilt contributed most to the frame-level differences (166 parcels, against 93 for dispersion and 73 for phase alignment). Because both quantities also respond to differences in location, the frame-level analysis was repeated with every run centred on its own centroid (main Figure 3D; Table S6 and Figure S8). Adjusted tests still detected differences in the joint state (142 parcels; whole-cortex $q < 10^{-4}$), in phase alignment (45 parcels) and in dispersion (34 parcels), with unadjusted relative excesses of 2.0% (95% interval 1.4–2.7%), 1.4% and 0.5%. For tilt, the relative excess fell from 5.0% to 0.2% (95% interval $-0.04$ to 0.47%) and 11 parcels differed, although the whole-cortex adjusted test remained significant ($q = 0.003$). With each run’s spread also removed, the joint state differed in 155 parcels (relative excess 2.3%, 1.5–3.5%), whereas no single coordinate differed in more than 39 parcels. These remaining differences may arise from the shape of the individual coordinate distributions, from the dependence between coordinates, or from both; the larger number of joint-state parcels is consistent with a contribution from dependence, such as the stronger correlation between dispersion and tilt during stimulation, but the tests do not separate the two. The pattern was similar when rest was compared with a single stimulation run per participant (89–151 parcels for the joint state). The shape differences were larger in parcels with low resting tSNR (Spearman $\rho = -0.31$) but were present in every tertile of resting tSNR (Table S7). Tilt differences were therefore predominantly associated with location, with smaller residual distribution differences, whereas phase alignment and the joint state also differed in distribution shape.

The recomputation of the primary analysis with fewer random features reproduced its estimates (joint state 3.3%, 177 parcels). With location removed, the tilt difference fell from 5.0% to 0.2%, whereas the phase-alignment excess changed little (from 1.6% to 1.4%), and the joint-state excess was highest in the limbic network.

**Table S5:** Rest–stimulation distribution differences with FD/DVARS adjustment. Relative excess of between-condition over within-condition dissimilarity (%), with the number of parcels (of 200) that differ (BH) in parentheses. Every global test differed between conditions (all participants, $q < 10^{-4}$; NTHC, $q \leq 0.019$).

| Sample | Level | $C_\phi$ | $\widetilde{D}$ | $T$ | Joint |
|---|---|---:|---:|---:|---:|
| all participants | participant summaries | 3.6 (177) | 5.6 (197) | 3.8 (186) | 4.9 (200) |
| all participants | frames | 1.6 (73) | 2.4 (93) | 5.0 (166) | 3.3 (177) |
| NTHC | participant summaries | 3.6 (48) | 5.8 (85) | 3.0 (59) | 4.7 (147) |
| NTHC | frames | 1.6 (10) | 1.8 (18) | 2.6 (62) | 2.2 (58) |

**Table S6:** Frame-level distribution differences with location, and location and scale, removed from every run (FD/DVARS-adjusted; 145 participants). Cells: relative excess of between-condition over within-condition dissimilarity (%), with the number of parcels (of 200) that differ (BH across the 800 parcel tests of each form) in parentheses. Joint 95% CI: participant bootstrap. $T$ $p$: global test of tilt (restricted wild bootstrap). Every global test of $C_\phi$, $\widetilde{D}$ and the joint state gave $p \leq 3 \times 10^{-5}$ (smallest attainable $10^{-5}$). Rows “one”: a single stimulation run per participant drawn at random.

| Analysis | Stimulation runs | $C_\phi$ | $\widetilde{D}$ | $T$ | Joint | Joint 95% CI | $T$ $p$ |
|---|---|---:|---:|---:|---:|---:|---:|
| As primary | all | 1.59 (66) | 2.45 (86) | 5.03 (165) | 3.33 (177) | [2.25, 4.87] | $1.0 \times 10^{-5}$ |
| | one (draw 1) | 1.21 (47) | 1.84 (77) | 4.50 (166) | 2.84 (177) | [1.72, 4.41] | $1.0 \times 10^{-5}$ |
| Location removed | all | 1.39 (45) | 0.52 (34) | 0.18 (11) | 1.95 (142) | [1.42, 2.68] | 0.003 |
| | one (draw 1) | 0.98 (36) | 0.42 (26) | 0.20 (7) | 1.54 (123) | [1.02, 2.24] | 0.012 |
| | one (draw 2) | 1.09 (22) | 0.17 (16) | 0.09 (11) | 1.05 (89) | [0.70, 1.58] | $5.1 \times 10^{-4}$ |
| Location and scale removed | all | 1.26 (39) | 0.36 (12) | 0.04 (4) | 2.33 (155) | [1.49, 3.54] | 0.032 |
| | one (draw 1) | 0.91 (37) | 0.23 (13) | 0.06 (4) | 1.89 (151) | [1.07, 3.01] | 0.057 |

**Size and movement.** No significant corrected whole-cortex differences in trajectory size or

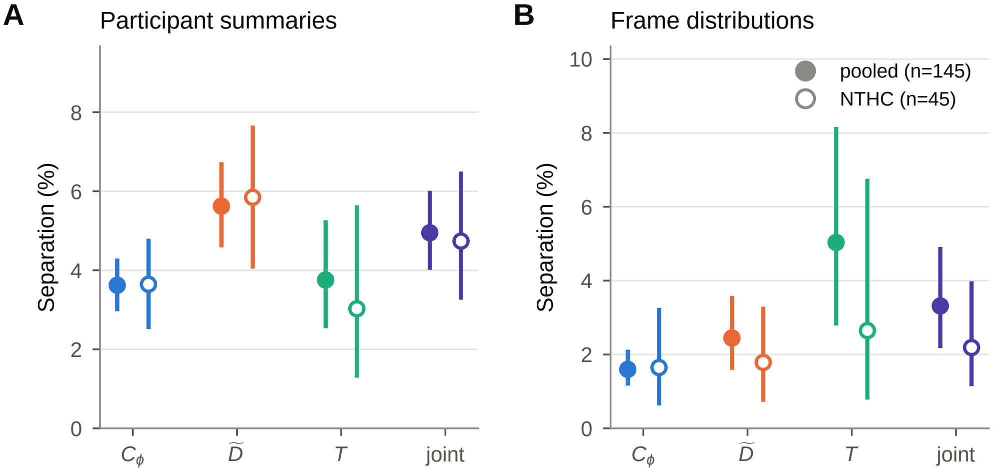


**Figure S7:** Whole-cortex separation of the rest and stimulation distributions of participant summaries (A) and frames (B): relative excess of between-condition over within-condition dissimilarity, with 95% participant-bootstrap intervals, for all participants (filled) and the 45 healthy controls without trauma exposure (open).

**Table S7:** Spatial relation between the location-controlled distribution differences and signal quality (all stimulation runs). Spearman correlation (with $p$) across the 200 parcels between the relative excess and resting log tSNR, and the change in log tSNR (stimulation minus rest); and the number of parcels that differ in each tertile of resting tSNR (lowest / middle / highest).

| Analysis | Outcome | Parcels | $\rho$, resting tSNR | $\rho$, tSNR change | Parcels by tSNR tertile |
| --- | --- | ---: | ---: | ---: | ---: |
| Location removed | joint | 142 | $-0.29$ ($3.5 \times 10^{-5}$) | $+0.17$ (0.015) | 55 / 47 / 40 |
| Location removed | $C_\phi$ | 45 | $-0.11$ (0.11) | $+0.01$ (0.90) | 19 / 17 / 9 |
| Location and scale removed | joint | 155 | $-0.31$ ($8.9 \times 10^{-6}$) | $+0.18$ (0.010) | 56 / 47 / 52 |
| Location and scale removed | $C_\phi$ | 39 | $-0.14$ (0.049) | $+0.03$ (0.70) | 18 / 13 / 8 |

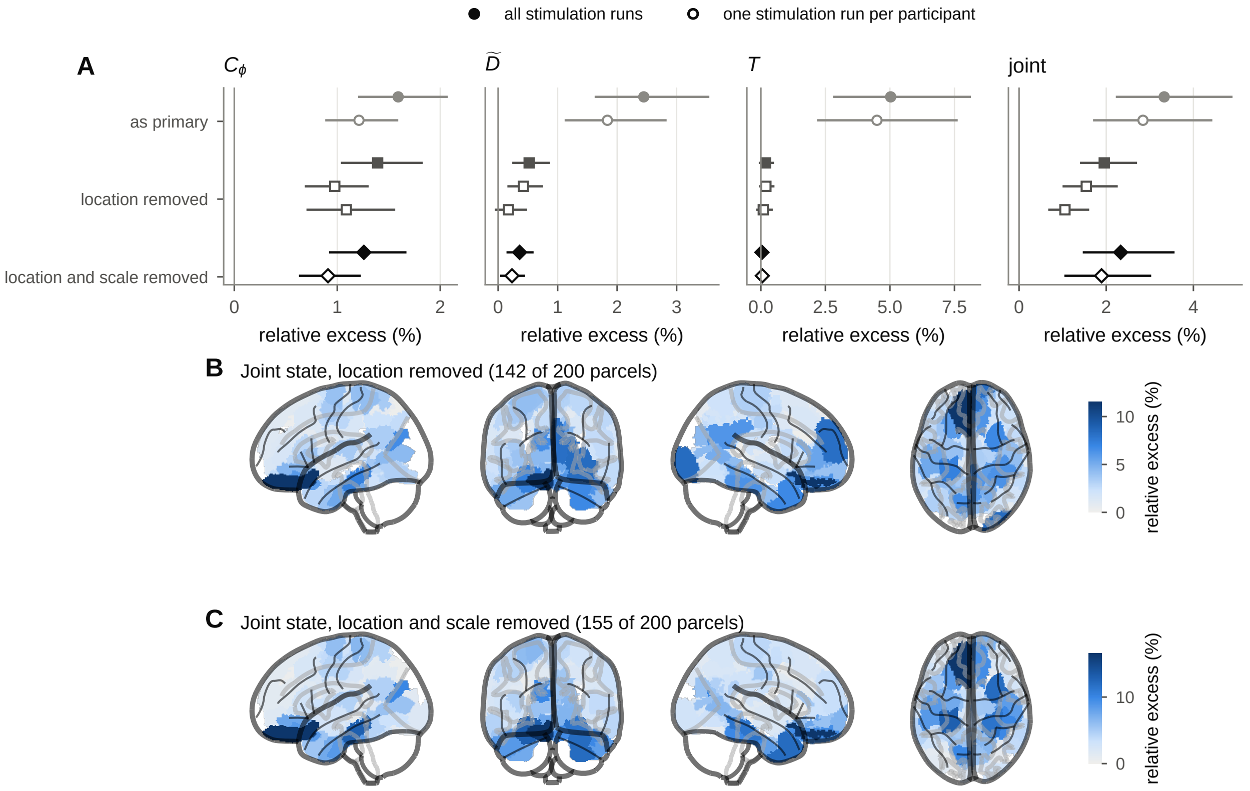



**Figure S8:** State distributions beyond location. (A) Relative excess of between-condition over within-condition dissimilarity of frame-state distributions (95% participant-bootstrap CIs) for each coordinate and the joint state, as in the primary analysis (circles), with each run's location removed (squares) and with location and scale removed (diamonds); filled, all stimulation runs; open, one stimulation run per participant. (B–C) Joint-state relative excess in the parcels that differ (BH) with location removed (B) and with location and scale removed (C).

movement were detected in the primary analysis. Log spread differed by $+0.006$ ($[-0.002, 0.014]$; $d_{\text{adj}} = +0.14$, $q = 0.15$), and 16 parcels differed (12 larger, 4 smaller during stimulation; main Figure 3B). The mean step length differed by $+0.007$ standardized units per frame ($[0.000, 0.014]$, against a resting mean of 0.731; $d_{\text{adj}} = +0.20$, uncorrected $p = 0.038$, $q = 0.19$), and persistence by $+0.0005$ ($[-0.0016, 0.0026]$; $d_{\text{adj}} = +0.05$, $q = 0.98$). Without adjustment, spread was smaller during stimulation ($d_z = -0.23$, $p = 0.007$) and persistence was lower ($d_z = -0.23$, $p = 0.007$); neither difference was present with FD/DVARS adjustment or with additional tSNR adjustment. In the three replication atlases, FD/DVARS-adjusted spread was slightly larger during stimulation ($d_{\text{adj}} = 0.22$ to $0.34$). The estimates for size and movement were sensitive to the resting-run sampling (main Section 3.5); with the last 400.8 s of the resting runs, for example, step length was slightly larger during stimulation runs ($d_{\text{adj}} = +0.27$, $q = 0.012$), whereas with the first 400.8 s no difference was detected ($+0.10$, $q = 0.45$). Table S8 gives step length and persistence at rest and during stimulation.

**Table S8:** Whole-cortex step length and persistence of the state at rest and during stimulation (standardized units; step length per 2.4-s frame), rest–stimulation effects (unadjusted $d_z$; FD/DVARS-adjusted $d_{\text{adj}}$ with $p$; and $d_{\text{adj}}$ with additional tSNR adjustment) and parcels that increase/decrease with FD/DVARS adjustment (BH across 200). The last two rows use resting runs at native sampling (2.0-s frames), for which the measures are not comparable.

| Outcome | Rest | Stimulation | $d_z$ | $d_{\text{adj}}$ ($p$) | $d_{\text{adj}}$, + tSNR | Parcels |
| --- | ---: | ---: | ---: | ---: | ---: | ---: |
| Step length | 0.731 | 0.733 | $+0.04$ | $+0.20$ (0.038) | $+0.30$ | 7/0 |
| Persistence (mean) | 0.824 | 0.821 | $-0.23$ | $+0.05$ (0.65) | $-0.29$ | 0/0 |
| Persistence, $C_\phi$ | 0.885 | 0.885 | $-0.09$ | $-0.02$ (0.88) | $+0.03$ | 0/0 |
| Persistence, $\widetilde{D}$ | 0.758 | 0.756 | $-0.14$ | $+0.10$ (0.36) | $-0.45$ | 6/1 |
| Persistence, $T$ | 0.829 | 0.824 | $-0.30$ | 0.00 (0.98) | $-0.21$ | 0/0 |
| Step length, rest at native sampling | 0.641 | 0.733 | $+2.77$ | $+2.97$ ($5.8 \times 10^{-65}$) | $+3.10$ | 200/0 |
| Persistence, rest at native sampling | 0.859 | 0.821 | $-3.87$ | $-4.03$ ($6.7 \times 10^{-79}$) | $-4.59$ | 0/200 |

**Dependence on the adjustment model.** The FD/DVARS-adjusted model estimates differences at zero change in FD and DVARS, a point near which few participants lie: only 30 of 145 participants had a non-negative change in DVARS. Three further estimates bound this dependence (main Table 5; main Figure 3B). Lower phase alignment and higher tilt were present without adjustment ($d_z = -0.40$ and $+0.38$), with FD, DVARS and tSNR adjustment ($d_{\text{adj}} = -0.36$ and $+0.68$) and, without adjustment, in the 49 participants whose FD and DVARS changed least ($d_z = -0.67$ and $+0.37$). The dispersion difference was smaller without adjustment ($d_z = +0.12$) and absent with additional tSNR adjustment ($d_{\text{adj}} = -0.04$). It could not be separated from the lower tSNR of the stimulation coil and is not interpreted further. Table S9 gives the estimates that differ in their reliance on the motion model.

**Table S9:** Whole-cortex standardized effects (unadjusted rows, $d_z$; adjusted rows, $d_{\mathrm{adj}}$) and parcels with a location difference under estimates that differ in their reliance on the motion model. The subsets closest to zero motion change were selected by the distance from zero of the FD and DVARS changes in standard units.

| Estimate | $n$ | $C_\phi$ | $\widetilde{D}$ | $T$ | Log spread | Displaced parcels |
| --- | ---: | ---: | ---: | ---: | ---: | ---: |
| unadjusted, all | 145 | −0.40 | +0.12 | +0.38 | −0.23 | 170 |
| FD/DVARS-adjusted (primary), all | 145 | −0.47 | +0.42 | +0.61 | +0.14 | 181 |
| FD/DVARS and tSNR adjusted, all | 145 | −0.36 | −0.04 | +0.68 | +0.05 | 175 |
| unadjusted, third closest to zero motion change | 49 | −0.67 | +0.29 | +0.37 | −0.12 | 74 |
| unadjusted, quarter closest to zero motion change | 37 | −0.59 | +0.21 | +0.28 | −0.14 | 35 |
| unadjusted, DVARS change at or above the median | 73 | −0.58 | +0.28 | +0.42 | +0.28 | 135 |

#### S2.4 Scale-resolved and network differences

The rest–stimulation difference varied across the seven networks (main Figure 4E–F). The six between-network differences of the displacement vectors were non-zero ($F_{18,127} = 11.4$ unadjusted and $F_{18,125} = 7.9$ with FD/DVARS adjustment; sign-flip $p = 0.0001$, the smallest attainable), and this held without the limbic network, after removing tSNR- and intensity-change maps, with global signal regression or aCompCor, after removing each participant's pattern of distance to their targets, in the 45 healthy controls without trauma exposure ($p \leq 0.004$), and in Schaefer-100 and Schaefer-1000 (Table S10). The network pattern was reproducible between random halves of participants (median $r = 0.87$). Whether the network partition explained the displacement map beyond its spatial smoothness depended on atlas and model: it did in Schaefer-1000 (spin $p = 0.004$ and $0.014$) and in Schaefer-200 without adjustment ($p = 0.038$), but not with FD/DVARS adjustment in Schaefer-200 ($p = 0.12$) or in Schaefer-100 ($p = 0.07$–$0.08$).

The displacement had a shared and a network-specific part (main Figure 4E–F). The shared part was the tilt difference, present in every network ($+0.08$ to $+0.15$, all $p < 0.001$), with less broad-scale amplitude in five networks and more fine-scale amplitude in all seven (main Figure 4C–D). The network-specific part was mainly phase alignment, which was lower in the salience/ventral attention network ($-0.012$, $q = 0.034$; $q = 0.050$ in Schaefer-1000) and in the default network in Schaefer-1000 ($q = 0.004$; $q = 0.18$ and $0.064$ in Schaefer-200 and Schaefer-100), and higher in the limbic network ($+0.020$). The limbic network differed most (1.29 SD, against 0.47–0.72 SD elsewhere) and deviated most from the shared direction ($28^\circ$, against 8–$18^\circ$), but it also had the lowest resting tSNR (32, against 80–94 elsewhere), and its deviation should be read with that in mind.

**Table S10:** Test of between-network differences in displacement: multivariate intercept $F$ statistic of the six (five without the limbic network) between-network differences of the three-dimensional displacement vectors, with sign-flip calibrated $p$ (9,999 flips; smallest attainable $10^{-4}$).

| Atlas | Analysis | $F$ | df | $p$ (sign flip) |
|---|---|---:|---:|---:|
| Schaefer-200 | unadjusted | 11.4 | 18, 127 | $1.0 \times 10^{-4}$ |
| Schaefer-200 | FD/DVARS-adjusted | 7.9 | 18, 125 | $1.0 \times 10^{-4}$ |
| Schaefer-200 | limbic excluded | 5.2 | 15, 130 | $1.0 \times 10^{-4}$ |
| Schaefer-200 | limbic excluded, FD/DVARS-adjusted | 4.1 | 15, 128 | $1.0 \times 10^{-4}$ |
| Schaefer-200 | tSNR/intensity maps removed | 10.4 | 18, 127 | $1.0 \times 10^{-4}$ |
| Schaefer-200 | tSNR/intensity maps removed, FD/DVARS-adjusted | 7.5 | 18, 125 | $1.0 \times 10^{-4}$ |
| Schaefer-200 | global-signal regression, FD/DVARS-adjusted | 7.7 | 18, 125 | $1.0 \times 10^{-4}$ |
| Schaefer-200 | aCompCor, FD/DVARS-adjusted | 7.3 | 18, 125 | $1.0 \times 10^{-4}$ |
| Schaefer-200 | target-distance pattern removed, FD/DVARS-adjusted | 5.7 | 18, 125 | $1.0 \times 10^{-4}$ |
| Schaefer-200 | NTHC subset (n = 45) | 4.6 | 18, 27 | $2.0 \times 10^{-4}$ |
| Schaefer-200 | NTHC subset, FD/DVARS-adjusted | 2.8 | 18, 25 | 0.004 |
| Schaefer-100 | unadjusted | 6.7 | 18, 127 | $1.0 \times 10^{-4}$ |
| Schaefer-100 | FD/DVARS-adjusted | 5.8 | 18, 125 | $1.0 \times 10^{-4}$ |
| Schaefer-100 | limbic excluded | 3.8 | 15, 130 | $1.0 \times 10^{-4}$ |
| Schaefer-100 | limbic excluded, FD/DVARS-adjusted | 3.3 | 15, 128 | $1.0 \times 10^{-4}$ |
| Schaefer-1000 | unadjusted | 20.7 | 18, 127 | $1.0 \times 10^{-4}$ |
| Schaefer-1000 | FD/DVARS-adjusted | 13.1 | 18, 125 | $1.0 \times 10^{-4}$ |
| Schaefer-1000 | limbic excluded | 7.2 | 15, 130 | $1.0 \times 10^{-4}$ |
| Schaefer-1000 | limbic excluded, FD/DVARS-adjusted | 5.1 | 15, 128 | $1.0 \times 10^{-4}$ |

#### S2.5 Anatomical controls and measurement sensitivity analyses

The subsections follow the order of main Section 3.5; the null-graph analyses are reported in the main text (Figure 5 and Table 6).

##### S2.5.1 Signal scaling

Figure S9 shows the whole-cortex rest–stimulation effects under three signal scalings and the surrogate analyses of the phase-alignment reversal in scanner units.

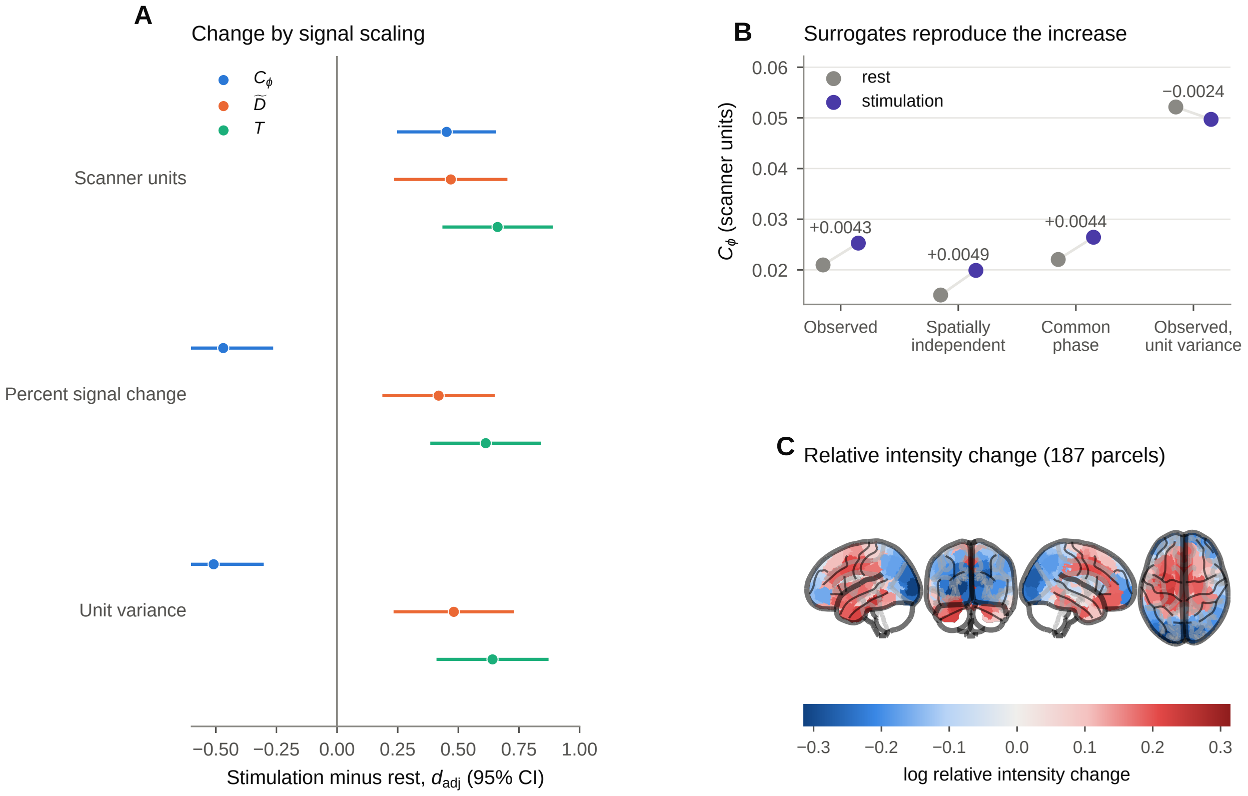



**Figure S9:** Signal scaling and the receive-coil gain. (A) Whole-cortex rest–stimulation effects (95% CI) with residuals in scanner units, in percent signal change (primary) and scaled to unit variance. (B) Scanner-unit phase alignment at rest and during stimulation for the observed data, for surrogates randomized independently in each parcel (keeping each parcel's spectrum and variance), for surrogates with one phase sequence shared by all parcels (keeping the linear spatiotemporal covariance) and for observed data scaled to unit variance; numbers give stimulation minus rest. (C) Change in relative image intensity between the eight-channel and single-channel receive coils in the 187 parcels where it differs (BH).

##### S2.5.2 Analysis settings and atlases

Across the primary and nine alternative settings, 168–187 of 200 parcels differed in location (84–93.5%), phase alignment was lower ($d_{\text{adj}} = -0.30$ to $-0.57$), tilt was higher ($+0.52$ to $+0.67$) and no difference in spread was detected ($p \geq 0.11$; main Figure 6B; Table S11). The same pattern held in every atlas (Figure S10): 86 of 100, 141 of 148 and 995 of 1,000 parcels differed, phase alignment was lower ($d_{\text{adj}} = -0.23$ to $-0.79$) and tilt higher ($+0.48$ to $+0.94$). The definition does not depend on three scales: with four scales in Schaefer-200, phase alignment was lower ($d_{\text{adj}} = -0.30$) and tilt higher (+0.58) in 179 parcels, and with five scales in Schaefer-1000 the corresponding effects were −0.46 and +0.94 (995 of 1,000 parcels).

**Table S11:** Rest–stimulation effects with FD/DVARS adjustment under alternative analysis settings, atlases, nuisance models and signal scalings: whole-cortex $d_{\mathrm{adj}}$ of each coordinate, displaced parcels and log-spread $d_{\mathrm{adj}}$ ($p$).

| Analysis | $C_\phi$ | $\widetilde{D}$ | $T$ | Displaced | Log spread ($p$) |
| --- | ---: | ---: | ---: | ---: | ---: |
| Primary | −0.47 | +0.42 | +0.61 | 181/200 | +0.14 (0.15) |
| Four scales | −0.30 | +0.46 | +0.58 | 179/200 | +0.15 (0.11) |
| Half-width 0.15 octave | −0.51 | +0.43 | +0.61 | 180/200 | +0.14 (0.16) |
| Half-width 0.40 octave | −0.42 | +0.40 | +0.62 | 179/200 | +0.15 (0.13) |
| Band 0.01–0.10 Hz | −0.57 | +0.44 | +0.67 | 187/200 | +0.10 (0.29) |
| Band 0.03–0.07 Hz | −0.39 | +0.35 | +0.52 | 168/200 | +0.13 (0.19) |
| Amplitude floor 0th percentile | −0.45 | +0.43 | +0.61 | 181/200 | +0.11 (0.25) |
| Amplitude floor 5th percentile | −0.48 | +0.40 | +0.61 | 179/200 | +0.14 (0.16) |
| Tract fraction 0.80 | −0.41 | +0.42 | +0.62 | 180/200 | +0.14 (0.14) |
| Tract fraction 0.95 | −0.47 | +0.42 | +0.61 | 181/200 | +0.15 (0.14) |
| Schaefer-100 | −0.23 | +0.20 | +0.48 | 86/100 | +0.22 (0.028) |
| Schaefer-1000 | −0.46 | +0.86 | +0.94 | 995/1000 | +0.26 (0.008) |
| Destrieux-148 | −0.79 | +0.65 | +0.82 | 141/148 | +0.34 (0.001) |
| Global signal regression | −0.26 | +0.35 | +0.40 | 127/200 | +0.16 (0.100) |
| Anatomical CompCor | −0.39 | +0.44 | +0.57 | 160/200 | +0.13 (0.17) |
| Scanner units | +0.45 | +0.47 | +0.66 | 194/200 | +0.49 ($1.4 \times 10^{-6}$) |
| Unit variance | −0.51 | +0.48 | +0.64 | 197/200 | +0.36 ($8.3 \times 10^{-4}$) |

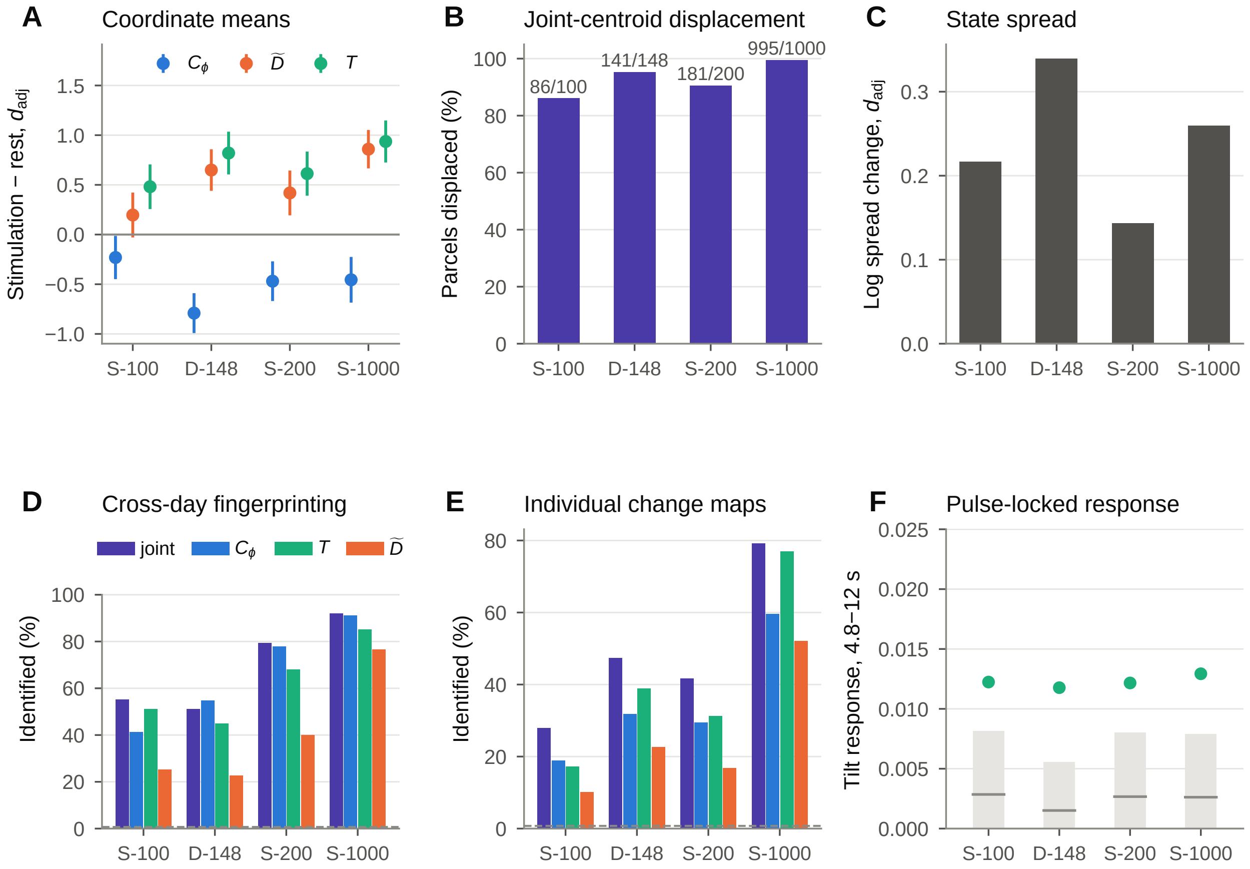


**Figure S10:** Replication in Schaefer-100 (S-100), Destrieux-148 (D-148), Schaefer-200 (S-200, primary) and Schaefer-1000 (S-1000). (A) Rest–stimulation change of the whole-cortex coordinate means with FD/DVARS adjustment (95% CI). (B) Parcels with a displaced centroid. (C) Change in log state spread. (D) Cross-day identification (chance 0.7%, dashed). (E) Identification from change maps computed from separately processed halves. (F) Whole-cortex tilt response 4.8–12 s after the pulses (green) against the central 95% (grey) and mean of the 146 shifts of at least 26.4 s.

##### S2.5.3 Temporal sampling and observation duration

The coordinate means were almost unaffected by the resting sampling, whereas spread, movement and fALFF were strongly affected (Tables S12–S15; Figure S11). With FD/DVARS adjustment, phase alignment differed by $d_{\text{adj}} = -0.44$ to $-0.47$ and tilt by $+0.61$ to $+0.66$ under every sampling, and 181 to 188 parcels differed in location (Table S14). The dispersion difference was smaller with resting runs at 2.0 s or at full length ($d_{\text{adj}} = +0.26$ to $+0.28$) than with matched sampling ($+0.37$ to $+0.42$), and without adjustment it was absent under every sampling. Spread was smaller during stimulation runs with resting runs at native sampling ($d_z = -0.52$; $d_{\text{adj}} = -0.21$) or with only the repetition time matched ($-0.54$; $-0.23$); matching the duration reduced this difference, and with both matched no difference was detected with FD/DVARS adjustment in any of the three windows ($d_{\text{adj}} = +0.09$ to $+0.18$). Step length and persistence differed by several standard deviations when the resting runs had 2.0-s frames and by less than 0.5 when the frame interval was matched. Among the matched windows, step length was slightly larger during stimulation runs with the last 400.8 s ($d_{\text{adj}} = +0.27$, $q = 0.012$) and the central 400.8 s ($+0.20$, uncorrected $p = 0.038$, $q = 0.076$ within this family), but not with the first ($+0.10$, $q = 0.45$); persistence did not differ in any matched window. fALFF changed sign between native and matched sampling, whereas band amplitude, connectivity strength and the structural decoupling index changed little (Table S15).

With resting runs at native sampling, spread was smaller during stimulation runs without adjustment ($d_z = -0.52$, $[-0.68, -0.36]$) and with FD/DVARS adjustment ($d_{\text{adj}} = -0.21$, $p = 0.030$). The unadjusted difference changed little when the repetition time alone was matched ($d_z = -0.54$); matching the duration alone reduced it ($-0.43$), and matching both reduced it further ($-0.23$ unadjusted; $+0.14$ with FD/DVARS adjustment). The three matched 400.8-s windows gave similar results with FD/DVARS adjustment (spread $+0.09$, $+0.14$ and $+0.18$; all 95% CIs including zero). Spread did not depend on whether the coordinate scaling was held fixed or re-estimated (Section S1.4), and Table S16 separates the contributions of the tissue signals and the resting sampling to the spread contrast. At native sampling, step length and persistence showed large differences ($d_z = +2.77$ and $-3.87$), values dominated by the difference in sampling interval. fALFF changed sign between native and matched sampling ($d_{\text{adj}} = +1.44$ and $-0.70$); its denominator sums the amplitude spectrum up to the Nyquist frequency, which differs between the two repetition times, and this difference is a plausible contributor to the reversal.

These results support the use of matched sampling as the primary comparison for interval- and duration-dependent measures in this dataset, and they show that the location results do not depend on it. Matching equalizes nominal sampling only; it does not recreate the stimulation acquisition and does not remove differences in receive-coil sensitivity, physiological aliasing, session or signal quality.

**Table S12:** Whole-cortex rest–stimulation contrasts under six resting samplings, unadjusted (stimulation minus rest, 95% CI, $d_z$, $p$, and $q$ within the sampling's family). Units as in main Table 5; step length per frame of the respective sampling.

| Outcome and resting sampling | Difference | 95% CI | $d_z$ | $p$ | $q$ |
| --- | ---: | ---: | ---: | ---: | ---: |
| $C_\phi$ *mean* | | | | | |
| native (2.0 s, 480 s) | −0.0035 | [−0.0050, −0.0021] | −0.41 | $1.8 \times 10^{-6}$ | $3.6 \times 10^{-6}$ |
| TR only (2.4 s, 480 s) | −0.0035 | [−0.0049, −0.0021] | −0.41 | $2.0 \times 10^{-6}$ | $4.1 \times 10^{-6}$ |
| duration only (2.0 s, 400 s) | −0.0034 | [−0.0048, −0.0019] | −0.38 | $1.1 \times 10^{-5}$ | $1.5 \times 10^{-5}$ |
| matched, first 400.8 s | −0.0038 | [−0.0052, −0.0023] | −0.43 | $8.3 \times 10^{-7}$ | $3.3 \times 10^{-6}$ |
| matched, central (primary) | −0.0036 | [−0.0051, −0.0021] | −0.40 | $3.6 \times 10^{-6}$ | $1.4 \times 10^{-5}$ |
| matched, last 400.8 s | −0.0036 | [−0.0051, −0.0021] | −0.39 | $4.8 \times 10^{-6}$ | $9.6 \times 10^{-6}$ |
| $\widetilde{D}$ *mean* | | | | | |
| native (2.0 s, 480 s) | −0.0005 | [−0.0054, 0.0045] | −0.01 | 0.86 | 0.86 |
| TR only (2.4 s, 480 s) | −0.0009 | [−0.0059, 0.0040] | −0.03 | 0.71 | 0.71 |
| duration only (2.0 s, 400 s) | −0.0004 | [−0.0053, 0.0045] | −0.01 | 0.88 | 0.88 |
| matched, first 400.8 s | +0.0017 | [−0.0035, 0.0068] | +0.05 | 0.52 | 0.52 |
| matched, central (primary) | +0.0037 | [−0.0012, 0.0086] | +0.12 | 0.14 | 0.14 |
| matched, last 400.8 s | +0.0048 | [−0.0003, 0.0098] | +0.16 | 0.064 | 0.064 |
| $T$ *mean* | | | | | |
| native (2.0 s, 480 s) | +0.065 | [0.038, 0.091] | +0.40 | $2.9 \times 10^{-6}$ | $3.9 \times 10^{-6}$ |
| TR only (2.4 s, 480 s) | +0.064 | [0.038, 0.091] | +0.40 | $3.5 \times 10^{-6}$ | $4.6 \times 10^{-6}$ |
| duration only (2.0 s, 400 s) | +0.063 | [0.036, 0.090] | +0.38 | $1.0 \times 10^{-5}$ | $1.5 \times 10^{-5}$ |
| matched, first 400.8 s | +0.059 | [0.032, 0.085] | +0.36 | $2.5 \times 10^{-5}$ | $4.9 \times 10^{-5}$ |
| matched, central (primary) | +0.062 | [0.035, 0.089] | +0.38 | $1.1 \times 10^{-5}$ | $2.1 \times 10^{-5}$ |
| matched, last 400.8 s | +0.067 | [0.040, 0.094] | +0.41 | $2.7 \times 10^{-6}$ | $9.6 \times 10^{-6}$ |
| *log spread* | | | | | |
| native (2.0 s, 480 s) | −0.0259 | [−0.0340, −0.0178] | −0.52 | $3.5 \times 10^{-9}$ | $1.4 \times 10^{-8}$ |
| TR only (2.4 s, 480 s) | −0.0271 | [−0.0353, −0.0189] | −0.54 | $1.0 \times 10^{-9}$ | $4.0 \times 10^{-9}$ |
| duration only (2.0 s, 400 s) | −0.0214 | [−0.0295, −0.0133] | −0.43 | $6.4 \times 10^{-7}$ | $2.5 \times 10^{-6}$ |
| matched, first 400.8 s | −0.0150 | [−0.0234, −0.0067] | −0.29 | $5.3 \times 10^{-4}$ | $7.1 \times 10^{-4}$ |
| matched, central (primary) | −0.0114 | [−0.0196, −0.0031] | −0.23 | 0.007 | 0.010 |
| matched, last 400.8 s | −0.0083 | [−0.0163, −0.0002] | −0.17 | 0.043 | 0.058 |
| *step length (per 2.4-s frame)* | | | | | |
| native (2.0 s, 480 s) | +0.0915 | [0.0861, 0.0969] | +2.77 | $1.2 \times 10^{-69}$ | $1.2 \times 10^{-69}$ |
| TR only (2.4 s, 480 s) | −0.0147 | [−0.0208, −0.0086] | −0.40 | $4.4 \times 10^{-6}$ | $4.4 \times 10^{-6}$ |
| duration only (2.0 s, 400 s) | +0.0931 | [0.0876, 0.0986] | +2.79 | $6.1 \times 10^{-70}$ | $6.1 \times 10^{-70}$ |
| matched, first 400.8 s | −0.0033 | [−0.0095, 0.0030] | −0.09 | 0.30 | 0.30 |
| matched, central (primary) | +0.0014 | [−0.0046, 0.0075] | +0.04 | 0.65 | 0.65 |
| matched, last 400.8 s | +0.0061 | [−0.0002, 0.0123] | +0.16 | 0.056 | 0.056 |
| *persistence* | | | | | |
| native (2.0 s, 480 s) | −0.0376 | [−0.0392, −0.0360] | −3.87 | $10.0 \times 10^{-89}$ | $2.0 \times 10^{-88}$ |
| TR only (2.4 s, 480 s) | −0.0048 | [−0.0066, −0.0030] | −0.44 | $5.4 \times 10^{-7}$ | $1.1 \times 10^{-6}$ |
| duration only (2.0 s, 400 s) | −0.0351 | [−0.0368, −0.0333] | −3.30 | $1.6 \times 10^{-79}$ | $3.2 \times 10^{-79}$ |
| matched, first 400.8 s | −0.0025 | [−0.0044, −0.0005] | −0.21 | 0.013 | 0.025 |
| matched, central (primary) | −0.0027 | [−0.0046, −0.0008] | −0.23 | 0.007 | 0.013 |
| matched, last 400.8 s | −0.0031 | [−0.0050, −0.0012] | −0.27 | 0.001 | 0.003 |

**Table S13:** As Table S12, with FD/DVARS adjustment (adjusted standardized effect $d_{\text{adj}}$). The matched-central rows reproduce the primary analysis.

| Outcome and resting sampling | Difference | 95% CI | $d_{\text{adj}}$ | $p$ | $q$ |
| --- | ---: | ---: | ---: | ---: | ---: |
| *$C_\phi$ mean* | | | | | |
| native (2.0 s, 480 s) | −0.0040 | [−0.0057, −0.0023] | −0.47 | $6.3 \times 10^{-6}$ | $1.3 \times 10^{-5}$ |
| TR only (2.4 s, 480 s) | −0.0040 | [−0.0057, −0.0023] | −0.46 | $7.9 \times 10^{-6}$ | $1.6 \times 10^{-5}$ |
| duration only (2.0 s, 400 s) | −0.0039 | [−0.0057, −0.0021] | −0.44 | $2.4 \times 10^{-5}$ | $4.7 \times 10^{-5}$ |
| matched, first 400.8 s | −0.0042 | [−0.0059, −0.0024] | −0.47 | $7.8 \times 10^{-6}$ | $1.6 \times 10^{-5}$ |
| matched, central (primary) | −0.0042 | [−0.0060, −0.0024] | −0.47 | $7.6 \times 10^{-6}$ | $1.5 \times 10^{-5}$ |
| matched, last 400.8 s | −0.0041 | [−0.0060, −0.0023] | −0.45 | $2.2 \times 10^{-5}$ | $4.5 \times 10^{-5}$ |
| *$\widetilde{D}$ mean* | | | | | |
| native (2.0 s, 480 s) | +0.0079 | [0.0016, 0.0141] | +0.28 | 0.014 | 0.019 |
| TR only (2.4 s, 480 s) | +0.0075 | [0.0012, 0.0137] | +0.27 | 0.019 | 0.019 |
| duration only (2.0 s, 400 s) | +0.0072 | [0.0009, 0.0134] | +0.26 | 0.024 | 0.033 |
| matched, first 400.8 s | +0.0106 | [0.0041, 0.0172] | +0.37 | 0.002 | 0.002 |
| matched, central (primary) | +0.0117 | [0.0054, 0.0180] | +0.42 | $3.4 \times 10^{-4}$ | $4.5 \times 10^{-4}$ |
| matched, last 400.8 s | +0.0122 | [0.0059, 0.0186] | +0.42 | $2.2 \times 10^{-4}$ | $2.9 \times 10^{-4}$ |
| *$T$ mean* | | | | | |
| native (2.0 s, 480 s) | +0.096 | [0.064, 0.129] | +0.66 | $2.5 \times 10^{-8}$ | $9.9 \times 10^{-8}$ |
| TR only (2.4 s, 480 s) | +0.096 | [0.064, 0.128] | +0.66 | $2.8 \times 10^{-8}$ | $1.1 \times 10^{-7}$ |
| duration only (2.0 s, 400 s) | +0.092 | [0.059, 0.125] | +0.61 | $2.2 \times 10^{-7}$ | $8.7 \times 10^{-7}$ |
| matched, first 400.8 s | +0.091 | [0.059, 0.124] | +0.63 | $1.2 \times 10^{-7}$ | $4.9 \times 10^{-7}$ |
| matched, central (primary) | +0.092 | [0.059, 0.125] | +0.61 | $2.1 \times 10^{-7}$ | $8.5 \times 10^{-7}$ |
| matched, last 400.8 s | +0.097 | [0.063, 0.130] | +0.64 | $5.0 \times 10^{-8}$ | $2.0 \times 10^{-7}$ |
| *log spread* | | | | | |
| native (2.0 s, 480 s) | −0.0088 | [−0.0168, −0.0009] | −0.21 | 0.030 | 0.030 |
| TR only (2.4 s, 480 s) | −0.0098 | [−0.0178, −0.0018] | −0.23 | 0.017 | 0.019 |
| duration only (2.0 s, 400 s) | −0.0052 | [−0.0134, 0.0030] | −0.12 | 0.21 | 0.21 |
| matched, first 400.8 s | +0.0036 | [−0.0048, 0.0121] | +0.09 | 0.40 | 0.40 |
| matched, central (primary) | +0.0061 | [−0.0022, 0.0144] | +0.14 | 0.15 | 0.15 |
| matched, last 400.8 s | +0.0076 | [−0.0003, 0.0155] | +0.18 | 0.059 | 0.059 |
| *step length (per 2.4-s frame)* | | | | | |
| native (2.0 s, 480 s) | +0.0964 | [0.0902, 0.1026] | +2.97 | $5.8 \times 10^{-65}$ | $5.8 \times 10^{-65}$ |
| TR only (2.4 s, 480 s) | −0.0085 | [−0.0155, −0.0015] | −0.24 | 0.017 | 0.034 |
| duration only (2.0 s, 400 s) | +0.0960 | [0.0899, 0.1022] | +2.88 | $7.4 \times 10^{-65}$ | $7.4 \times 10^{-65}$ |
| matched, first 400.8 s | +0.0038 | [−0.0031, 0.0108] | +0.10 | 0.28 | 0.45 |
| matched, central (primary) | +0.0072 | [0.0004, 0.0139] | +0.20 | 0.038 | 0.076 |
| matched, last 400.8 s | +0.0101 | [0.0029, 0.0173] | +0.27 | 0.006 | 0.012 |
| *persistence* | | | | | |
| native (2.0 s, 480 s) | −0.0346 | [−0.0363, −0.0329] | −4.03 | $6.7 \times 10^{-79}$ | $1.3 \times 10^{-78}$ |
| TR only (2.4 s, 480 s) | −0.0016 | [−0.0037, 0.0004] | −0.17 | 0.11 | 0.11 |
| duration only (2.0 s, 400 s) | −0.0318 | [−0.0336, −0.0300] | −3.47 | $7.8 \times 10^{-71}$ | $1.6 \times 10^{-70}$ |
| matched, first 400.8 s | +0.0009 | [−0.0014, 0.0032] | +0.08 | 0.45 | 0.45 |
| matched, central (primary) | +0.0005 | [−0.0016, 0.0026] | +0.05 | 0.65 | 0.65 |
| matched, last 400.8 s | +0.0002 | [−0.0019, 0.0024] | +0.02 | 0.85 | 0.85 |

**Table S14:** Parcels whose state centroid differs between rest and stimulation (multivariate intercept test, BH across 200) under each resting sampling.

| Resting sampling | Unadjusted | FD/DVARS-adjusted |
|---|---:|---:|
| native (2.0 s, 480 s) | 185 | 187 |
| TR only (2.4 s, 480 s) | 186 | 188 |
| duration only (2.0 s, 400 s) | 183 | 186 |
| matched, first 400.8 s | 174 | 181 |
| matched, central (primary) | 170 | 181 |
| matched, last 400.8 s | 172 | 181 |

**Table S15:** Conventional measures with resting runs at native and matched sampling: standardized whole-cortex effect with 95% CI and $q$ within the four measures, unadjusted ($d_z$) and with FD/DVARS adjustment ($d_{\mathrm{adj}}$).

| Measure | Resting sampling | $d_z$ [95% CI] | $q$ | $d_{\mathrm{adj}}$ [95% CI] | $q$ |
|---|---|---:|---:|---:|---:|
| band amplitude (log) | native | +0.60 [0.44, 0.77] | $4.9 \times 10^{-11}$ | +0.07 [−0.12, 0.27] | 0.44 |
| | matched (primary) | +0.58 [0.41, 0.74] | $2.2 \times 10^{-10}$ | +0.04 [−0.15, 0.23] | 0.70 |
| fALFF | native | +1.54 [1.38, 1.70] | $2.3 \times 10^{-39}$ | +1.44 [1.21, 1.67] | $9.3 \times 10^{-24}$ |
| | matched (primary) | −0.26 [−0.43, −0.10] | 0.002 | −0.70 [−0.93, −0.47] | $1.6 \times 10^{-8}$ |
| connectivity strength | native | −0.23 [−0.39, −0.06] | 0.007 | −0.50 [−0.73, −0.28] | $2.7 \times 10^{-5}$ |
| | matched (primary) | −0.19 [−0.36, −0.03] | 0.020 | −0.46 [−0.69, −0.24] | $1.2 \times 10^{-4}$ |
| SDI | native | +0.56 [0.39, 0.72] | $6.3 \times 10^{-10}$ | +0.80 [0.59, 1.02] | $2.7 \times 10^{-11}$ |
| | matched (primary) | +0.72 [0.56, 0.89] | $2.3 \times 10^{-14}$ | +1.01 [0.80, 1.23] | $9.5 \times 10^{-16}$ |

**Table S16:** Log spread contrasts with the tissue signals and resting sampling varied one at a time, in native coordinate units and with coordinates standardized by their pooled within-run SD ($d_z$ unadjusted; $d_{\mathrm{adj}}$ with FD/DVARS adjustment). Stimulation runs are identical in every row except the first, which uses DeepPrep's tissue signals.

| | | Unadjusted | | FD/DVARS-adjusted | |
|---|---|---:|---:|---:|---:|
| Data | Units | $d_z$ | $p$ | $d_{\mathrm{adj}}$ | $p$ |
| DeepPrep tissue signals; rest native (2.0 s, 480 s) | native units | −0.58 | $8.2 \times 10^{-11}$ | −0.32 | 0.001 |
| Rest native (2.0 s, 480 s) | native units | −0.53 | $2.2 \times 10^{-9}$ | −0.24 | 0.017 |
| Rest native (2.0 s, 480 s) | standardized | −0.52 | $3.5 \times 10^{-9}$ | −0.21 | 0.030 |
| Rest duration matched (2.0 s, central 400 s) | standardized | −0.43 | $6.4 \times 10^{-7}$ | −0.12 | 0.21 |
| Rest repetition time matched (2.4 s, 480 s) | standardized | −0.54 | $1.0 \times 10^{-9}$ | −0.23 | 0.017 |
| Rest matched (2.4 s, 400.8 s) | native units | −0.23 | 0.007 | +0.12 | 0.22 |
| Rest matched (2.4 s, 400.8 s); primary | standardized | −0.23 | 0.007 | +0.14 | 0.15 |

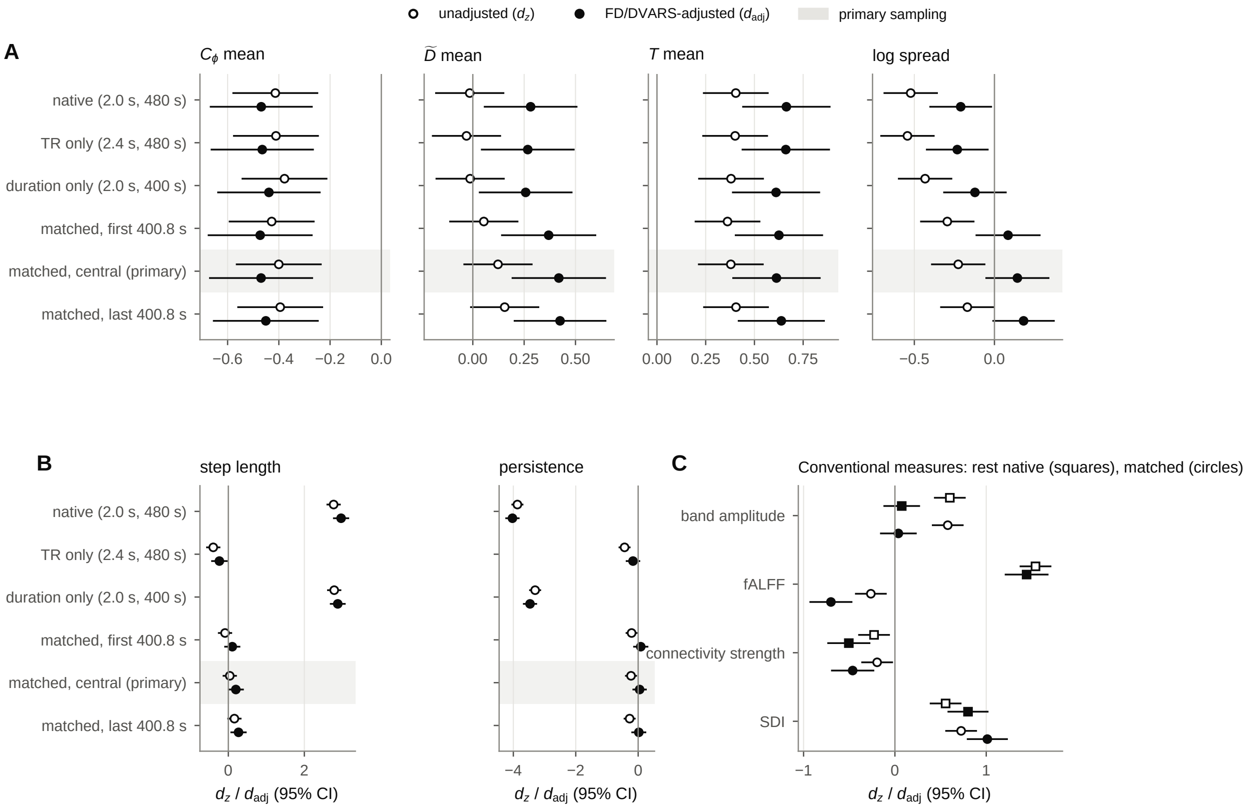


**Figure S11:** Rest–stimulation estimates under six resting samplings. (A) Coordinate means and log spread; (B) step length and persistence (note the different scale; values for 2.0-s frames are not comparable with those for 2.4-s frames); (C) conventional measures with resting runs at native (squares) and matched sampling (circles). Open symbols, unadjusted ($d_z$); filled, FD/DVARS-adjusted ($d_{\text{adj}}$); 95% CIs; shaded, primary sampling.

###### S2.5.4 Tissue signals

The phase-alignment and tilt differences depended on removing the signals shared with white matter and cerebrospinal fluid (main Figure 6D; Table S17). With the tissue signals from DeepPrep's masks, the differences were smaller ($C_\phi$ $d_{\text{adj}} = -0.39$; $T$ $+0.32$; 114 parcels), and without tissue regressors they were weak ($-0.18$, $p = 0.11$; and $+0.12$, $p = 0.24$; 102 parcels); the dispersion difference was present under all three models. The tissue regressors removed more broad-scale variance from stimulation runs than from resting runs (45.8% against 20.5%; paired $d_z = 2.08$), and somewhat more at the middle and fine scales (7.1% against 3.9%, and 7.3% against 4.2%). Stimulation runs thus carry a larger component of broad, tissue-shared signal, and the coordinates describe the signal that remains after its removal. Global signal regression and anatomical CompCor, which remove related components by other means, retained both differences ($C_\phi$ $-0.26$ and $-0.39$; $T$ $+0.40$ and $+0.57$; 127 and 160 parcels). Table S18 gives the variance removed at each scale.

**Table S17:** Whole-cortex rest–stimulation effects ($d_z$ for unadjusted, $d_{\text{adj}}$ for adjusted rows; $p$) and parcels with a location difference under three tissue-signal models that differ only in the white-matter and cerebrospinal-fluid regressors.

| Tissue signals | Model | $C_\phi$ | $\widetilde{D}$ | $T$ | Displaced parcels |
| --- | --- | ---: | ---: | ---: | ---: |
| Label-preserving masks (primary) | unadjusted | $-0.40$ ($3.6 \times 10^{-6}$) | $+0.12$ (0.14) | $+0.38$ ($1.1 \times 10^{-5}$) | 170 |
| Label-preserving masks (primary) | FD/DVARS-adjusted | $-0.47$ ($7.6 \times 10^{-6}$) | $+0.42$ ($3.4 \times 10^{-4}$) | $+0.61$ ($2.1 \times 10^{-7}$) | 181 |
| DeepPrep masks | unadjusted | $-0.32$ ($1.8 \times 10^{-4}$) | $-0.02$ (0.86) | $+0.12$ (0.16) | 116 |
| DeepPrep masks | FD/DVARS-adjusted | $-0.39$ ($2.6 \times 10^{-4}$) | $+0.28$ (0.008) | $+0.32$ (0.004) | 114 |
| No tissue regressors | unadjusted | $-0.15$ (0.078) | $+0.11$ (0.19) | $-0.07$ (0.41) | 127 |
| No tissue regressors | FD/DVARS-adjusted | $-0.18$ (0.11) | $+0.40$ ($1.5 \times 10^{-4}$) | $+0.12$ (0.24) | 102 |

**Table S18:** Percentage of each scale's variance removed by the tissue regressors at rest and during stimulation (participant means), and the paired $d_z$ of the difference.

| Tissue signals | Scale | Rest (%) | Stimulation (%) | $d_z$ |
| --- | --- | ---: | ---: | ---: |
| Label-preserving masks | broad | 20.5 | 45.8 | +2.08 |
| Label-preserving masks | middle | 3.9 | 7.1 | +1.35 |
| Label-preserving masks | fine | 4.2 | 7.3 | +1.62 |
| Label-preserving masks | all (residual) | 9.9 | 22.1 | +1.86 |
| DeepPrep masks | broad | 19.2 | 29.9 | +0.83 |
| DeepPrep masks | middle | 4.5 | 6.5 | +0.79 |
| DeepPrep masks | fine | 4.6 | 6.5 | +0.89 |
| DeepPrep masks | all (residual) | 9.7 | 15.5 | +0.91 |

##### S2.6 Pulse-locked responses

###### S2.6.1 Properties, verification and calibration of the shift test

Three properties of the common-shift test were examined directly. First, the overlap between shifted and original designs: because the 68 pulses are dense, 94–100% of the pulses of every shifted schedule with a circular shift of at least 11 frames fell within 24 s after an original pulse (median 97%), so the shifted placements are not free of the responses to other pulses. The primary-window regressors of the shifted designs correlated weakly with the original one ($r$ from $-0.26$ to $0.34$; median 0.07), and the largest canonical correlation between the shifted and original 11-column FIR blocks was

0.34–0.60, against 0.98–1.00 for shifts of fewer than 11 frames. Second, the sensitivity of the result to the permitted shifts: the tilt response was more extreme than every permitted shift when the minimum shift was 5, 11, 15, 20 or 30 frames and when only shifts with weakly correlated designs were permitted; with all 166 shifts, including those of one to four frames, two shifts were at least as extreme ($p = 0.018$). Table S19 gives the results for each set of permitted shifts. Third, the implementation: group responses recomputed from the run-level fits equalled the stored values exactly, the $p$ values recomputed with the formula of the Methods equalled the reported ones, and the implemented $p$ function matched the formula in 2,000 random test cases.

On 500 null datasets built from the resting runs, which keep each run's spectrum, the spatial covariance and any structure shared across runs but contain no pulses, the common-shift test rejected the null hypothesis at $p < 0.05$ in 5.2% of datasets for tilt (95% CI 3.4–7.5%), 3.6% for phase alignment (2.1–5.6%) and 0% for dispersion (0–0.7%) (Figure S12). For tilt, the upper bound narrowly exceeded the tolerance of 7% set before the analysis. A run-wise rotation, in which every run receives its own shift, rejected the null hypothesis for dispersion in 47.8% of datasets. When a response of the observed size and time course was added at the schedule, the common-shift test detected it in 51.6% of datasets; this rate is conditional on that response and null model and is not an estimate of the probability that the result would replicate. Table S20 gives the rejection rates for each coordinate and test.

**Table S19:** Sensitivity of the common-shift test to the permitted set of shifts. Shifts: number of permitted shifts; $z$, deviation of the observed whole-cortex response from the mean of the permitted shifts in units of their SD; $p$, two-sided common-shift $p$ for the whole cortex, far parcels and near minus far (tilt) and for the whole-cortex phase alignment and dispersion; last column, smallest attainable $p$. Design $r$: correlation between the shifted and original primary-window regressors.

| | | Tilt | | | | $C_\phi$ | | $\widetilde{D}$ | |
| --- | --- | --- | --- | --- | --- | --- | --- | --- | --- |
| Permitted shifts | Shifts | $z$ | $p$ | $p$, far | $p$, near–far | $z$ | $p$ | $p$ | min. $p$ |
| all shifts ($\geq$1 frame) | 166 | +3.0 | 0.018 | 0.018 | 0.006 | −2.3 | 0.066 | 0.78 | 0.006 |
| $\geq$5 frames (12 s) | 158 | +3.6 | 0.006 | 0.006 | 0.006 | −2.8 | 0.044 | 0.72 | 0.006 |
| $\geq$11 frames (26.4 s; primary) | 146 | +3.9 | 0.007 | 0.007 | 0.007 | −3.8 | 0.007 | 0.71 | 0.007 |
| $\geq$15 frames (36 s) | 138 | +4.0 | 0.007 | 0.007 | 0.007 | −3.8 | 0.007 | 0.69 | 0.007 |
| $\geq$20 frames (48 s) | 128 | +4.5 | 0.008 | 0.008 | 0.008 | −3.7 | 0.008 | 0.64 | 0.008 |
| $\geq$30 frames (72 s) | 108 | +4.7 | 0.009 | 0.009 | 0.009 | −3.8 | 0.009 | 0.58 | 0.009 |
| primary set, design $r < 0.1$ | 81 | +3.7 | 0.012 | 0.012 | 0.012 | −3.6 | 0.012 | 0.52 | 0.012 |
| primary set, design $r$ below median | 73 | +4.1 | 0.014 | 0.014 | 0.014 | −3.5 | 0.014 | 0.50 | 0.014 |

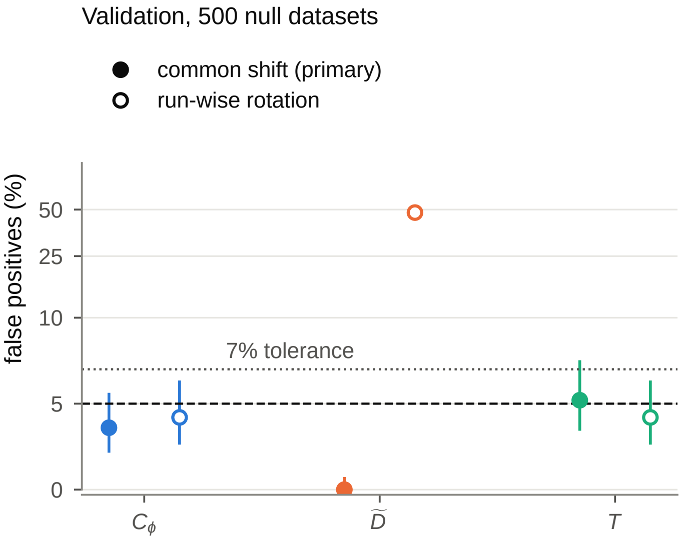


**Figure S12:** Validation of the common-shift test. False-positive rates at $p < 0.05$ in 500 null datasets built from the matched resting runs, for the common-shift test (filled) and a run-wise rotation (open), with 95% binomial intervals (symmetric-log axis); dashed, nominal 5%; dotted, the 7% tolerance set before the analysis. With a response of the observed size added at the schedule, the common-shift test detected it in 52% of these datasets.

**Table S20:** Validation of the schedule tests on 500 null datasets built from the matched resting runs: rejections at $p < 0.05$ for the true schedule placement, with 95% binomial intervals. Last row: power for the observed tilt response.

| Coordinate | Test | Rejections | Rate (%) | 95% CI |
|---|---|---:|---:|---:|
| $C_\phi$ | common shift | 18/500 | 3.6 | [2.1, 5.6] |
| $C_\phi$ | run-wise rotation | 21/500 | 4.2 | [2.6, 6.3] |
| $\widetilde{D}$ | common shift | 0/500 | 0.0 | [0.0, 0.7] |
| $\widetilde{D}$ | run-wise rotation | 239/500 | 47.8 | [43.3, 52.3] |
| $T$ | common shift | 26/500 | 5.2 | [3.4, 7.5] |
| $T$ | run-wise rotation | 21/500 | 4.2 | [2.6, 6.3] |
| $T$ | common shift, observed tilt response injected (power) | 258/500 | 51.6 | – |

##### S2.6.2 Timing and motion

In an extended FIR model that included four lags before the pulse, the tilt response in the primary window was $z = 3.7$ relative to the shifted schedules (main Figure 7E). Tilt was within the empirical range of the shifted schedules before the pulse ($z \leq 1.3$), rose from the first post-pulse volume and peaked at 9.6 s ($z = 3.6$). With the first post-pulse volume interpolated and excluded, the primary-window response was similar ($z = 3.8$). A history-only estimator, which uses only the current and preceding frames in the temporal estimation step, gave weaker evidence ($z = 1.7$, $p = 0.10$ in the primary window; $z = 2.4$ to $2.5$ at 14–17 s). In simulations of a response that begins strictly after each pulse, all three estimators placed the response in the primary window, the history-only estimator with about half the sensitivity of the zero-phase estimator (fine-scale pattern: $t = 10.1$, 8.8 and 4.9 for the zero-phase, censored and history-only estimators), and none produced a rise before the pulse (Figure S13). The estimator without the first post-pulse volume showed a tilt elevation in the frame before the pulse ($z = 3.0$) that was not reproduced by the tested post-pulse simulations, so the onset of the response is not interpreted at the resolution of single frames. The response estimates persisted with and without motion covariates ($z = 3.9$ and $3.6$). In the primary window, the tested motion summaries showed no significant association with the schedule (framewise displacement $z = -0.38$, $p = 0.71$; DVARS $z = -1.16$, $p = 0.25$), although averaged over all lags both were slightly lower than for the shifted schedules ($z = -3.5$ and $-2.4$). Table S21 gives the observed and simulated responses in three windows.

Phase alignment also differed from the shifted schedules in the primary window ($z = -3.8$, $q = 0.012$; near minus far, $q = 0.041$). In the extended model, however, this difference was already present before the pulse ($z = -3.8$ at $-4.8$ to $-2.4$ s, against $-3.4$ in the primary window), and it was not detected with the history-only estimator ($z = -1.8$, $p = 0.08$) or without the first post-pulse volume ($z = -1.4$, $p = 0.17$). This sensitivity to the estimator makes a contribution from an artefact in the first post-pulse volume, spread in time by zero-phase filtering, a plausible explanation, and phase-alignment and dispersion responses are not interpreted.

**Table S21:** Response timing. Observed: $z$ of the whole-cortex response relative to the shifted schedules in three windows, for three estimators. Simulated: $t$ across participants of the response to a strictly post-pulse haemodynamic response with a fine-scale pattern, injected into resting runs, in the same windows.

| | | Observed $z$ | | | Simulated $t$ | | |
|---|---|---|---|---|---|---|---|
| Coordinate | Estimator | before pulse | 0–2.4 s | 4.8–12 s | before pulse | 0–2.4 s | 4.8–12 s |
| $T$ | zero-phase | +1.1 | +2.4 | +3.7 | −9.7 | +5.5 | +10.1 |
| $T$ | history-only | +1.1 | +1.7 | +1.7 | −12.2 | −4.7 | +4.9 |
| $T$ | post-pulse volume removed | +3.1 | +3.6 | +3.8 | −4.0 | −9.6 | +8.8 |
| $C_\phi$ | zero-phase | −3.8 | −4.2 | −3.4 | +2.5 | −1.1 | −4.0 |
| $C_\phi$ | history-only | +0.4 | −1.7 | −1.8 | +3.1 | −1.7 | −1.8 |
| $C_\phi$ | post-pulse volume removed | −1.4 | −0.8 | −1.4 | +2.3 | +0.7 | −1.6 |

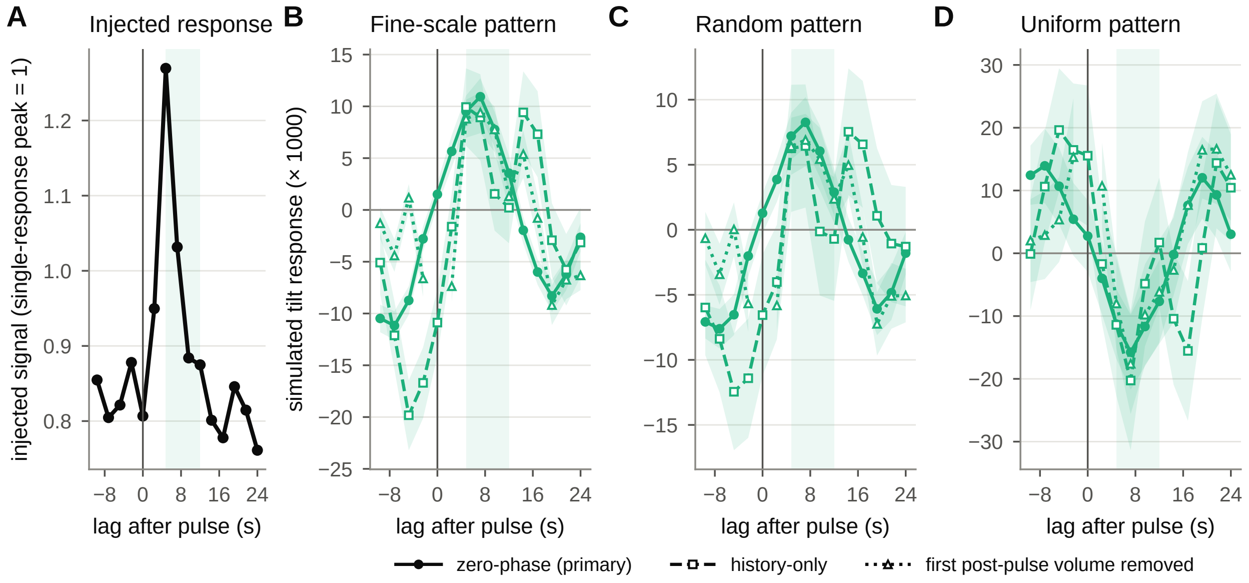


**Figure S13:** Where three estimators place a response that begins after the pulse. (A) The injected signal at each lag (mean over pulses; overlapping responses sum). (B–D) Simulated tilt response (mean over participants with 95% CI, $\times 1000$) for a fine-scale, random and uniform spatial pattern, estimated with the zero-phase estimator (primary), the history-only estimator and the zero-phase estimator with the first post-pulse volume removed. Shaded, primary window. All three estimators place the response in the primary window, and none produces a rise before the pulse for a pattern that raises tilt.

##### S2.6.3 Scale-resolved pulse-locked responses

To see which scales carry the pulse-locked tilt increase, the response was computed for the log amplitude of each scale and for the phase agreement of each pair of scales (main Figure 7F; Table S22). Recomputed in this way, tilt reproduced the primary response (excess 0.0086, $z = 4.1$; without the first post-pulse volume, 0.0110, $z = 4.5$). Individual scale-amplitude tests did not detect a response: relative to the shifted schedules, fine-scale amplitude rose by 0.0083 ($z = 1.6$, $p = 0.12$), middle-scale amplitude by 0.0061 ($z = 1.0$) and broad-scale amplitude fell by 0.0039 ($z = -0.8$); without the first post-pulse volume, the fine- and middle-scale increases were larger (0.0151 and 0.0127) and the broad-scale change vanished ($-0.0004$). Because tilt is a log-ratio, amplitude fluctuations shared by all scales of a parcel cancel in it but add variance to each scale's log amplitude, consistent with tilt detecting a change that the individual scale-amplitude tests did not. Phase agreement between the broad and fine scales decreased after the pulses with the zero-phase estimator ($z = -3.0$, $q = 0.041$) but not without the first post-pulse volume ($z = -1.1$, $p = 0.31$); this is the same estimator sensitivity as for phase alignment, and it is not interpreted. Tilt recomputed in this way differs slightly from the primary estimate because only frames eligible for all three coordinates were averaged.

**Table S22:** Scale-resolved pulse-locked responses (whole cortex; 146 participants, 1,329 runs). Excess: mean response at 4.8–12 s minus the mean of the 146 shifted schedules ($\times 1000$); $z$, in units of the standard deviation of the shifted schedules; $p$, common-shift test; $q$, BH within the six scale-resolved series of the primary estimator (family F22).

| | Zero-phase (primary) | | | | First post-pulse volume removed | | |
|---|---|---|---|---|---|---|---|
| Series | Excess | $z$ | $p$ | $q$ | Excess | $z$ | $p$ |
| Log amplitude, broad | −3.89 | −0.82 | 0.42 | 0.42 | −0.45 | −0.04 | 0.99 |
| Log amplitude, middle | +6.06 | +1.05 | 0.31 | 0.37 | +12.69 | +1.17 | 0.29 |
| Log amplitude, fine | +8.33 | +1.59 | 0.12 | 0.23 | +15.13 | +1.63 | 0.14 |
| Phase agreement, broad–middle | −0.46 | −1.46 | 0.16 | 0.23 | −0.25 | −0.75 | 0.44 |
| Phase agreement, broad–fine | −0.54 | −2.97 | 0.007 | 0.041 | −0.23 | −1.14 | 0.31 |
| Phase agreement, middle–fine | −0.23 | −1.41 | 0.12 | 0.23 | −0.13 | −0.66 | 0.52 |
| Tilt | +8.64 | +4.07 | 0.007 | – | +11.01 | +4.48 | 0.007 |

###### S2.6.4 Lag-weighted FIR magnitude comparison

The pulse-locked tilt response was compared with the rest–stimulation difference in whole-cortex tilt in the same 145 participants (Table S23). In the primary window, the response exceeded the shifted schedules by 0.0097, which is 16% (95% interval 9–30%) of the unadjusted rest–stimulation tilt difference (0.062). The lag-weighted FIR magnitude, in which the excess response at every lag is weighted by the fraction of frames that carry that lag and summed, was 0.029, or 47% (25–89%) of the rest–stimulation difference. This quantity is a descriptive scaling of the FIR response, not an estimate of the contribution of the pulses to the mean of a run: the excess is measured relative to shifted placements that themselves overlap responses to other pulses, and the FIR model does not establish how the responses combine in the run mean. Across participants, the lag-weighted magnitude was not associated with the individual rest–stimulation tilt difference (Spearman $\rho = -0.10$, 95% interval $-0.26$ to 0.06). The scale profiles also differed: the pulse-locked tilt increase leaned toward higher amplitude at finer scales, without a broad-scale decrease, whereas the part of the rest–stimulation difference that was robust to tSNR adjustment was a broad-scale decrease. The estimated magnitude was therefore comparable to part of the acquisition contrast, but the comparison is descriptive and exploratory.

The lag-weighted magnitude weights the excess FIR response at each lag (true schedule minus the mean of the 146 shifted schedules) by the fraction of the 167 frames that carry that lag in the shared schedule (0.395–0.407 per lag) and sums over lags. The rest–stimulation difference is the unadjusted difference of whole-cortex coordinate means. Phase-alignment responses are not interpreted (main text), and for dispersion the rest–stimulation difference is close to zero, so its ratios are not defined in practice.

**Table S23:** Lag-weighted FIR magnitude comparison of the pulse-locked response with the rest–stimulation difference (whole cortex; 145 participants; $\times 1000$). Window excess: mean response at 4.8–12 s minus the mean of the shifted schedules. Lag-weighted: excess FIR response weighted by the fraction of frames that carry each lag and summed, a descriptive scaling rather than a contribution to the mean of a run. Ratios: group mean divided by the unadjusted rest–stimulation difference (%, with 95% participant-bootstrap intervals). $\rho$: Spearman correlation across participants between the lag-weighted magnitude and the rest–stimulation difference, with 95% bootstrap interval.

| Coordinate | Window excess | Lag-weighted | Rest–stimulation | Ratio, window (%) | Ratio, lag-weighted (%) | $\rho$ |
|---|---|---|---|---|---|---|
| $C_\phi$ | −0.4 | −1.7 | −3.6 | 11 [2, 25] | 47 [23, 90] | −0.01 [−0.17, 0.14] |
| $\widetilde{D}$ | −0.9 | −4.8 | +3.7 | – | – | −0.09 [−0.26, 0.09] |
| $T$ | +9.7 | +29.0 | +62.1 | 16 [9, 30] | 47 [25, 89] | −0.10 [−0.26, 0.06] |

#### S2.7 Target specificity and clinical groups

##### S2.7.1 Pulse-locked responses by target

The pulse-locked response was present across the cortex. We next asked whether any part of it, or of the state of the stimulation runs, could be assigned to the stimulated target. Specificity of the tilt response to the stimulated target was not established (main Figure 8). Near-minus-far responses for a participant's own target did not differ detectably from those for their other targets (target swap, $p = 0.18$). When all targets were modelled jointly with participant fixed effects, the pulse-locked responses did not differ among the eleven targets in the target neighbourhood, in the whole cortex or near minus far ($p \geq 0.13$ for every coordinate; Table S24). Within the same participant and neighbourhood, the tilt response was nominally larger when the neighbourhood's own target was stimulated than when other targets were ($+0.0043$, 95% CI $[0.0010, 0.0076]$, $p = 0.010$), but this contrast did not survive correction within the twelve repeated-measures target tests ($q = 0.12$). It also depended on the first post-pulse volume (Figure S14): in the extended FIR model, the contrast was $+0.0042$ ($[0.0010, 0.0075]$) with the zero-phase estimator and $0.0000$ ($[-0.0032, 0.0032]$, $p = 0.98$) without the first post-pulse volume, an estimator that retained most of the sensitivity to a simulated post-pulse response, and the history-only estimator did not detect it in the primary window ($p = 0.56$). Because the coil lies over the target, a local contribution from the first post-pulse volume is a plausible explanation of this pattern, and it does not provide evidence of target-specific stimulation. In the neighbourhoods of individual targets, the tilt response exceeded the shifted schedules at five of eleven targets (right anterior and posterior middle frontal gyrus, frontal eye field, pre-supplementary motor area and inferior parietal lobule; $q = 0.049$), and the local excess over each run's shifted baseline was significant at four of them (main Figure 8B; Table S26). No individual parcel showed a significant local excess.

With the zero-phase estimator, the own-target contrast was not detected before the pulse and peaked at 9.6 s. It was not detected at any lag when the first post-pulse volume was removed. The largest single-lag estimates of the history-only estimator fell at 12 and 14.4 s ($t = 2.3$ and 1.8, uncorrected); Table S25 and Figure S14 give the timing in full.

**Table S24:** Repeated-measures tests of target specificity of the pulse-locked response (excess over each run's shifted baseline in the primary window; participant fixed effects, FD and DVARS covariates, cluster-robust inference). Differences among the eleven targets: Wald $F$ test of the target coefficients. Own target minus other targets: difference between a neighbourhood's response when its own target was stimulated and the same participant's response in that neighbourhood when other targets were stimulated ($\times 1000$, 95% CI). $q$: BH within the 12 tests (family F20).

| Response | Coordinate | Statistic | Estimate [95% CI] | $p$ | $q$ |
| --- | --- | ---: | ---: | ---: | ---: |
| *Differences among the eleven targets* | | | | | |
| Target neighbourhood | $C_\phi$ | $F_{10,145} = 1.02$ | – | 0.43 | 0.83 |
| | $\widetilde{D}$ | $F_{10,145} = 0.68$ | – | 0.74 | 0.91 |
| | $T$ | $F_{10,145} = 1.22$ | – | 0.28 | 0.83 |
| Whole cortex | $C_\phi$ | $F_{10,145} = 0.66$ | – | 0.76 | 0.91 |
| | $\widetilde{D}$ | $F_{10,145} = 0.78$ | – | 0.65 | 0.91 |
| | $T$ | $F_{10,145} = 0.50$ | – | 0.89 | 0.91 |
| Near minus far | $C_\phi$ | $F_{10,145} = 1.04$ | – | 0.42 | 0.83 |
| | $\widetilde{D}$ | $F_{10,145} = 0.46$ | – | 0.91 | 0.91 |
| | $T$ | $F_{10,145} = 1.55$ | – | 0.13 | 0.76 |
| *Own target minus other targets, same neighbourhood* | | | | | |
| Target neighbourhoods | $C_\phi$ | $t = -0.70$ | −0.9 [−3.2, 1.5] | 0.48 | 0.83 |
| | $\widetilde{D}$ | $t = 1.13$ | +0.8 [−0.6, 2.2] | 0.26 | 0.83 |
| | $T$ | $t = 2.58$ | +4.3 [1.0, 7.6] | 0.010 | 0.12 |

**Table S25:** Timing of the own-target contrast in the extended FIR model for three estimators of the coordinate series. Tilt: own target minus other targets ($\times 1000$, 95% CI) and $p$; $C_\phi$, $\widetilde{D}$: $p$ of the same contrast. None of the 27 tests survived correction (family F21).

| Estimator | Window | $T$, estimate [95% CI] | $T$ $p$ | $C_\phi$ $p$ | $\widetilde{D}$ $p$ |
| --- | --- | ---: | ---: | ---: | ---: |
| Zero-phase (primary) | before pulse | +1.3 [−2.1, 4.7] | 0.46 | 0.47 | 0.61 |
| | 0–2.4 s | +1.6 [−2.1, 5.3] | 0.40 | 0.70 | 0.37 |
| | 4.8–12 s | +4.2 [1.0, 7.5] | 0.011 | 0.76 | 0.28 |
| First post-pulse volume removed | before pulse | −1.4 [−5.7, 2.8] | 0.51 | 0.97 | 0.72 |
| | 0–2.4 s | +2.7 [−2.2, 7.5] | 0.28 | 1.00 | 0.18 |
| | 4.8–12 s | 0.0 [−3.2, 3.2] | 0.98 | 0.65 | 0.95 |
| History-only | before pulse | −0.1 [−5.6, 5.4] | 0.96 | 0.23 | 0.096 |
| | 0–2.4 s | −0.2 [−5.2, 4.8] | 0.94 | 0.48 | 0.62 |
| | 4.8–12 s | +1.1 [−2.7, 5.0] | 0.56 | 0.57 | 0.67 |

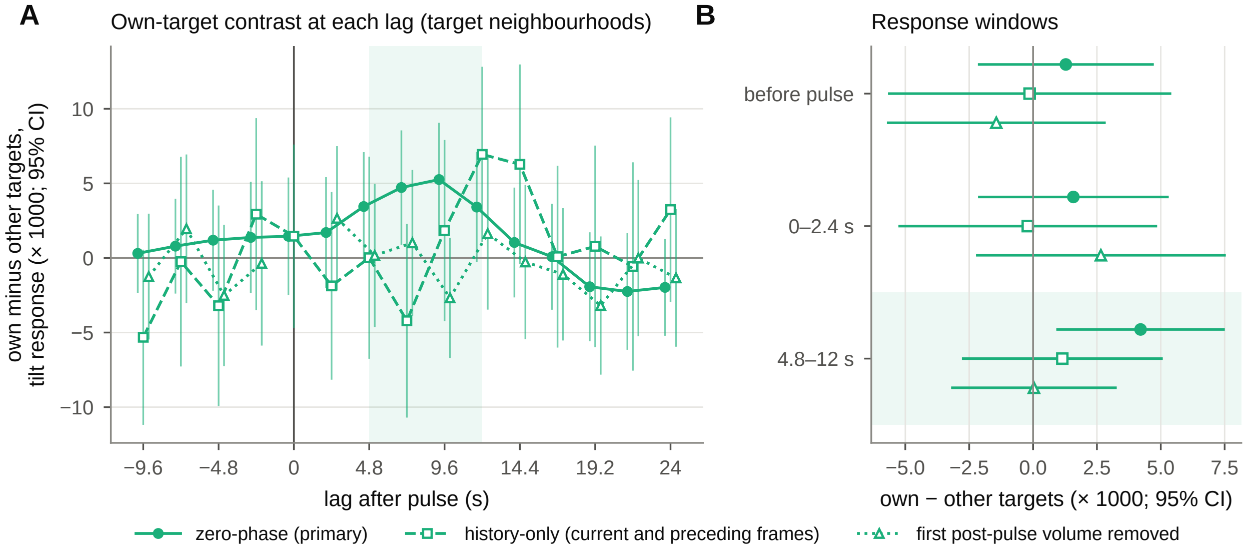


**Figure S14:** Own-target contrast of the pulse-locked tilt response for three estimators of the coordinate series. (A) Response of a target neighbourhood when its own target was stimulated minus the same participant's response in that neighbourhood when other targets were stimulated, at each lag of the extended FIR model (95% CIs; symbols offset horizontally for legibility). (B) The same contrast in three windows. Shaded, primary window. The contrast seen with the zero-phase estimator is absent when the first post-pulse volume is removed.

**Table S26:** Tilt responses in the neighbourhood of each target. Shifted-schedule test: mean response at 4.8–12 s, $p$ against the 146 shifts and $q$ within the per-target family. Local excess: mean excess over each run's shifted baseline, one-sample $t$ and $q$ across the 55 neighbourhood tests.

| | | Shifted-schedule test | | | Local excess | | |
| --- | --- | --- | --- | --- | --- | --- | --- |
| Target | $n$ | Response | $p$ | $q$ | Excess | $t$ | $q$ |
| R-FP | 113 | 0.0019 | 0.64 | 0.93 | 0.0030 | 0.44 | 0.83 |
| L-FP | 106 | 0.0109 | 0.19 | 0.49 | 0.0098 | 1.27 | 0.47 |
| R-aMFG | 128 | 0.0216 | 0.007 | 0.049 | 0.0210 | 2.69 | 0.064 |
| L-aMFG | 126 | 0.0161 | 0.13 | 0.39 | 0.0129 | 1.41 | 0.44 |
| R-pMFG | 127 | 0.0247 | 0.007 | 0.049 | 0.0280 | 4.01 | 0.006 |
| L-pMFG | 128 | 0.0107 | 0.11 | 0.36 | 0.0100 | 1.43 | 0.44 |
| R-IFJ | 125 | 0.0184 | 0.061 | 0.24 | 0.0137 | 2.01 | 0.18 |
| R-FEF | 130 | 0.0212 | 0.007 | 0.049 | 0.0212 | 3.42 | 0.016 |
| R-preSMA | 112 | 0.0279 | 0.007 | 0.049 | 0.0244 | 3.49 | 0.016 |
| R-M1 | 129 | 0.0129 | 0.061 | 0.24 | 0.0117 | 1.58 | 0.37 |
| R-IPL | 100 | 0.0221 | 0.007 | 0.049 | 0.0192 | 3.04 | 0.033 |

##### S2.7.2 Whole-run state by target

Within participants, the state of the stimulation runs differed between targets, but these differences carried the imprint of the coil position. In repeated-measures models with participant fixed effects, the whole-cortex means of all three coordinates differed among the eleven targets ($F_{10,144} = 2.5$–$5.1$, $q \leq 0.010$), and 116–177 of 200 parcels per coordinate differed with tSNR and image intensity as covariates (Table S27). These covariates adjust for the coil imprint only linearly, and the differences cannot be attributed to stimulation of the target. Across participants, rest–stimulation state maps carried little information about the target: target identity was decoded from seven-network state profiles of held-out participants slightly above chance (13.0%; chance 9.1%; $p = 0.024$), but not after adding tSNR and image intensity (10.6%, $p = 0.19$), and less well than from image intensity alone (33.0%), tSNR (22.4%) or residual standard deviation (16.7%), which carry the imprint of the coil position (main Figure 8D; Figure S15). Target-specific changes depended on distance from the target, but the distance coefficient for tilt became smaller with increasing adjustment for image properties: $-0.013$ ($[-0.016, -0.010]$) with motion covariates, $-0.009$ ($[-0.012, -0.007]$) with tSNR and intensity, $-0.005$ ($[-0.008, -0.002]$) with band amplitude and $-0.006$ ($[-0.011, -0.002]$) in intensity-stable parcels (main Figure 8E). For phase alignment and dispersion, the coefficients were close to zero with nonlinear adjustment and in intensity-stable parcels, whereas image intensity itself had a coefficient of $-0.048$ ($[-0.054, -0.042]$). In parcels more than 50 mm from the target, no association between target-specific change and tract connectivity to the target was detected, and the anatomical association did not differ from that with rewired or node-permuted connectivity (main Figure 8F). The state differed among targets in every network (Table S27). Figure S16 shows the target-specific network profiles, Figure S17 the locality of target-specific changes, and Figures S18–S28 the parcel contrasts for each target.

**Table S27:** Differences in the whole-run state among the eleven targets within participants (stimulation runs only; participant fixed effects, FD and DVARS covariates, cluster-robust inference). Cells: Wald $F_{10,144}$ statistic with $q$ (BH within the 48 tests, family F19) for the whole-cortex and network means of each coordinate, without and with each run's log tSNR and relative image intensity as covariates. Last row: parcels that differ (BH across the 600 parcel and coordinate tests of each model).

| | Motion covariates | | | + tSNR and intensity | | |
|---|---|---|---|---|---|---|
| Mean | $C_\phi$ | $\widetilde{D}$ | $T$ | $C_\phi$ | $\widetilde{D}$ | $T$ |
| Whole cortex | 2.5 (0.010) | 5.1 ($1.2 \times 10^{-5}$) | 4.0 ($1.4 \times 10^{-4}$) | 3.4 ($7.7 \times 10^{-4}$) | 4.9 ($1.8 \times 10^{-5}$) | 4.5 ($3.7 \times 10^{-5}$) |
| Visual | 3.5 ($5.5 \times 10^{-4}$) | 4.6 ($3.1 \times 10^{-5}$) | 3.2 (0.001) | 5.0 ($1.3 \times 10^{-5}$) | 4.4 ($5.0 \times 10^{-5}$) | 4.0 ($1.5 \times 10^{-4}$) |
| Somatomotor | 3.3 ($9.7 \times 10^{-4}$) | 3.7 ($3.1 \times 10^{-4}$) | 4.6 ($3.1 \times 10^{-5}$) | 3.0 (0.002) | 4.8 ($2.0 \times 10^{-5}$) | 5.6 ($3.8 \times 10^{-6}$) |
| Dorsal attention | 2.2 (0.022) | 3.5 ($5.4 \times 10^{-4}$) | 3.7 ($3.4 \times 10^{-4}$) | 2.0 (0.039) | 3.2 (0.001) | 4.2 ($7.7 \times 10^{-5}$) |
| Salience/ventral attention | 4.3 ($6.8 \times 10^{-5}$) | 3.9 ($1.9 \times 10^{-4}$) | 4.4 ($5.2 \times 10^{-5}$) | 3.7 ($3.1 \times 10^{-4}$) | 2.2 (0.020) | 3.3 (0.001) |
| Limbic | 2.7 (0.005) | 6.3 ($7.0 \times 10^{-7}$) | 4.5 ($3.5 \times 10^{-5}$) | 2.7 (0.006) | 6.8 ($1.8 \times 10^{-7}$) | 4.9 ($1.9 \times 10^{-5}$) |
| Control | 5.1 ($1.2 \times 10^{-5}$) | 4.8 ($2.0 \times 10^{-5}$) | 3.9 ($1.8 \times 10^{-4}$) | 5.4 ($4.7 \times 10^{-6}$) | 8.3 ($7.7 \times 10^{-9}$) | 7.6 ($3.0 \times 10^{-8}$) |
| Default | 2.3 (0.019) | 4.6 ($3.0 \times 10^{-5}$) | 3.9 ($1.9 \times 10^{-4}$) | 2.4 (0.014) | 5.6 ($3.8 \times 10^{-6}$) | 5.6 ($3.8 \times 10^{-6}$) |
| Parcels ($q < 0.05$, of 200) | 124 | 117 | 173 | 116 | 118 | 177 |

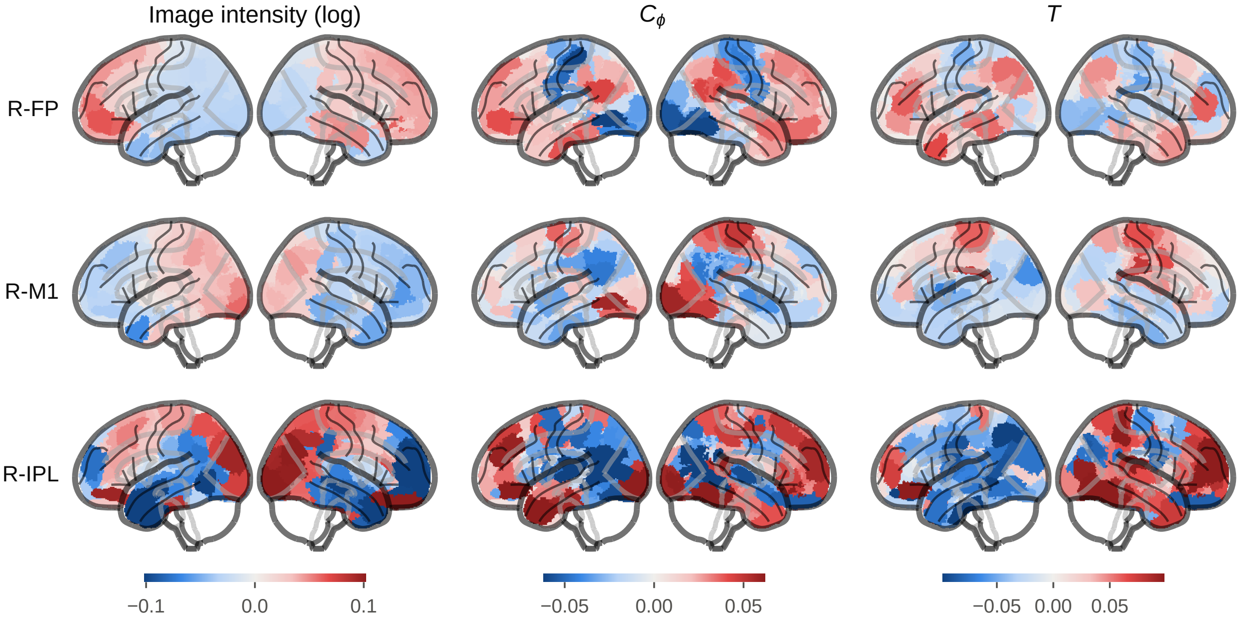


**Figure S15:** The imprint of the coil position on image properties and on the state.
Own-target-minus-other-target contrasts (participant means, after per-run whole-cortex centring) of relative log image intensity, phase alignment and tilt for three targets (right frontal pole, primary motor cortex and inferior parietal lobule); unthresholded, colour limits at the 98th percentile of absolute values.

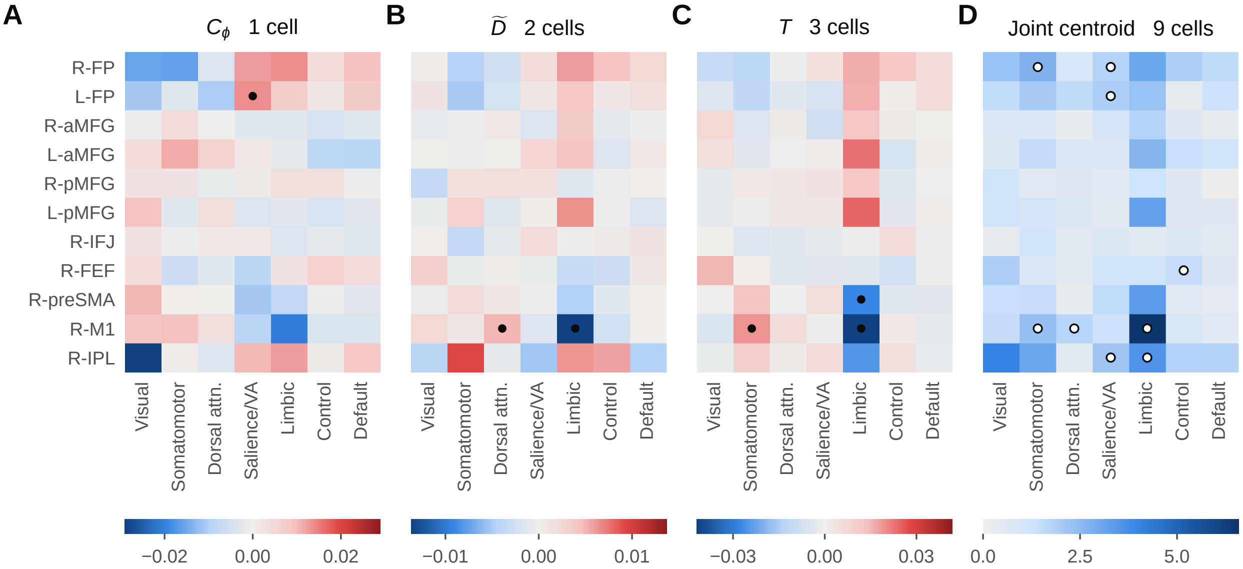


**Figure S16:** Target-specific network profiles of the state. Each cell is the own-target-minus-other-target contrast within session for one target (rows) and network (columns), adjusted for FD, DVARS and the network's relative tSNR and image intensity. (A–C) Single coordinates (dots, BH $q < 0.05$ across 231 tests). (D) Magnitude of the joint displacement (open dots, $q < 0.05$ across 77 multivariate tests). Titles give the number of surviving cells.

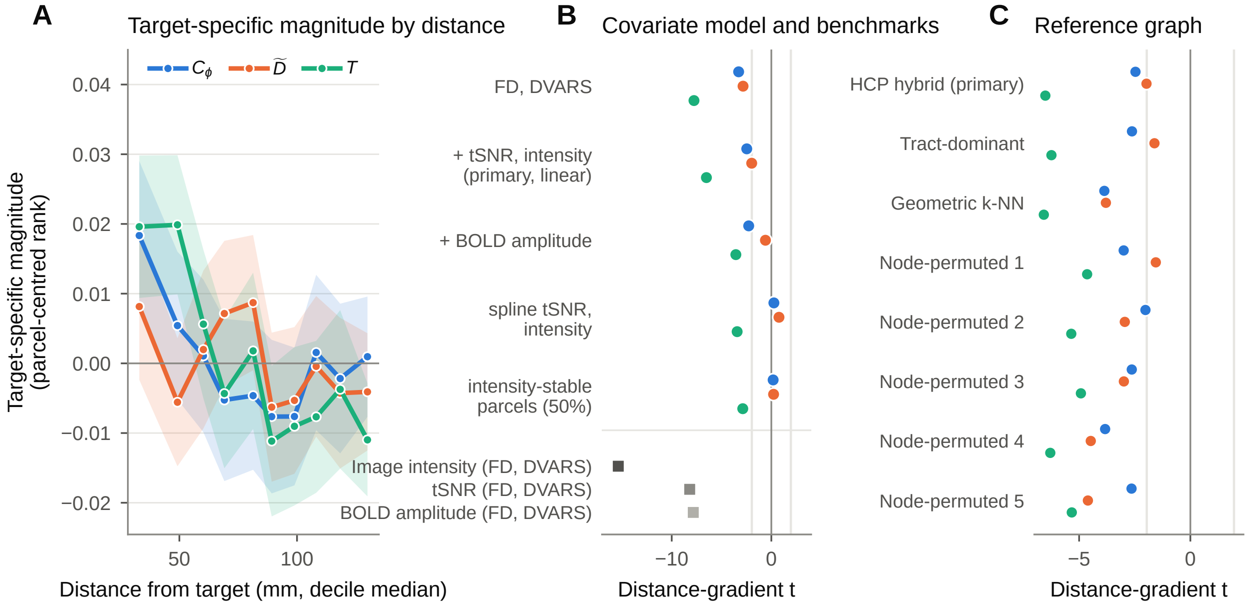


**Figure S17:** Locality of target-specific changes. (A) Magnitude of the target-specific change by distance decile from the target (participant means with 95% CIs). (B) Distance gradients ($t$; negative, larger near the target) under increasing adjustment for image properties, and for image intensity, tSNR and band amplitude analysed identically. (C) The same gradient on alternative structural graphs. Grey lines, $|t| = 1.96$.

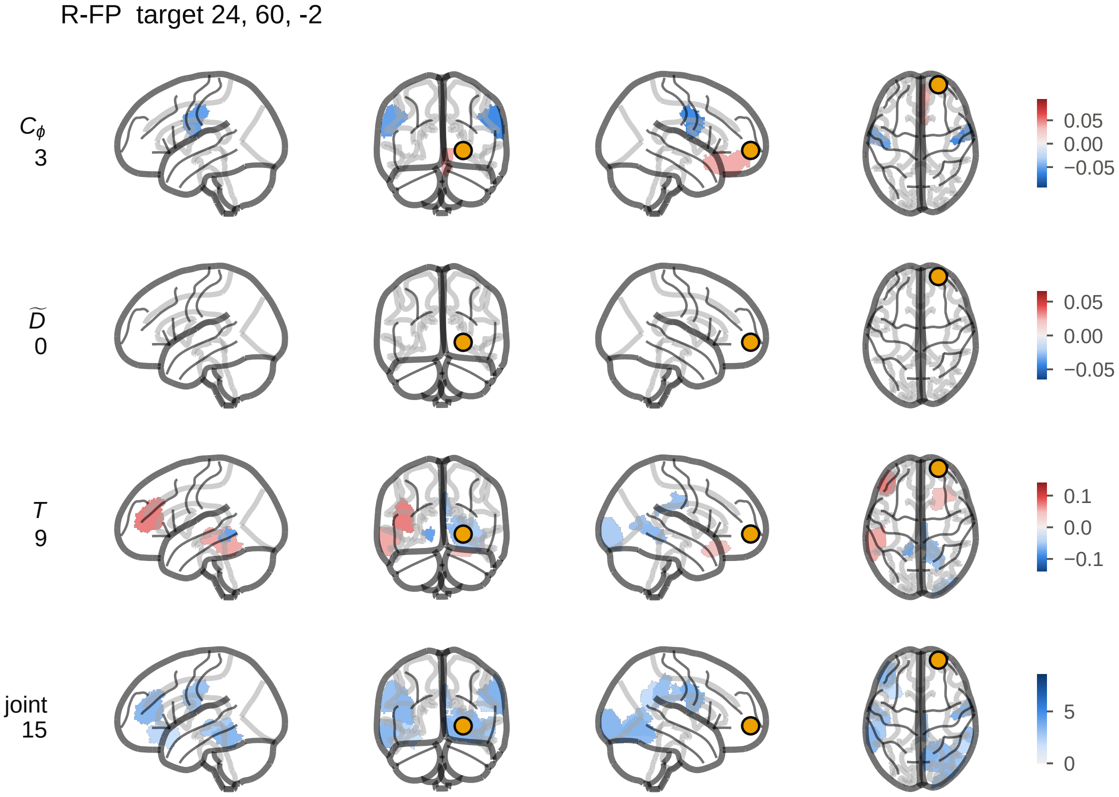



**Figure S18:** Target-specific parcel contrasts for the right frontal pole target (own target minus other targets, adjusted for FD, DVARS, tSNR and image intensity). Rows 1–3: phase alignment, dispersion and tilt where they survive BH correction across 6,600 target, parcel and coordinate tests (shared colour limits across targets). Row 4: magnitude of the joint displacement where the multivariate test survives BH correction across 2,200 tests. The yellow marker is the target; numbers give surviving parcels.

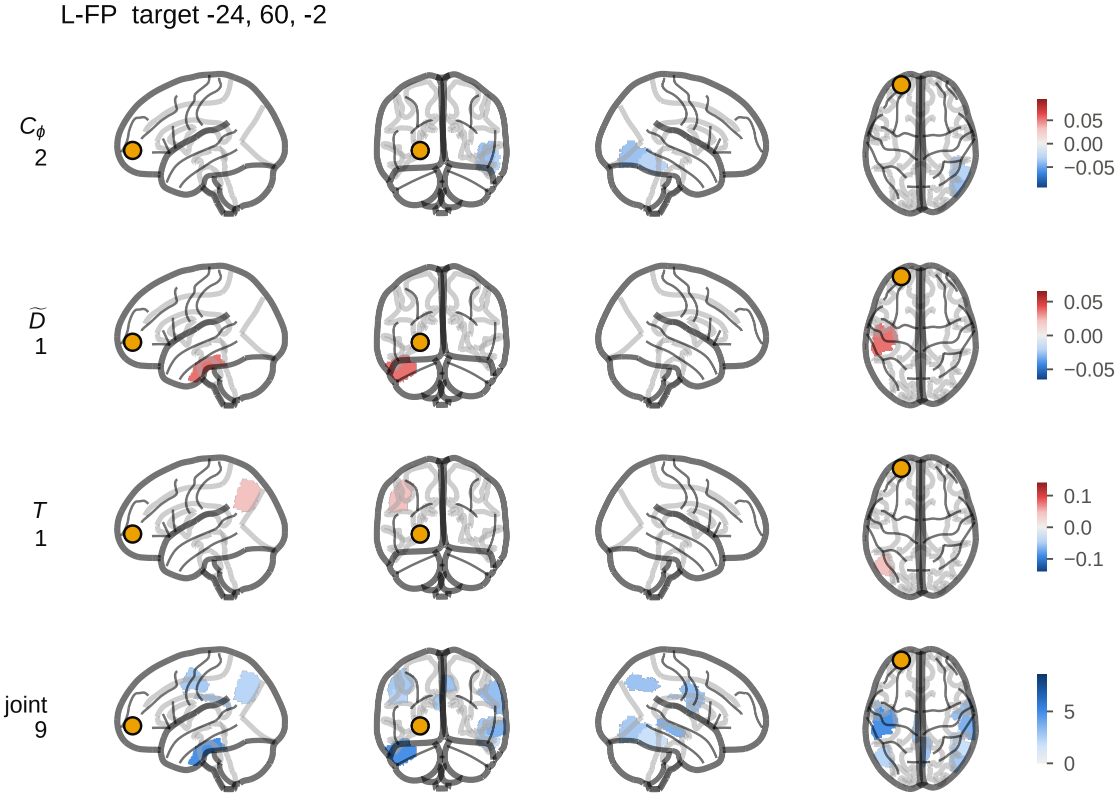


**Figure S19:** Target-specific parcel contrasts for the left frontal pole target (own target minus other targets, adjusted for FD, DVARS, tSNR and image intensity). Rows 1–3: phase alignment, dispersion and tilt where they survive BH correction across 6,600 target, parcel and coordinate tests (shared colour limits across targets). Row 4: magnitude of the joint displacement where the multivariate test survives BH correction across 2,200 tests. The yellow marker is the target; numbers give surviving parcels.

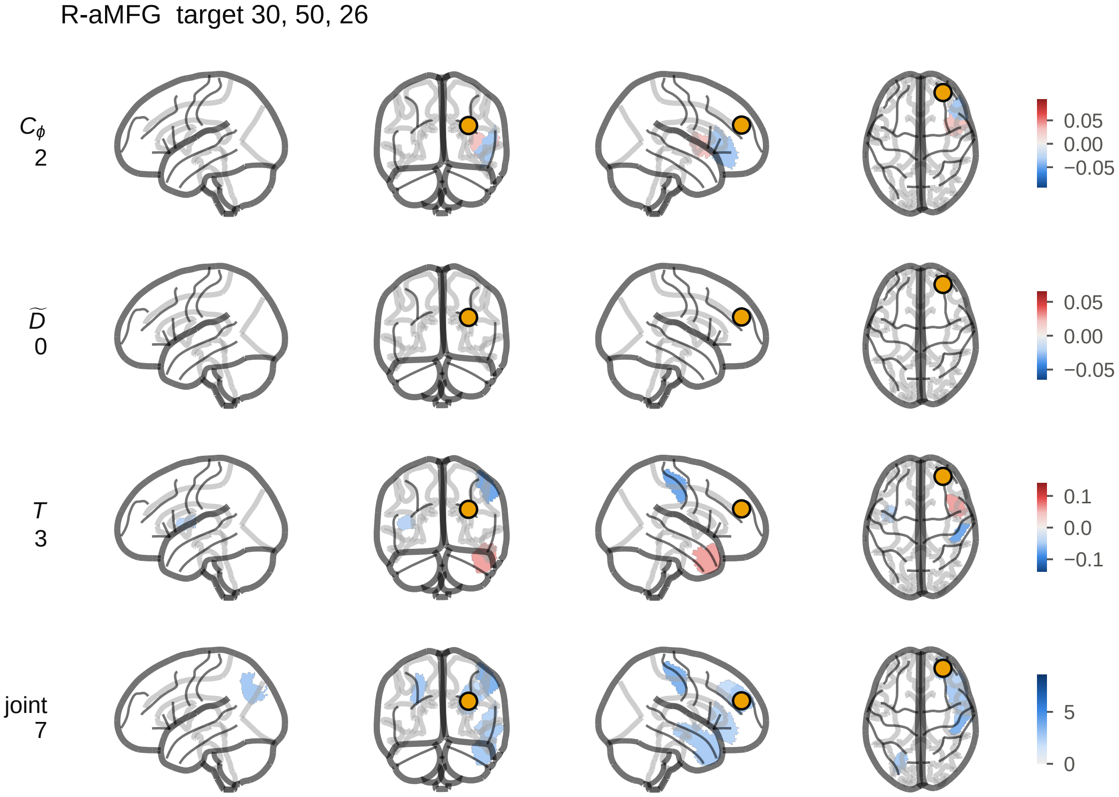



**Figure S20:** Target-specific parcel contrasts for the right anterior middle frontal gyrus target (own target minus other targets, adjusted for FD, DVARS, tSNR and image intensity). Rows 1–3: phase alignment, dispersion and tilt where they survive BH correction across 6,600 target, parcel and coordinate tests (shared colour limits across targets). Row 4: magnitude of the joint displacement where the multivariate test survives BH correction across 2,200 tests. The yellow marker is the target; numbers give surviving parcels.

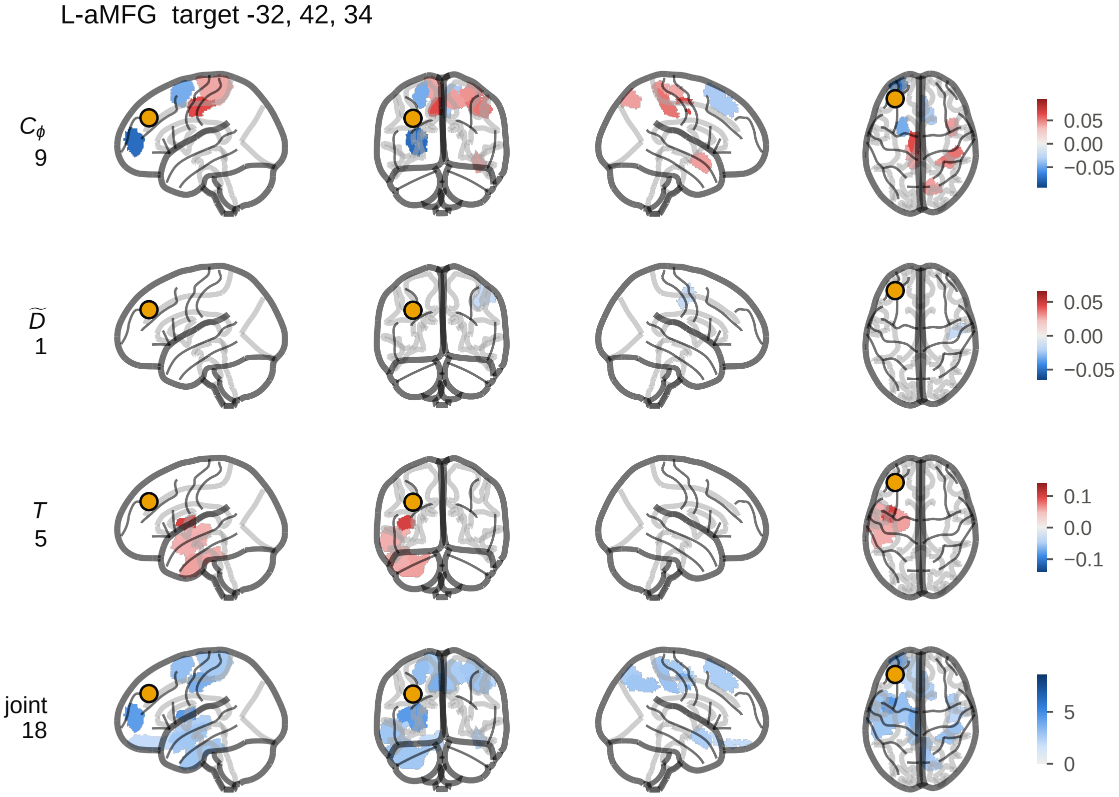



**Figure S21:** Target-specific parcel contrasts for the left anterior middle frontal gyrus target (own target minus other targets, adjusted for FD, DVARS, tSNR and image intensity). Rows 1–3: phase alignment, dispersion and tilt where they survive BH correction across 6,600 target, parcel and coordinate tests (shared colour limits across targets). Row 4: magnitude of the joint displacement where the multivariate test survives BH correction across 2,200 tests. The yellow marker is the target; numbers give surviving parcels.

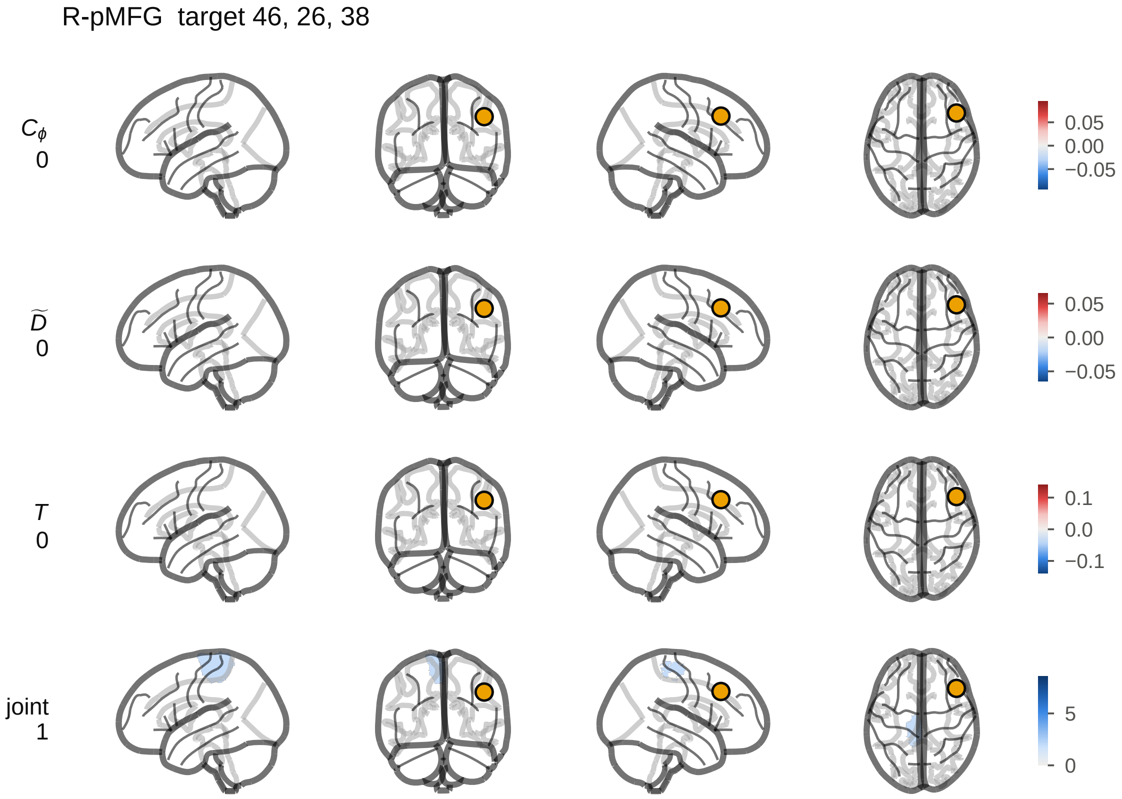


**Figure S22:** Target-specific parcel contrasts for the right posterior middle frontal gyrus target (own target minus other targets, adjusted for FD, DVARS, tSNR and image intensity). Rows 1–3: phase alignment, dispersion and tilt where they survive BH correction across 6,600 target, parcel and coordinate tests (shared colour limits across targets). Row 4: magnitude of the joint displacement where the multivariate test survives BH correction across 2,200 tests. The yellow marker is the target; numbers give surviving parcels.

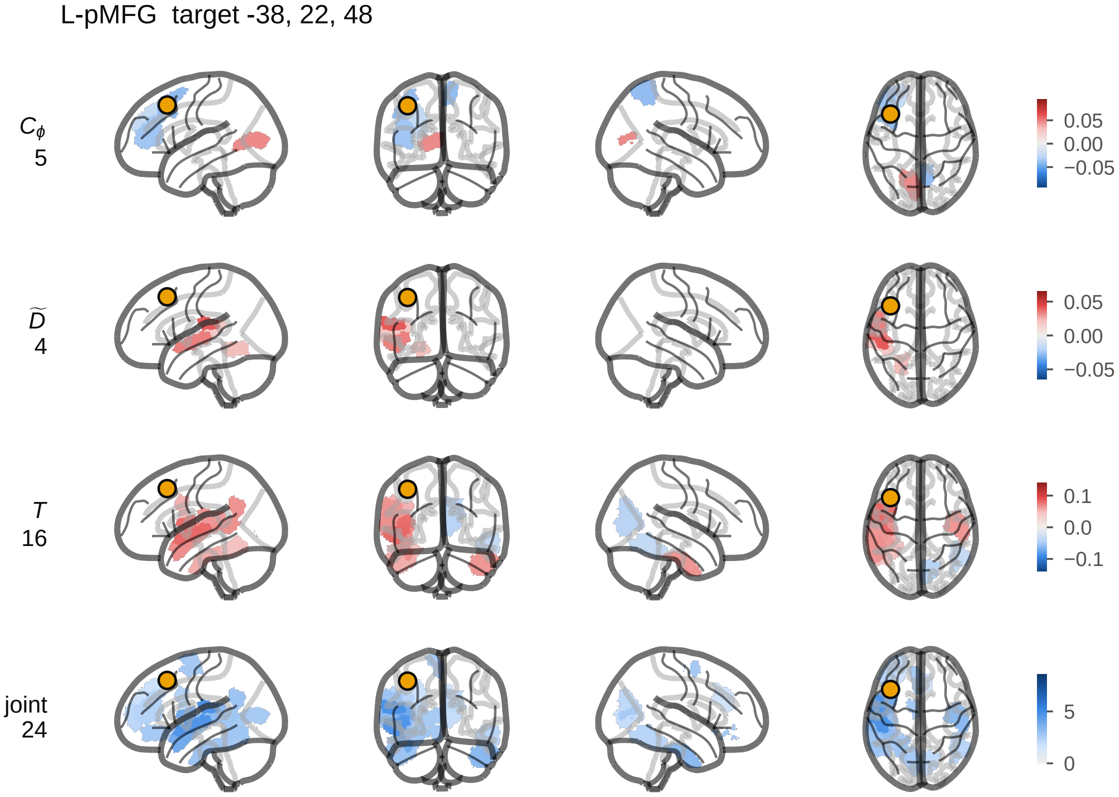



**Figure S23:** Target-specific parcel contrasts for the left posterior middle frontal gyrus target (own target minus other targets, adjusted for FD, DVARS, tSNR and image intensity). Rows 1–3: phase alignment, dispersion and tilt where they survive BH correction across 6,600 target, parcel and coordinate tests (shared colour limits across targets). Row 4: magnitude of the joint displacement where the multivariate test survives BH correction across 2,200 tests. The yellow marker is the target; numbers give surviving parcels.

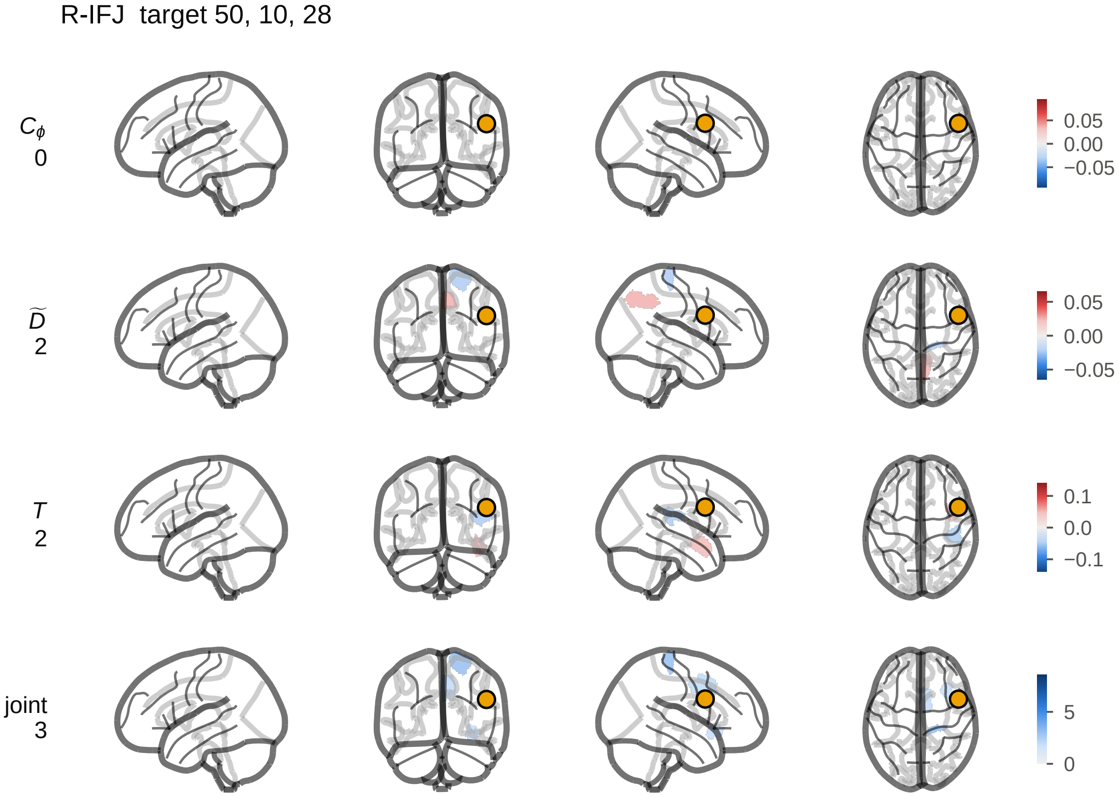


**Figure S24:** Target-specific parcel contrasts for the right inferior frontal junction target (own target minus other targets, adjusted for FD, DVARS, tSNR and image intensity). Rows 1–3: phase alignment, dispersion and tilt where they survive BH correction across 6,600 target, parcel and coordinate tests (shared colour limits across targets). Row 4: magnitude of the joint displacement where the multivariate test survives BH correction across 2,200 tests. The yellow marker is the target; numbers give surviving parcels.

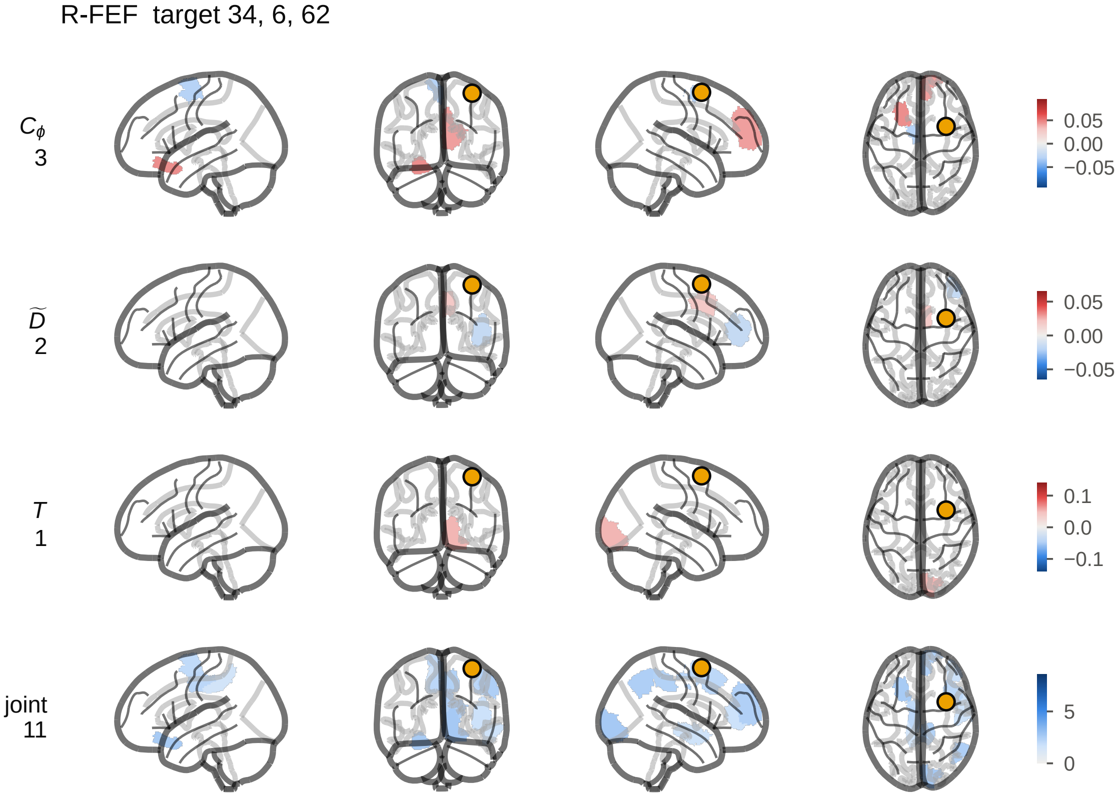


**Figure S25:** Target-specific parcel contrasts for the right frontal eye field target (own target minus other targets, adjusted for FD, DVARS, tSNR and image intensity). Rows 1–3: phase alignment, dispersion and tilt where they survive BH correction across 6,600 target, parcel and coordinate tests (shared colour limits across targets). Row 4: magnitude of the joint displacement where the multivariate test survives BH correction across 2,200 tests. The yellow marker is the target; numbers give surviving parcels.

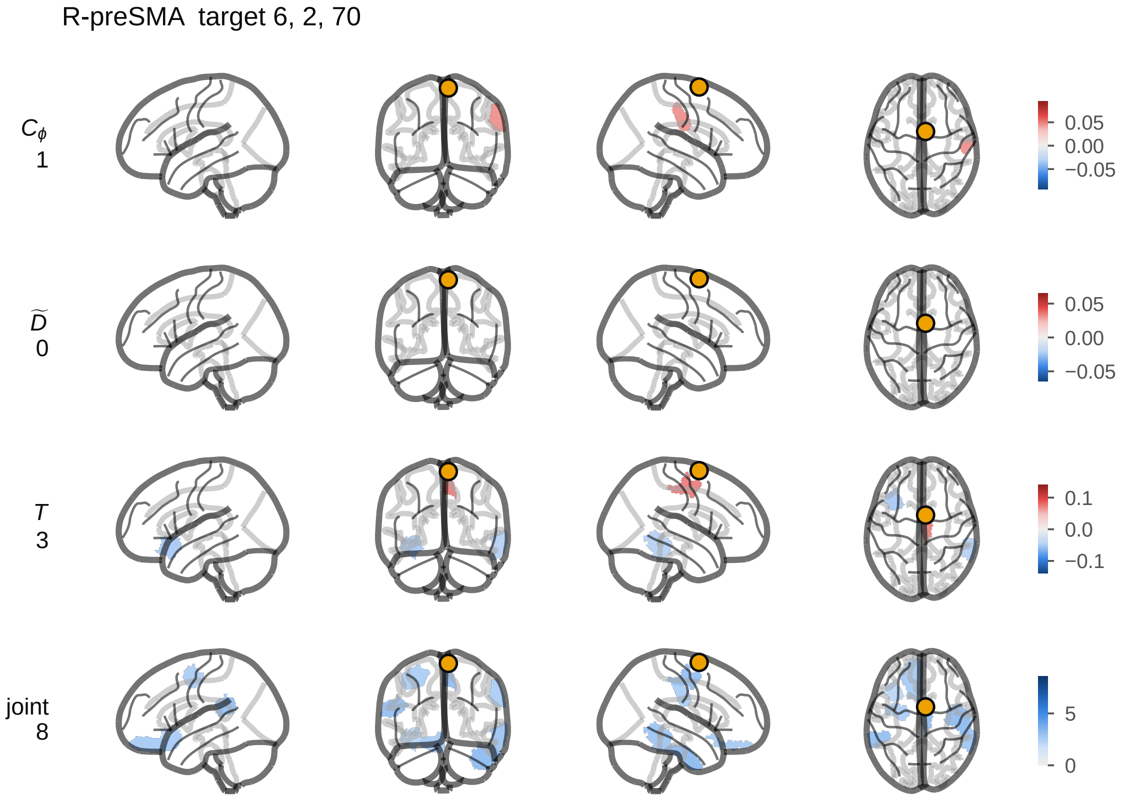


**Figure S26:** Target-specific parcel contrasts for the right pre-supplementary motor area target (own target minus other targets, adjusted for FD, DVARS, tSNR and image intensity). Rows 1–3: phase alignment, dispersion and tilt where they survive BH correction across 6,600 target, parcel and coordinate tests (shared colour limits across targets). Row 4: magnitude of the joint displacement where the multivariate test survives BH correction across 2,200 tests. The yellow marker is the target; numbers give surviving parcels.

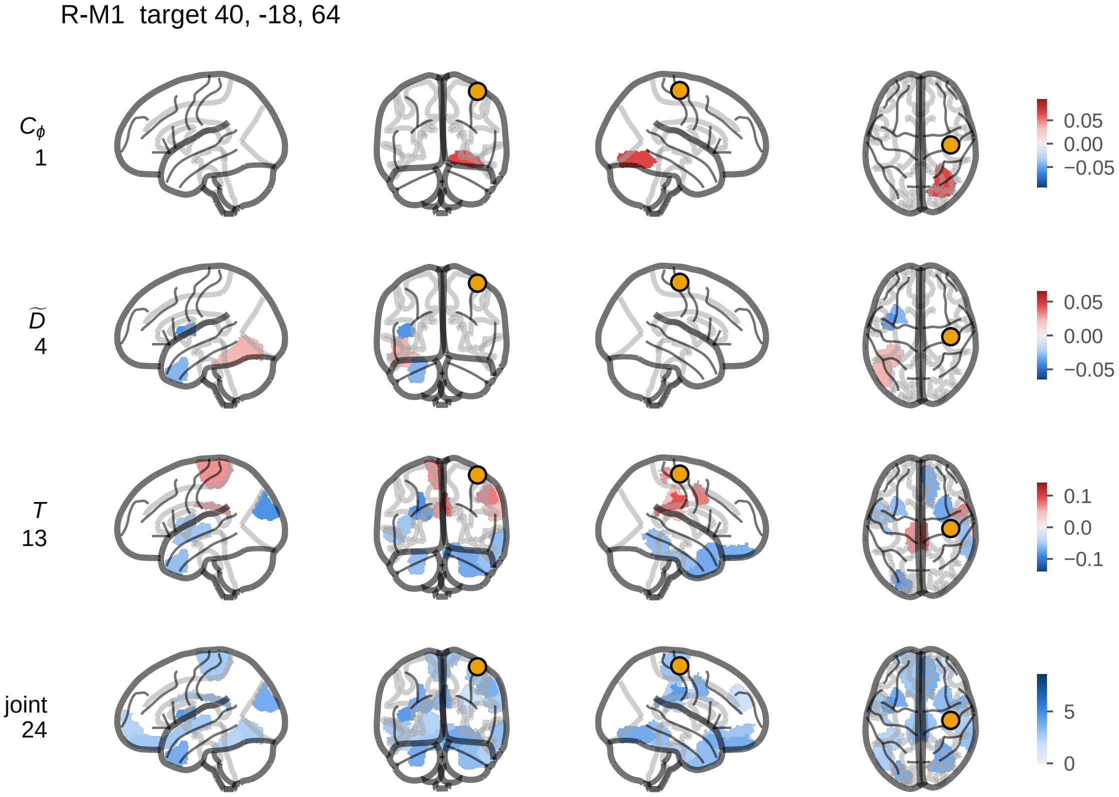



**Figure S27:** Target-specific parcel contrasts for the right primary motor cortex target (own target minus other targets, adjusted for FD, DVARS, tSNR and image intensity). Rows 1–3: phase alignment, dispersion and tilt where they survive BH correction across 6,600 target, parcel and coordinate tests (shared colour limits across targets). Row 4: magnitude of the joint displacement where the multivariate test survives BH correction across 2,200 tests. The yellow marker is the target; numbers give surviving parcels.

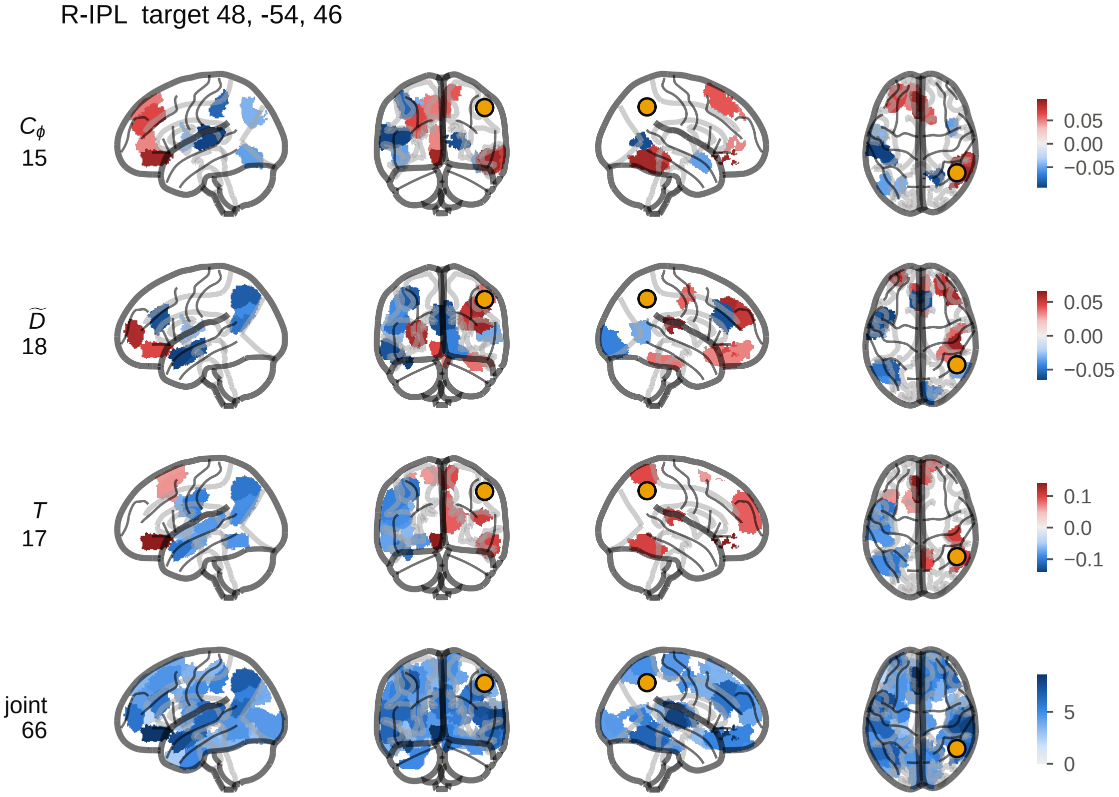


**Figure S28:** Target-specific parcel contrasts for the right inferior parietal lobule target (own target minus other targets, adjusted for FD, DVARS, tSNR and image intensity). Rows 1–3: phase alignment, dispersion and tilt where they survive BH correction across 6,600 target, parcel and coordinate tests (shared colour limits across targets). Row 4: magnitude of the joint displacement where the multivariate test survives BH correction across 2,200 tests. The yellow marker is the target; numbers give surviving parcels.

##### S2.7.3 Clinical groups

Table S28 gives the effects of symptoms, trauma exposure and their interaction on the whole-cortex outcomes.

**Table S28:** Effects of symptoms, trauma exposure and their interaction on whole-cortex outcomes at rest, during stimulation and in the change (HC3 $t$, or Pillai $F$ for the joint centroid), with $q$ across all group tests in the study, and cross-validated classification of the groups.

| State | Outcome | Effect | Statistic | $p$ | $q$ |
| --- | --- | --- | ---: | ---: | ---: |
| rest | $C_\phi$ | symptom | 1.05 | 0.29 | 0.56 |
| rest | $C_\phi$ | trauma | 1.27 | 0.20 | 0.56 |
| rest | $C_\phi$ | symptom × trauma | −0.88 | 0.38 | 0.56 |
| rest | $\widetilde{D}$ | symptom | 0.87 | 0.38 | 0.56 |
| rest | $\widetilde{D}$ | trauma | −1.19 | 0.23 | 0.56 |
| rest | $\widetilde{D}$ | symptom × trauma | 0.27 | 0.79 | 0.91 |
| rest | $T$ | symptom | 0.25 | 0.80 | 0.91 |
| rest | $T$ | trauma | −0.14 | 0.89 | 0.93 |
| rest | $T$ | symptom × trauma | −0.49 | 0.63 | 0.77 |
| rest | joint centroid | symptom | 0.64 | 0.59 | 0.77 |
| rest | joint centroid | trauma | 1.11 | 0.35 | 0.56 |
| rest | joint centroid | symptom × trauma | 0.57 | 0.63 | 0.77 |
| rest | log spread | symptom | 0.89 | 0.37 | 0.56 |
| rest | log spread | trauma | −1.04 | 0.30 | 0.56 |
| rest | log spread | symptom × trauma | −0.10 | 0.92 | 0.93 |
| stimulation | $C_\phi$ | symptom | −0.61 | 0.54 | 0.76 |
| stimulation | $C_\phi$ | trauma | −0.96 | 0.34 | 0.56 |
| stimulation | $C_\phi$ | symptom × trauma | 0.52 | 0.60 | 0.77 |
| stimulation | $\widetilde{D}$ | symptom | 2.03 | 0.043 | 0.48 |
| stimulation | $\widetilde{D}$ | trauma | 2.75 | 0.006 | 0.27 |
| stimulation | $\widetilde{D}$ | symptom × trauma | −2.16 | 0.031 | 0.46 |
| stimulation | $T$ | symptom | 1.69 | 0.090 | 0.56 |
| stimulation | $T$ | trauma | 1.59 | 0.11 | 0.56 |
| stimulation | $T$ | symptom × trauma | −1.91 | 0.056 | 0.51 |
| stimulation | joint centroid | symptom | 2.01 | 0.11 | 0.56 |
| stimulation | joint centroid | trauma | 1.52 | 0.21 | 0.56 |
| stimulation | joint centroid | symptom × trauma | 1.75 | 0.16 | 0.56 |
| stimulation | log spread | symptom | 1.20 | 0.23 | 0.56 |
| stimulation | log spread | trauma | −0.49 | 0.62 | 0.77 |
| stimulation | log spread | symptom × trauma | 0.22 | 0.83 | 0.91 |
| change | $C_\phi$ | symptom | −1.42 | 0.15 | 0.56 |
| change | $C_\phi$ | trauma | −1.20 | 0.23 | 0.56 |
| change | $C_\phi$ | symptom × trauma | 1.26 | 0.21 | 0.56 |
| change | $\widetilde{D}$ | symptom | 1.02 | 0.31 | 0.56 |

| State | Outcome | Effect | Statistic | $p$ | $q$ |
|---|---|---|---:|---:|---:|
| change | $\widetilde{D}$ | trauma | 2.22 | 0.027 | 0.46 |
| change | $\widetilde{D}$ | symptom × trauma | −1.71 | 0.087 | 0.56 |
| change | $T$ | symptom | 1.04 | 0.30 | 0.56 |
| change | $T$ | trauma | 1.00 | 0.32 | 0.56 |
| change | $T$ | symptom × trauma | −0.91 | 0.36 | 0.56 |
| change | joint centroid | symptom | 1.10 | 0.35 | 0.56 |
| change | joint centroid | trauma | 1.67 | 0.18 | 0.56 |
| change | joint centroid | symptom × trauma | 1.38 | 0.25 | 0.56 |
| change | log spread | symptom | −0.09 | 0.93 | 0.93 |
| change | log spread | trauma | −0.11 | 0.91 | 0.93 |
| change | log spread | symptom × trauma | 0.22 | 0.83 | 0.91 |
| rest | classification | AUC 0.44 | – | 0.85 | 0.99 |
| stimulation | classification | AUC 0.45 | – | 0.80 | 0.99 |
| change | classification | AUC 0.36 | – | 0.99 | 0.99 |
